# The structural origins of predictability in microbial communities

**DOI:** 10.64898/2026.12.21.775755

**Authors:** Xiaozhou Ye, Christoph Ratzke

**Affiliations:** Interfaculty Institute for Microbiology and Infection Medicine Tübingen (IMIT), Cluster of Excellence EXC 2124 “Controlling Microbes to Fight Infections” (CMFI), University of Tübingen, Calwerstrasse 7/1, 72076 Tübingen

## Abstract

A central strategy in biology is to understand complex systems from their parts and the interactions among them. This bottom-up approach rests on the assumption that information about the parts allows us to understand the behavior of the whole. Combining experiments on microbial communities with ecological models, we reveal a fundamental limit to this approach: identical pairwise interaction outcomes can give rise to entirely different communities, so that no model, however good, can predict community behavior from them alone. Yet the competitive hierarchies common in nature overcome this limitation. As hierarchy increases, community outcomes become more predictable from pairwise outcomes. Prediction also gets simpler, as information focused on the strongest competitors suffices to predict the entire community. Analyses of ten published microbial systems supported both findings. Our findings suggest that predictability is not simply determined by how much we know about a system, but also by how the system itself is organized.

## Introduction

Biological systems are composed of interacting components whose collective behavior often differs qualitatively from that of the individual parts. Molecules form cells, cells form organisms, and organisms form ecosystems. Understanding how parts and their interactions shape these emergent systems is a central challenge in biology (Fig. 1A). A common strategy is to work from the bottom up: characterize the components and their interactions, often with the implicit assumption that understanding the parts leads to understanding the whole (*1*). Whether this assumption holds, however, is far from obvious (*2*, *3*).

**Fig. 1.**
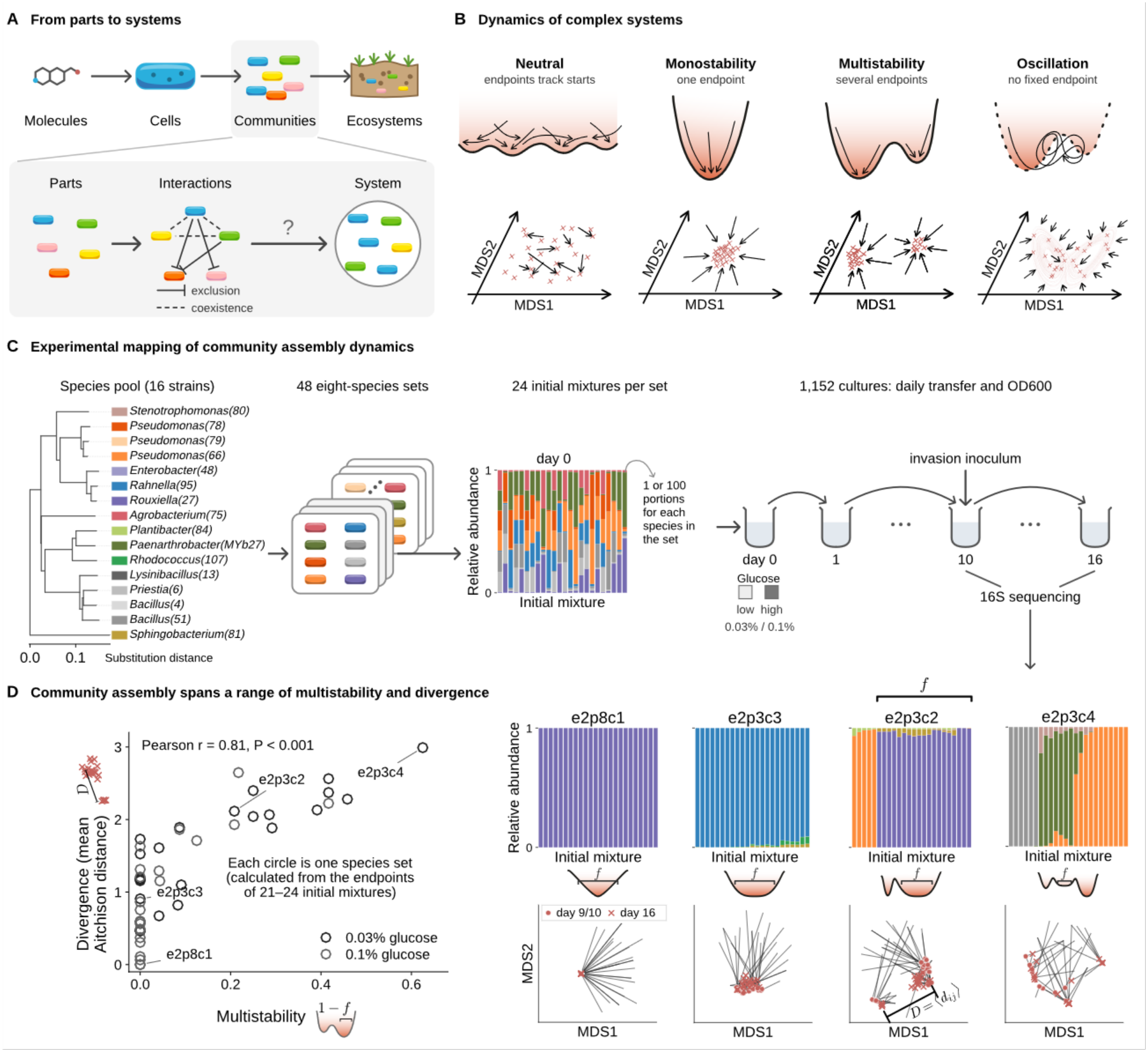
Microbial community assembly shows a diverse set of outcomes. **(A)** Biological systems emerge from interacting parts across levels of organization; species interact in different ways to form a community. **(B)** Conceptual dynamical landscapes (top) and corresponding endpoint patterns (bottom), sketched in a two-dimensional projection of community composition (multidimensional scaling, MDS). Under neutral dynamics, final compositions retain differences between initial compositions; under monostability, all initial compositions converge to one state; under multistability, they reach alternative states; under oscillation, compositions change over time. Red symbols, sampled community states; arrows, trajectories. **(C)** Experimental design. 48 eight-species sets drawn from 16 strains (Supplementary Table 1) were each assembled from 24 initial mixtures, with each species supplied at 1 or 100 portions, in minimal medium with 0.03% or 0.1% glucose. Cultures were transferred daily for 16 days, invaded on day 10 with an inoculum of all eight species (2.5 × 10⁻³ µL washed preculture per species), and sequenced (16S rRNA) before (day 9–10) and after (day 16) invasion. **(D)** Left: divergence (mean pairwise Aitchison distance between endpoints) versus multistability (fraction of endpoints outside the largest endpoint cluster) for the 48 species sets; Pearson r = 0.81, P < 0.001. Right: four example sets. Top, endpoint relative abundances (day 9–10, or day 16 if missing), bars ordered by endpoint cluster; middle, schematic dynamical landscapes; bottom, composition trajectories from days 0, 9-10, and 16 in MDS space (shared scale omitted for simplicity), with red circles marking day 9 and red crosses marking day-16 compositions. All 48 sets are shown in Supplementary Figs. S1, S2, S4 and S5.

Microbial ecology offers a clear example of this strategy, with several attempts to predict community composition from pairwise interactions. Friedman et al. (*4*) and subsequent studies (*5*, *6*) showed that the outcomes of competition among three species could largely be predicted from pairwise competition outcomes. Alternatively, community composition has been predicted by fitting generalized Lotka–Volterra models to data from mono- and pairwise cultures (*7*, *8*). These approaches work to a degree, but their success varies across systems. Their accuracy declines in larger communities (*4*), pairwise models miss mechanisms such as higher-order interactions (*9*–*12*), species can coexist in communities despite failing to coexist in pairs (*13*, *14*), interaction outcomes can change with ecological context (*15*), and assembly can depend on initial conditions, leading to alternative stable states (*16*–*19*). Predicting communities from their parts thus remains challenging, motivating efforts to collect additional data or refine prediction models (*4*, *10*, *20*). Less attention has been paid to a more fundamental question: whether pairwise outcomes themselves contain sufficient information to predict community behavior, regardless of the prediction method used.

At the same time, community-level properties can be surprisingly simple despite this underlying complexity. Communities assembled under the same conditions converge at the family level even though their species composition varies widely (*21*). Diversity and stability follow a few coarse parameters such as interaction strength and species number (*22*, *23*). Community function can often be predicted from simple statistical models (*24*, *25*), which can even become easier as diversity increases (*26*). Such simplicity echoes the observation that the behavior of some complex systems is insensitive to most of their microscopic parameters (*27*–*29*). Community behavior is thus sometimes predictable from coarse parameters and sometimes not even from detailed information, suggesting that predictability depends not only on what we measure but also on the system itself.

Here, we combined systematic measurements of community assembly across species combinations and initial conditions with ecological models to ask when pairwise interaction outcomes become predictive of community outcomes (Fig. 1B). We found that pairwise outcomes can be fundamentally insufficient to predict communities and their properties, because the community dynamics can be sensitive to both the initial conditions and the detailed interplay of the pairwise interactions. However, we found that microbial interaction networks are often hierarchical, which overcomes this limit and even reduces the information needed for prediction to interactions with a few top competitors. More broadly, our results suggest that whether a system can be understood from its parts depends not only on how good our models are, but fundamentally on the system’s intrinsic structure. Where that structure is missing, better models and more measurements of the same kind will not help. Rather than our methods alone determining what we can understand, the systems themselves define the space in which understanding is possible.

## Results

### Species sets differ widely in how their communities assemble

Community assembly outcomes depend not only on the species that are present, but also on their initial abundances. Depending on its dynamics, the same species set can retain differences in initial composition (neutral dynamics), converge to a single stable state (monostability), reach several alternative stable states (multistability), or oscillate over time (Fig. 1B). Understanding the community assembly process therefore requires distinguishing between these possibilities. For that reason, we chose 48 eight-species sets through a combination of random and targeted sampling (Supplementary Methods 2.4.1). For each species set, we prepared 24 different initial species mixtures, yielding a total of 1,152 microcosms across two glucose concentrations in minimal medium (Fig. 1C, Supplementary Table 1). Communities were propagated by daily dilution to apparent equilibrium (10 days), perturbed with an equal-species inoculum, and cultured to day 16. Community composition was measured by 16S rRNA gene sequencing before and after perturbation, and culture density was tracked daily by OD_600_. We clustered community compositions before and after perturbation to identify distinct assembly states and used the perturbation to assess their stability.

Species sets differed widely in how sensitive their assembly was to the initial composition. In some sets, all initial compositions converged to one cluster (Fig. 1D, monostable examples e2p8c1, e2p3c3), while others diverged into different clusters (Fig. 1D, multistable examples e2p3c2, e2p3c4). We quantified this sensitivity with two metrics (Supplementary Methods 5.5): divergence — the mean Aitchison distance between equilibrium community compositions (*30*) (D=

<d_ij_>, Fig. 1D; metric comparison in Fig. S6), and multistability — the fraction of endpoints outside the largest cluster (1-f, Fig. 1D; Fig. S1). Of the 48 species sets, 22 (46%) were multistable, with endpoints in multiple clusters (multistability > 0; Fig. 1D), whereas 26 species sets were monostable, converging to a single cluster frequently dominated by one species (Figs. S2, S4 and S5). This high prevalence of multistability indicates that sensitivity to initial conditions is not the exception but a common feature of microbial community assembly.

Divergence and multistability were highly correlated (Fig. 1D left), indicating that communities diverged primarily because they settled into alternative stable states. Since these alternative outcomes arose within identical species sets in the same environment, they reflect the intrinsic dynamics of microbial communities, rather than external environmental heterogeneity. Divergence nevertheless varied among monostable sets (D from 0 to 1.7), potentially reflecting adjacent states merged by clustering (Fig. S1), transient dynamics, or demographic fluctuations (Fig. S7).

Most communities remained in the same state after the invasion perturbation (491/522, 94.1%), indicating that the assembled states were stable (Fig. S9, Fig. S7, Fig. S8). Despite this stability, assembly was highly sensitive to initial conditions, as previously reported for multistable soil bacterial communities (*18*). Although broad composition patterns recurred across independent biological replicates (Fig. S3), more similar initial compositions did not lead to more similar final compositions unless they were identical (Fig. S10).

Multistability and alternative stable states have been observed in several microbial systems (*16*, *17*, *19*, *31*–*33*), and our systematic survey shows that they are indeed common. Multistability makes community prediction particularly challenging, as models must predict multiple possible community outcomes for the same set of species.

### Multistable parts do not generally create multistable communities

To test whether this widespread multistability can be understood from the bottom up, we characterized single-species cultures and pairwise competitions to determine whether multistability already arises at these lower levels. We found a surprisingly high prevalence of multistability in monocultures (37.5%, Fig. 2A, Fig. S11). This pattern is known as strong Allee effect, whereby a population can persist only if its initial density exceeds a critical threshold (*34*). We also observed multistability in pairwise competitions, where outcomes differed across initial mixing fractions. Although pairwise multistability was less common than single-species multistability (10–20%, Fig. 2B, Fig. S13, Fig. S12), nearly every community contained at least one multistable pair. Thus, multistability was already widespread at lower levels, and monostable communities were not simply defined by the absence of lower-level multistable properties.

**Fig. 2.**
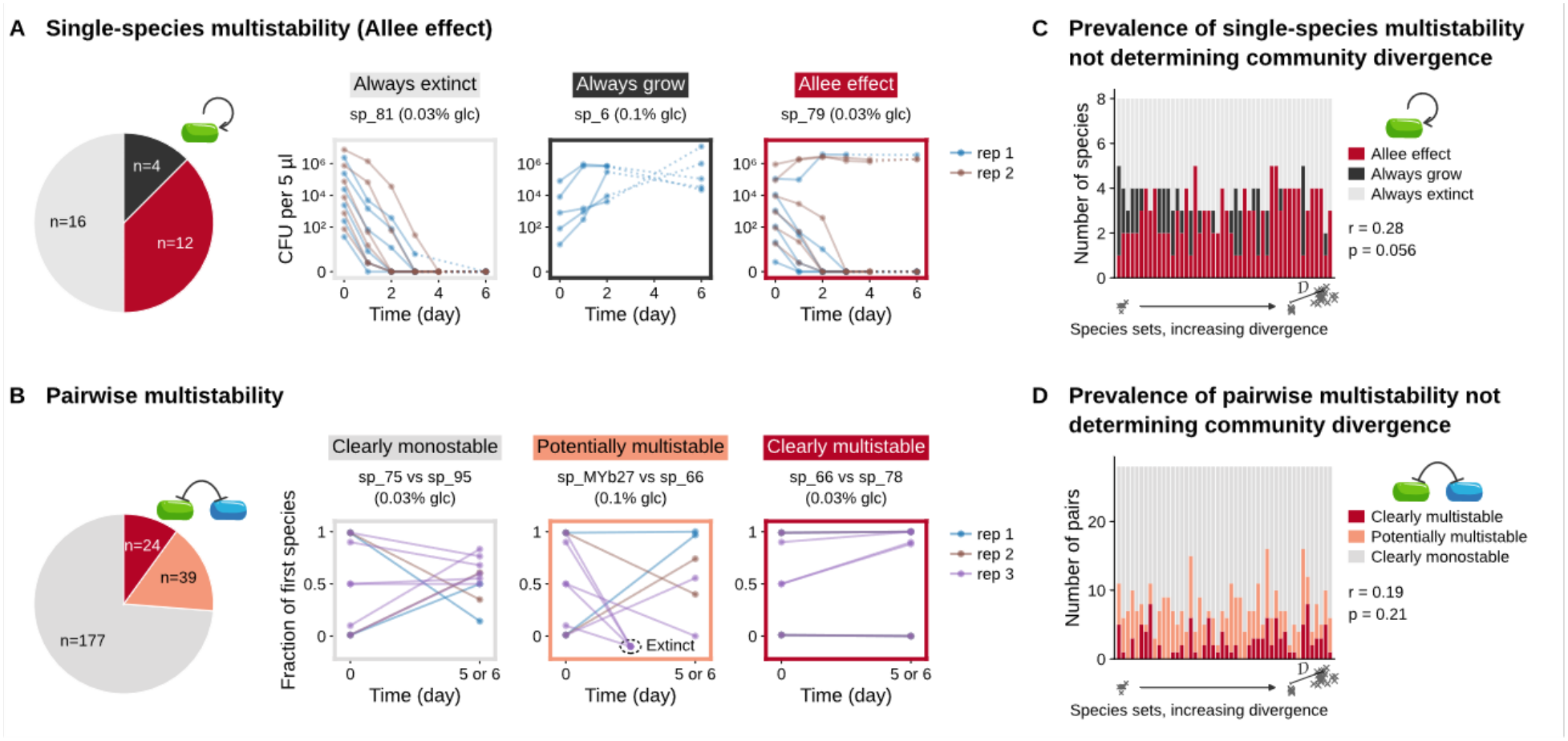
Prevalence of lower-level multistability only weakly explains community-level multistability. **(A)** Single-species cultures starting from a range of initial densities show a range of outcomes: always extinct (gray), always growing (black), and Allee effect (red) – which equals single-species multistability, where the population grows to saturation when initial density is high but goes extinct when initial density is low. 16 species were cultured at two glucose concentrations under daily dilution (as in Fig. 1C) for 6 days. Population density was tracked by CFU counting. **(B)** All 120 pairwise outcomes of the 16 species – each in two glucose concentrations, starting from different initial ratios (100:1 to 1:100) – show different levels of multistability: clearly monostable (gray), clearly multistable (red), and potentially multistable (orange) where the outcomes vary but do not form distinct clusters (detailed outcome types in Fig. S13). Pairs were cultivated under daily dilution (as in Fig. 1C) for 5-6 days; final compositions were tracked by CFU identification and counting (Supplementary Methods 3.1). **(C)** Species sets (x-axis) are sorted by increasing divergence, with bar colors indicating the fractions of different single-species behaviors within each set. Community assembly divergence shows only a weak correlation with the fraction of species exhibiting single-species multistability (Allee effect) (Pearson r = 0.28, P = 0.056). **(D)** Analogous to (C), but with bar colors indicating the fractions of different pairwise interaction outcomes within each species set. Community assembly divergence shows only a weak, non-significant correlation with the fraction of clearly multistable pairs (Pearson r = 0.19, P = 0.21).

We next hypothesized that multistable communities might differ from monostable ones by containing more single-species or pairwise multistability. However, their prevalence varied little across community divergence levels and showed only weak or non-significant correlations (Fig. 2C-D). Divergence did differ between glucose concentrations (Fig. S14), indicating an environmental contribution, but media composition is an external factor and does not provide a generalizable interaction-level explanation. These results suggest that community multistability cannot be understood simply from the multistability of its parts.

### Predicting communities from pairwise outcomes has a fundamental limit that can be overcome by interaction hierarchy

Given the disconnect between pairwise and community properties described above (Fig. 2), we wanted to explore more generally how much pairwise data can tell us about communities, and when this may fail. For this purpose, we turned to simulated microbial communities and their interactions, using an analytically tractable generalized Lotka–Volterra (gLV) model (Fig. 3A, upper; Supplementary Methods 4.1).

**Fig. 3.**
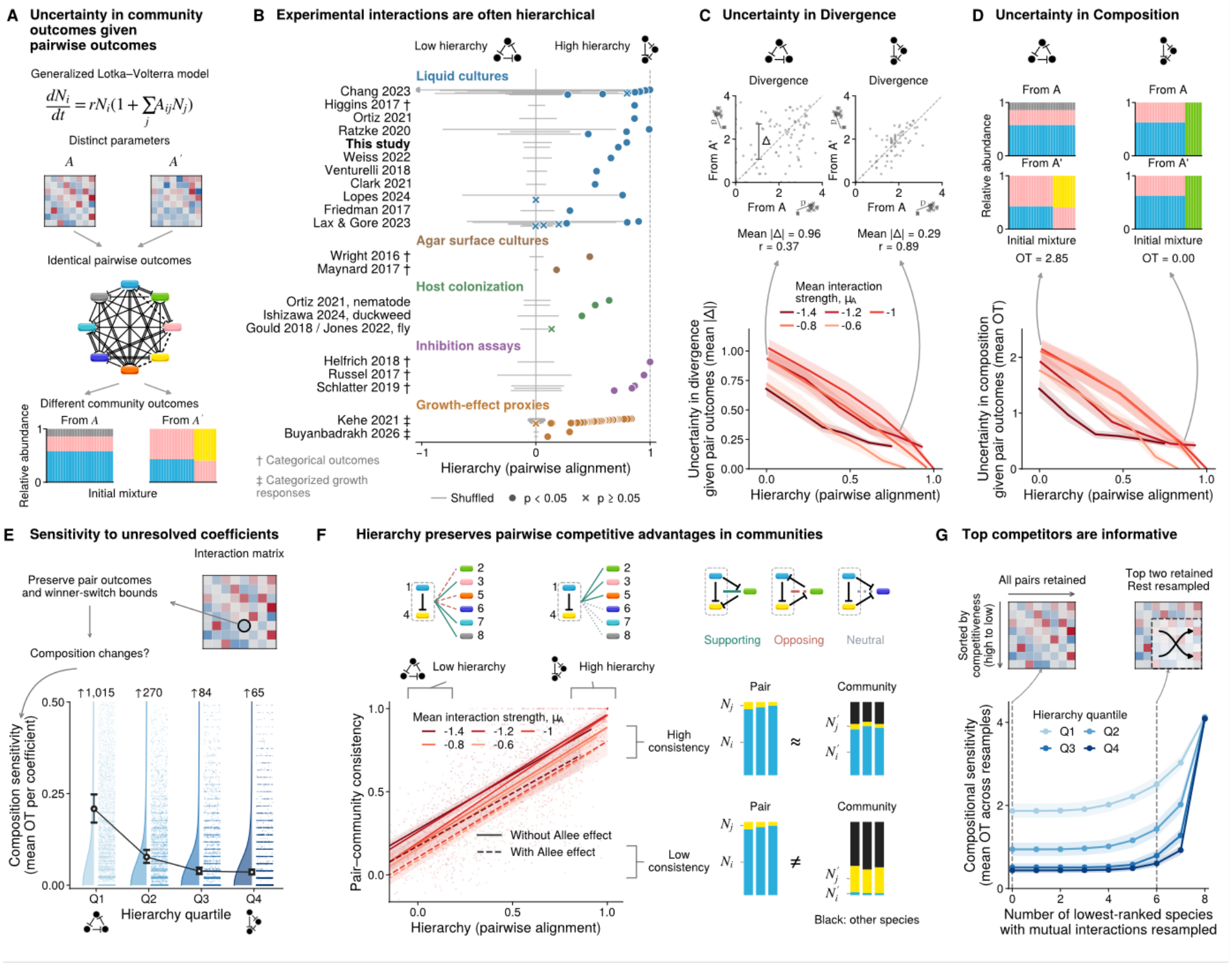
Interaction hierarchy restores otherwise impossible community predictability. **(A)** Generalized Lotka–Volterra model and two interaction matrices, A and A’, producing identical pairwise outcomes but distinct community outcomes. A_ij_ describes the effect of strain j on the per capita growth rate of strain i. Single arrows indicate exclusion, reciprocal arrows bistability, and thick dashed lines coexistence. Bars show endpoint compositions from individual initial mixtures, as in Fig. 1D; strain colors match the network. **(B)** Hierarchy (pairwise alignment, illustrated in **F** top, defined in Supplementary Methods 5.4.1) of experimental interaction networks (*4*, *6*–*8*, *13*, *20*, *22*, *33*, *35*–*46*); alternative hierarchy measures in Fig. S30. This study contributes one 16-strain network per medium. Gray intervals show central 90% pair-permutation null distributions; circles, significant hierarchy (one-sided permutation test, P < 0.05); crosses, non-significant or untestable. **(C)** Divergence uncertainty across mean interaction strengths μA (mean of the off-diagonal coefficients A_ij_; Supplementary Methods 4.2 and 8.3). Uncertainty is the mean absolute difference in community divergence, ⟨|Δ|⟩, between systems with identical pairwise outcomes. **(D)** Composition uncertainty, mean optimal transport (OT) distances among ten systems with identical pairwise outcomes (Supplementary Methods 8.1-8.2). OT measures the minimum average distance matching two distributions of final compositions. Plotted values are average pairwise OT under Aitchison distance. For the comparison with idealized prediction error, see Fig. S17. Insets in **C-D** illustrate community outcomes for two such systems; dashed lines, equality. **(E)** Composition sensitivity to varying a single unresolved interaction coefficient while preserving pairwise outcomes. Points represent single coefficients, grouped by interaction-network hierarchy quartile; black markers show means. **(F)** Hierarchy (pairwise alignment) versus pair–community consistency—the agreement between within-pair relative abundances in isolated pairs and in communities (robust to alternative definitions, Fig. S20 A, D). Schematics illustrate supporting, opposing, and neutral effects of other strains on a focal pair. Bars compare focal-pair abundances; black denotes other strains. Lines fitted for simulation conditions (µ_A_, with/without Allee effects). **(G)** Composition sensitivity when interactions among progressively more lower-ranked strains are resampled. Strains are ranked by mean relative abundance in isolated pairs. Curves show hierarchy-quartile means. Schematics illustrate which coefficients are resampled. Shading and error bars in **C–G** indicate 95% confidence intervals.

However, we quickly encountered a problem: communities with identical pairwise interaction outcomes could differ in both their composition and whether they were mono- or multistable (Fig. 3A, lower, Fig. S15). This arises because, in the gLV model, species A can exclude species B over a range of interaction strengths. While these differences in interaction strength leave no trace in the pairwise outcome, they can profoundly affect community assembly. Consequently, no prediction method based solely on pairwise outcomes can correctly predict these conflicting community outcomes, giving rise to intrinsic uncertainty. More generally, we speculate that this problem extends beyond the gLV model: any feasible measurement captures only part of the information about a system, which may not suffice to predict its system-level properties. If information loss undermines prediction even in analytically tractable simulations, does this make predicting communities from pairwise outcomes generally impossible?

The standard gLV model assumes random interactions, but biological interaction networks may be structured. Several microbial communities have been reported to show hierarchical interactions (*13*, *35*), where species positioned higher in the hierarchy are likely to dominate species positioned lower. To test how general hierarchy is in microbial communities, we quantified hierarchy across several datasets of microbial interactions from very different microbial systems and obtained by different experimental methods. We found that indeed, most of these systems were hierarchical (Fig. 3B; Supplementary Methods 9.2; alternative metrics in Fig. S30 A–B).

Also, the microbes used in this work followed a hierarchical interaction structure, which motivated us to explore whether hierarchy changes the way pairwise outcomes constrain community outcomes. Following the same approach as in Fig. 3A, we quantified uncertainty, the distance between community outcomes for different interaction matrices that cause the same pairwise outcomes. Hierarchy reduced uncertainty in divergence (Fig. 3C), multistability (Fig. S16) and species composition across models with distinct interaction strengths (Fig. 3D, Fig. S30C), making prediction of community outcomes from pairwise outcomes more feasible. As shown in the examples, two systems with identical pairwise outcomes showed similar divergence levels and species compositions if the species interactions were hierarchical rather than random (Fig. 3C-D insets).

This of course raises the question of how hierarchy reduces the uncertainty. One possibility is that hierarchy allows better estimation of the model parameters, but we found that this was not the case (Fig. S18). Another way in which hierarchy could improve prediction quality is by making predictions less sensitive to changes in interaction details not resolved by pairwise outcomes – such as the exact values of model parameters. To test this idea, we varied coefficients of the interaction matrix and recorded how sensitive community outcomes were to these perturbations across hierarchy levels (Fig. 3E, Supplementary Methods 6.2). This sensitivity indeed decreased with increasing hierarchy, indicating that more hierarchical communities are more robust to variation in parameter values.

One explanation for this reduced sensitivity is that hierarchical interactions increase the consistency between the relative abundances of two species in isolation and within a community (pair–community consistency, Fig. 3F). In random interaction networks, even if species A dominates species B in isolation, other community members may reverse this advantage by favoring B over A, making community outcomes sensitive to detailed interaction balances that cannot be obtained from pairwise interaction outcomes (Fig. 3F, top left). In a hierarchical system, however, the other species in the community tend to also inhibit species B more than A, reinforcing A’s competitive advantage (Fig. 3F, top right). This increased consistency was not simply because hierarchical communities were less diverse: 74–95% of the effect of hierarchy remained when endpoint diversity was held fixed (Fig. S19).

Higher pair–community consistency in hierarchical interactions means that top competitors defined in pairs are also likely to retain their advantages in the community. We therefore asked whether information about interactions involving these species alone suffices to constrain community outcomes. To test this idea, we progressively removed interaction information among lower-ranked strains by resampling the corresponding interaction parameters. As can indeed be seen in Fig. 3G, especially for hierarchical systems, the composition sensitivity stayed low even when most of the species’ pairwise information was discarded. Only discarding information involving the top competitors caused a noticeable increase in composition uncertainty. This finding indicates that, in hierarchical systems, community outcomes can be predicted by focusing on the most competitive species.

### Only limited pairwise information is required to predict hierarchical communities

Our simulations suggested that hierarchy facilitates community prediction from pairwise outcomes by making pairwise competitive advantages more consistent across ecological contexts (Fig. 3F) and concentrating predictive information in interactions involving the top competitors (Fig. 3G). We next asked whether these two properties also hold in experimental systems.

As in the simulations, pair–community consistency strongly increased with hierarchy in our experiment (r = 0.54) and in all eight published systems for which this relationship could be evaluated (pooled r = 0.84; Fig. S20). This increased consistency suggests that hierarchy has the potential to make experimental communities more predictable.

We next asked whether pair–community consistency could be exploited to predict community composition and, if so, whether interactions involving the top competitors alone would suffice, as suggested by our simulations (Fig. 3G). We simply fitted the community outcomes to best match the measured pair outcomes while giving more weight to abundant pairs, by minimizing the loss function defined in Fig. 4A (left). We used either all available pairs (Full-pair prediction) or only pairs involving at least one of the two highest-ranked species (Top-two prediction). Although Top-two prediction still requires a range of measured pairwise interactions to determine which species rank highest (Fig. S21). We repeated the fit using independently sampled pairwise outcomes, generating a distribution of predicted community compositions (Fig. S22; Supplementary Methods 7.1 and 7.2).

**Fig. 4.**
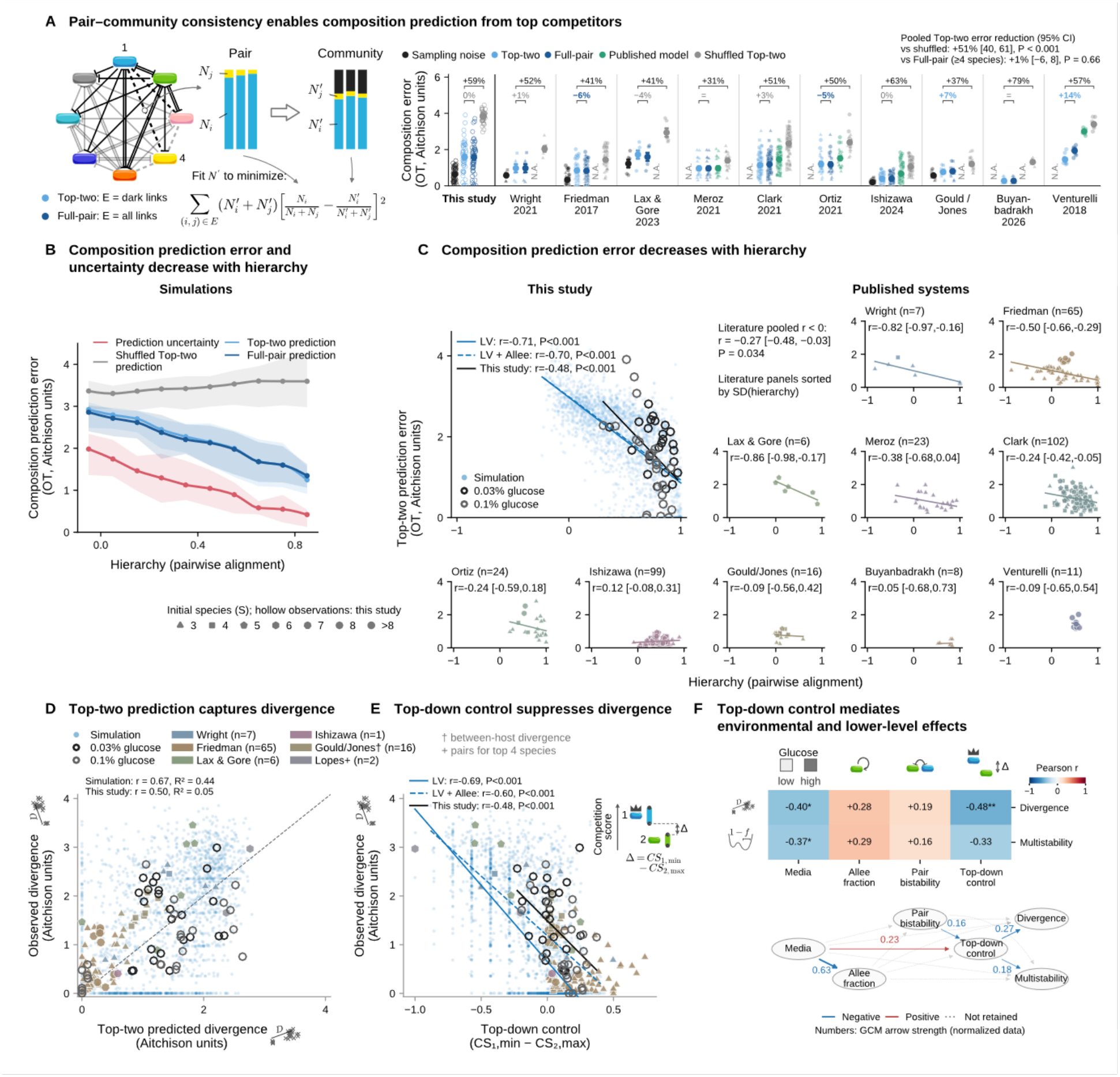
In hierarchical systems, information about top competitors largely suffices to predict communities. **(A)** Pair-based prediction (left) and composition prediction error in this study and ten published systems (*4*–*8*, *18*, *20*, *37*, *38*, *44*, *45*) (right). Compositions are fitted to isolated-pair relative abundances using pairs involving the two highest-ranked species (Top-two) or all pairs (Full-pair), repeatedly over sampled pairwise outcomes; error is the optimal-transport (OT) distance between predicted and observed distributions (Aitchison distance; Supplementary Methods 8.1-8.2). Small points, communities; large points, means ± SEM. Brackets give Top-two’s error reduction as a percentage of shuffled-Top-two error (Supplementary Methods 8.5; lower brackets: versus Full-pair, in communities with ≥4 species; "=", only three-species communities, where both predictions are identical; colored labels, differences ≥5%); text gives values pooled across published systems by random-effects meta-analysis (this study excluded; Supplementary Methods 9.4; statistics and robustness in Fig. S23 B). **(B)** Prediction error and uncertainty (as in Fig. 3D) versus hierarchy in generalized Lotka– Volterra simulations; curves, means across five interaction strengths μA; shading, their range. **(C)** Top-two prediction error versus hierarchy in simulations and this study (left; linear fits with Pearson r and P) and in ten published systems (small panels, ordered by within-system hierarchy standard deviation (SD); r with 95% CI); text gives the pooled r (this study excluded; per-system statistics and other error measures in Figs. S27 and S26). **(D)** Observed versus Top-two-predicted divergence; dashed line, equality; r and R² for simulations and this study; published systems shown for comparison (Fig. S29A). **(E)** Divergence versus Top-down control, the weakest pairwise competition score of the top-ranked species minus the strongest score of the second-ranked species; Pearson r and P for simulations and this study; published systems shown for comparison (Fig. S29B). **(F)** Correlations of medium and interaction-network properties with divergence and multistability (defined as in Fig. 1) in this study (top; stars, Benjamini–Hochberg-adjusted P across 26 tests in Fig. S32) and the fitted causal model (bottom; arrows not retained had < 50% bootstrap support; numbers, arrow strengths (*48*; Supplementary Methods 10.3 and 10.4).

Top-two prediction reduced composition prediction error relative to its shuffled control by 59% in our experiment and by 51% across ten published systems, and performed similarly to Full-pair prediction (Fig. 4A right) despite using fewer pairs. This simple and intuitive approach also performed competitively against published methods, including those using additional monoculture or time-series data (*7*, *8*, *20*) (Fig. 4A right; Fig. S24 A–B; Supplementary Methods 9.3). These results show that pairwise outcomes provide substantial information for predicting community composition, and that such information is concentrated in the top competitors.

Our theory further suggested that community composition should be easier to predict in more hierarchical communities (Fig. 3), which may explain the large differences of prediction accuracy across species sets. Indeed, in simulations, prediction error for Top-two, Full-pair and machine-learning (graph neural networks) predictions consistently decreased with hierarchy (Fig. 4B, Fig. S25), parallelling the decline in prediction uncertainty (Fig. 4B; Fig. S30C for alternative definitions of hierarchy). Likewise in experimental systems, Top-two prediction error decreased with hierarchy in our experiment (r = −0.48) and in eight of ten published systems (pooled r = −0.27, Fig. 4C; random-effects meta-analysis, Supplementary Methods 9.4), robust to alternative error measures and across prediction methods (Figs. S27 and S26). Moreover, communities that were difficult to predict using Top-two prediction also tended to be difficult to predict using the published methods shown in Fig. 4A (Fig. S23A). Together, these results suggest that hierarchy facilitates community prediction largely independently of the prediction method used.

### Top-down control suppresses community divergence

Top-two predictions also recapitulated the trend in community divergence, with higher predicted divergence generally corresponding to higher observed divergence in both simulations and our experiment (Fig. 4D). Published systems showed a consistent correlation but were too few for a pooled test (Fig. S29 A, C). Thus, Top-two prediction captured differences in divergence across communities, although substantial errors in its predicted magnitude remained (Fig. S24E–F).

We next sought to better understand why Top-two prediction could distinguish communities with high and low divergence. Although hierarchy facilitated prediction, its association with divergence itself was moderate and inconsistent (Fig. S28), so despite enabling prediction it was not the major predictor itself. We reasoned that divergence might depend on whether the leading competitor maintained its competitive advantage under unfavorable initial conditions, like low initial abundance. We quantified this Top-down control as the difference between the top competitor’s minimum competitiveness (CS1min) and the runner-up’s maximum competitiveness (CS2max) across pairwise initial conditions (Fig. 4E schematics; alternative definitions in Fig. S31). When this value is large, there is essentially no condition in which other species can beat the top-ranked one. Indeed, stronger Top-down control was associated with lower divergence in simulations and our experiment (Fig. 4E). Published systems showed a similar trend but were too few for a pooled test (Fig. S29B, D).

Given that glucose concentration also affected divergence (Fig. S14), we next asked whether environmental conditions and lower-level properties contributed to divergence beyond Top-down control (Fig. 4F heatmap, Fig. S32). Our causal analysis (*47*) (Supplementary Methods 10.3 and 10.4) suggested that the effects of medium and lower-level multistability on community divergence and multistability—if any—were mediated predominantly through Top-down control in our causal model (Fig. 4F lower, Fig. S33). Causal analysis of simulated data also supported this interpretation (Fig. S34, Fig. S35, Fig. S36). This means that a consistently dominant competitor with strong top-down control can suppress alternative community states despite wide spread multistability among the remaining species, thus is the major factor affecting community-level divergence.

Together, these empirical observations across studies reinforce the principles we observed in models: community outcomes can be inherently hard to predict from pairwise outcomes, but hierarchy makes this more feasible. While hierarchy itself is not the predictor, it makes pairwise interactions around top competitors more informative, allowing Top-two prediction to predict community compositions, and Top-down control to predict when multistability is suppressed.

## Discussion

Our results reveal a fundamental limit to understanding microbial communities from their parts. Even complete knowledge of pairwise co-culture outcomes may be insufficient to predict community behavior. This is because co-culture outcomes do not fully capture the underlying interactions, as a wide range of interaction strengths can produce identical pairwise outcomes but very different community outcomes. More generally, any measurement captures only certain aspects of a system and may miss information essential for predicting its behavior. The difficulty is not simply that information is missing, but that we do not necessarily know in advance which information matters for prediction.

Whether the missing information matters depends on how the interactions are structured. In random interaction networks, community outcomes are highly sensitive to interaction parameters that cannot be uniquely inferred from pairwise co-culture outcomes, whereas in hierarchical networks, community outcomes are much less sensitive to these parameters. Hierarchy thus facilitates prediction not by making more information accessible, but by making less information necessary, allowing even complex communities to be predicted from interactions involving only a few top competitors. The prevalence of competitive hierarchies in microbial communities (Fig. 3B) may therefore explain why relatively simple bottom-up approaches have been successful in previous studies (*4*–*8*). Moreover, resource competition may naturally give rise to such hierarchies, which in turn could explain the success of simple pairwise assembly rules in consumer–resource models (*49*).

The sensitivity of a system to the details of individual interactions depends on how these interactions are structured. The same measurements may provide enough information to predict one system while leaving another fundamentally unpredictable. This principle extends beyond microbial community assembly and may point to a broader issue in biology. In food webs, predicting the direction of species responses to press perturbations requires increasingly precise estimates of interaction strengths as species richness and connectance increase (*50*), whereas in networks where direct and indirect effects reinforce one another, interaction signs alone suffice (*51*). Similarly, metabolic dependencies (*24*), coordination among interactions of different orders (*52*), and physiological and environmental feedback (*26*) can simplify the prediction of community function. Taken together, these findings suggest that the structure of a system may determine both the amount and the kind of information needed to predict its behavior.

This has implications for current efforts to tackle biological complexity using large-scale data and machine learning. Where the relevant information is inaccessible, no amount of data of the same kind and no model, however sophisticated, can recover it. The relationship between hierarchy and prediction accuracy held across different prediction methods, including machine learning (Fig. S25). Hierarchy thus informs us not about what community outcomes to expect, but about how well we can predict them from pairwise data. This highlights an important distinction between prediction and predictability.

For engineering synthetic communities and microbiome therapies, this implies that rather than collecting more data and attempting prediction, it may be more effective to consider the structure of a system and assess predictability first. Where predictability is high, models that can exploit the underlying interaction structure can translate it more effectively into accurate predictions, as we did by focusing on interactions involving the top competitors. Where predictability is low, refining models or adding more of the same data is unlikely to help, and measuring different types of variables may be more promising.

Even in hierarchical systems, some community properties remain difficult to predict. Accurate predictions of community composition can still misclassify species presence, particularly for species close to the abundance threshold used to define survival. Top-two/Full-pair prediction tended to overestimate species survival in the community, and incorporating a pairwise exclusion rule inspired by Friedman et al. (*4*) reduced that tendency (Fig. S24 C–D). However, indirect effects can allow species to coexist despite pairwise exclusion even in hierarchical systems (*13*, *14*), and higher-order interactions may further weaken the correspondence between pairwise and community outcomes (*53*). These additional complications may explain why we could predict which communities diverged more but struggled to predict the magnitude of their divergence. (Fig. 4D, Fig. S24 E–F).

Beyond determining what we can predict from limited information, the structure of a system may determine whether its behavior admits a simple description at all. This connects to two key concepts. Systems whose behavior can only be understood by simulating their parts, rather than through simple rules, have been called weakly emergent (*54*). Systems whose behavior depends on a few parameter combinations while being insensitive to most others have been called sloppy (*27*, *28*). Random communities resemble the former, and hierarchical communities the latter. Natural microbial communities tend to be hierarchical (Fig. 3B), but the degree of hierarchy varies between them, and prediction worked best for the most hierarchical ones. Our ability to describe a complex system in simple terms may thus depend as much on the structure of the system as on the methods we use to study it.

This raises a broader question about the limits of scientific understanding. Systems that can be predicted from only a few variables can be captured in simple rules that can be written down and communicated, and may therefore be what makes understanding possible at all (*29*). This creates a circularity. As scientists, we aim to understand systems from the bottom up, in ways that we can comprehend and communicate, but we can only succeed for systems whose structure allows it. Discovering bottom-up rules may therefore tell us less about our methods than about the systems we study. Rather than scientific methods alone determining what we can understand, the systems themselves constrain the space in which science can operate. This raises the question of whether our knowledge is biased toward systems with the right structure, and whether many true and important statements about biology remain out of reach.

## Acknowledgement

C.R. received funding from the European Research Council (ERC) under the European Union’s Horizon 2020 research and innovation programme (grant agreement no. 948753), the Deutsche Forschungsgemeinschaft (DFG, German Research Foundation; grant nos. 468972576 and 540605007) and the Cluster of Excellence EXC 2124 ‘Controlling Microbes to Fight Infections’ (CMFI). Open access funding provided by Eberhard Karls Universität Tübingen. Computing resources were partially provided by bwForCluster BinAC 2, supported by Baden-Württemberg through bwHPC and by the Deutsche Forschungsgemeinschaft (DFG; project 455787709). We thank the University of Tübingen’s High Performance and Cloud Computing Group (Zentrum für Datenverarbeitung) for technical support. We also thank the NGS Competence Center Tübingen (NCCT) at University Hospital Tübingen for performing Oxford Nanopore PromethION sequencing.

We thank Ingo Brigandt, Dominik Janzing, and Chenlei Hu for valuable discussions.

Generative AI tools (Claude, Anthropic) were used to assist with language editing and restructuring of the manuscript text, and with writing and debugging analysis and simulation code. All AI-assisted text and code were reviewed, tested and verified by the authors. No AI tool was used to generate data, results or figures, and all cited sources were checked by the authors.

## Contributions

X.Y.: Conceptualization, Data curation, Formal analysis, Investigation, Methodology, Software, Validation, Visualization, Writing – original draft, Writing – review & editing

C.R.: Conceptualization, Funding acquisition, Resources, Project administration, Writing – original draft, Writing – review & editing

## Methods

See supplements.

