## Supplemental_methods and figures for "The structural origins of predictability in microbial communities"

### Supplementary Information

#### Contents

| | | |
|---|---|---|
| **I** | **Supplementary Methods** | **5** |
| **1** | **Media and Strains** | **5** |
| 1.1 | Media and Agar Plate Preparation | 5 |
| 1.2 | Bacteria Strains | 5 |
| **2** | **Bacteria Culturing** | **5** |
| 2.1 | Preculture preparation and culturing conditions | 5 |
| 2.2 | Single-Species Growth Experiments | 6 |
| 2.3 | Pairwise Interaction Experiments | 6 |
| 2.4 | Community Experiments | 7 |
| 2.4.1 | Pilot experiments and species set selection | 7 |
| 2.4.2 | Community assembly and propagation | 7 |
| **3** | **Quantifying population abundance and community composition** | **9** |
| 3.1 | Plating and CFU counting | 9 |
| 3.2 | 16S sequencing and data analysis | 9 |
| 3.2.1 | DNA extraction and library preparation | 9 |
| 3.2.2 | Mock community preparation | 10 |
| 3.2.3 | Sequencing data analysis | 10 |
| **4** | **Generalized Lotka–Volterra Model with Optional Allee Effect** | **11** |
| 4.1 | Model Overview | 11 |
| 4.2 | Hierarchical Interaction Matrix | 12 |
| 4.3 | Random Parameter Generation | 12 |
| 4.4 | Simulation Protocols | 13 |
| **5** | **Calculating ecological properties and summary statistics** | **14** |
| 5.1 | Overview | 14 |
| 5.2 | Single-strain growth metrics and Allee effects | 14 |
| 5.3 | Pairwise outcome metrics | 16 |
| 5.4 | Interaction-network metrics | 18 |
| 5.4.1 | Hierarchy | 18 |
| 5.4.2 | Alternative hierarchy measures | 19 |
| 5.4.3 | Pair–community consistency | 19 |
| 5.4.4 | Top-down control | 20 |

**II Supplementary Figures 44**

**Supplementary Fig. 1. Sequence-composition dendrograms for community outcome clustering. 45**

**Supplementary Fig. 2. Final-day community compositions grouped by sequence-based outcome clusters. 46**

**Supplementary Fig. 3. CFU and sequencing compositions across glucose concentrations. 47**

**Supplementary Fig. 4. Day-16 community compositions grouped by sequence-based outcome clusters.** **49**

**Supplementary Fig. 5. Community assembly trajectories in sequence-composition space.** **50**

**Supplementary Fig. 6. Community divergence measured with Bray–Curtis dissimilarity.** **51**

**Supplementary Fig. 7. Community OD600 time courses colored by sequence-cluster assignment.** **52**

**Supplementary Fig. 8. Selected community time courses measured by 16S sequencing show convergence toward stable composition states despite OD fluctuations, with occasional state hopping.** **53**

**Supplementary Fig. 9. Transitions between final-day and day-16 community sequence states.** **55**

**Supplementary Fig. 10. Sensitivity of final community composition to initial mixture differences.** **56**

**Supplementary Fig. 11. Single-species Allee-assay trajectories and growth-class summaries.** **57**

**Supplementary Fig. 12. Pairwise competition trajectories sorted by endpoint outcome class.** **58**

**Supplementary Fig. 13. Pairwise endpoint outcome categories across glucose media.** **59**

**Supplementary Fig. 14. Effect of glucose medium on Allee, pairwise, and community outcome metrics.** **60**

**Supplementary Fig. 15. Community outcomes under alternative interaction matrices consistent with the same pairwise outcome classes.** **61**

**Supplementary Fig. 16. Multistability uncertainty decreases with interaction hierarchy.** **62**

**Supplementary Fig. 17. Composition uncertainty and idealized prediction error.** **63**

**Supplementary Fig. 18. Interaction-coefficient recovery and community prediction.** **64**

**Supplementary Fig. 19. Diversity and pair–community consistency in hierarchy-explained compositional uncertainty.** **65**

**Supplementary Fig. 20. Hierarchy-associated pair–community consistency across score definitions.** **66**

**Supplementary Fig. 21. Top-two prediction error as measured pairs are randomly removed (Aitchison OT).** **67**

**Supplementary Fig. 22. Top-two predictions for all experimental species sets.** **68**

**Supplementary Fig. 23. Top-two versus published pair-based composition predictions.** **69**

**Supplementary Fig. 24. Predicting community composition, species presence and divergence.** **71**

**Supplementary Fig. 25. Prediction methods, simulation uncertainty and experimental transfer.** **72**

**Supplementary Fig. 26. Hierarchy and Top-two composition-prediction error measured with Bray–Curtis dissimilarity.** **73**

**Supplementary Fig. 27. Sensitivity of hierarchy–prediction-error associations to the error measure and prediction method.** **74**

**Supplementary Fig. 28. Observed community divergence versus hierarchy.** **75**

**Supplementary Fig. 29. Fig. 4D and 4E for published systems, with exploratory per-system statistics.** **76**

**Supplementary Fig. 30. Robustness of results to alternative hierarchy measures.** **77**

**Supplementary Fig. 31. Sensitivity of community divergence to alternative top-species scores.** **78**

**Supplementary Fig. 32. Correlations of environment, single-strain, pairwise and interaction-network metrics with community outcomes.** **79**

**Supplementary Fig. 33. Sensitivity of the experimental conditional graph to the top-down control definition and support cutoff.** **80**

**Supplementary Fig. 34. Conditional information flow in gLV simulations.** **81**

**Supplementary Fig. 35. Robustness of relationships involving top-down control to variation in realized interaction matrices.** **82**

**Supplementary Fig. 36. Conditional information flow in gLV simulations with Allee effects.** **83**

### Part I
### Supplementary Methods

#### 1 Media and Strains

##### 1.1 Media and Agar Plate Preparation

Experimental cultures were grown in M9K minimal medium supplemented with glucose. The M9K base contained 2.5 g/L NaCl, 4.0 g/L KCl, 5.0 g/L $NH_4Cl$, and 10 mM phosphate supplied as $NaH_2PO_4$, adjusted to pH 7 and autoclaved. After sterilization, the medium was supplemented with 1 mL/L 1000X trace-element mix, 2 mL/L 1 M $MgSO_4$, and 100 $\mu$L/L 1 M $CaCl_2$. The experiments analyzed in this manuscript used M9K supplemented with either 0.03% glucose or 0.1% glucose.

Colony-forming units were measured on Nutrient Media (NM) agar plates. NM agar was prepared with 10 g/L yeast extract, 10 g/L soytone, and 25 g/L agar, filled to volume with water and sterilized before pouring plates. The same NM agar formulation was used for plating across the single-species, pairwise, and community experiments.

##### 1.2 Bacteria Strains

All experiments used a 16-strain bacterial pool previously isolated from the gut of *Caenorhabditis elegans*; strain MYb27 originated from isolates from Northern Germany [1], and the other 15 strains originated from isolates from Massachusetts, United States [2]. Strains were tracked throughout the experiments by the labels 4, 6, 27, 66, 79, 81, 107, MYb27, 13, 48, 51, 75, 78, 80, 84, and 95. Species assignment in this manuscript used a curated full-length 16S reference database rather than only V3–V4 16S sequences.

The full-length 16S reference sequences for the strain panel are provided in `data_raw/phylogeny_16S/nano_database_16S.fasta`, and their BLAST identities and taxonomy assignments are provided in `data_raw/phylogeny_16S/blast_taxonomy_16S.csv`. Pairwise and community analyses used the strain labels as the operational species identifiers.

#### 2 Bacteria Culturing

##### 2.1 Preculture preparation and culturing conditions

Unless stated otherwise, strains were recovered from glycerol stocks by streaking on NM agar and incubating at 30 °C for 1–2 days. A single colony of each strain was inoculated into 5 mL tryptic soy broth (TSB) and grown overnight at 30 °C and 225 rpm on an Innova 2000 shaker (New Brunswick, Eppendorf AG). Before assembly of single-species, pairwise, and community cultures, saturated TSB precultures were washed twice with M9K lacking glucose and resuspended in M9K. For the main pairwise and community experiments, washed cultures were adjusted to OD/1 cm = 5. A 1:100 dilution of this suspension in M9K was used as the corresponding low-density OD/1 cm = 0.05 source culture.

High-density and low-density source cultures were arranged in 12-well reservoirs and then distributed into Echo-compatible 384-well source plates, typically with 50 $\mu$L per source well. Source cultures were plated by serial dilution to estimate species-specific CFU per 5 $\mu$L, which was used to convert OD-based inoculum designs into initial population sizes. Pairwise inocula and 8-species community inocula were assembled from the OD/1 cm = 5 and OD/1 cm = 0.05 source cultures using acoustic liquid handling or multichannel transfer, depending on the experiment. For each initial mixture of a randomly selected eight-species set, 1.5 $\mu$L of each species source was combined to make a 12 $\mu$L community inoculum, and 6.67 $\mu$L of the assembled inoculum was transferred into culture wells.

Experimental cultures were grown in M9K supplemented with either 0.03% or 0.1% glucose in Greiner Bio-One MASTERBLOCK 96-well, 0.5 mL, V-bottom plates (catalog no. 786201). The standard culture volume was 200 $\mu$L, prepared by transferring 6.67 $\mu$L inoculum or previous-day culture into 193.4–193.5 $\mu$L fresh medium, corresponding to a 1:30 daily dilution. Plates were sealed with two layers of Breathable Rayon Films (VWR catalog no. 391-1261) and incubated for 24 h at 30 $^\circ$C and 1350 rpm on a Titramax 1000 Microplate Shaker (Heidolph). Daily propagation used the same 1:30 transfer into fresh medium of the assigned glucose concentration. For OD monitoring, approximately 50 $\mu$L culture aliquots were transferred to 384-well plates for plate-reader measurement.

For the community invasion perturbation, equal volumes of the eight washed precultures were mixed and diluted 1:100 in M9K. At perturbation, 2 $\mu$L of this inoculum was added alongside the 6.67 $\mu$L daily transfer, equivalent to $2.5 \times 10^{-3}$ $\mu$L of $\mathrm{OD}_{600}/1\ \mathrm{cm} \approx 5$ preculture per species.

#### 2.2 Single-Species Growth Experiments

Single-species growth experiments were used to quantify Allee-like dependence on starting population size. Washed precultures of each of the 16 strains were serially diluted 10-fold to generate six initial inoculum levels and then inoculated into fresh M9K glucose medium. The dilution series of each preculture was plated to measure CFU per 5 $\mu$L. The initial population size, $N_{\mathrm{ini,allee}}$, was estimated as the product of dilution factor and preculture CFU.

Cultures were propagated with daily 1:30 dilution into fresh medium. The analyzed single-species experiments included the 0.03% and 0.1% glucose conditions used in the pairwise and community screens. These assays were plated as time courses rather than only at the endpoint: the OD-adjusted 0.03% glucose run was plated at day 0 and days 1, 2, 3, and 6; the 0.1% glucose run was plated at day 0 and days 1, 2, and 6, with an M9K-derived continuation plated at days 1, 2, 4, and 6. The day-6 CFU measurement was used as the final population size, $N_{\mathrm{fin,allee}}$. In the later 0.03% glucose add-on experiment, washed precultures were not OD-adjusted before the initial dilution series; this run was plated at day 0 and days 1, 2, 3, 4, and 6 and was used as a same-medium extension rather than as the source of OD-adjusted inoculum estimates.

#### 2.3 Pairwise Interaction Experiments

For each species pair ($16 \times 15/2 = 120$ non-self pairs), the two species were mixed at different initial ratios while keeping the total inoculum transfer volume fixed, then propagated with daily 1:30 dilution into fresh medium. The initial species abundances, $N_{\mathrm{ini,pair}}$, were calculated from dilution factor, mixing ratio, and species-specific preculture CFU. Final abundances, $N_{\mathrm{fin,pair}}$, were obtained by plating endpoint cultures and counting CFU per 5 $\mu$L for each species.

The primary full pairwise screen tested all 120 pairs in both 0.03% and 0.1% glucose for 8 days and measured CFU at day 8. Reciprocal rare/common initial conditions were assembled from OD = 0.05 and OD = 5 source cultures. Additional intermediate-ratio conditions were included for previously known bistable pairs, and a later repeat experiment profiled selected non-reproducible pairs at reciprocal 1:100, reciprocal 10:90, and 50:50 starting ratios. These targeted repeats were used to resolve pairwise outcomes where earlier replicate screens disagreed.

#### 2.4 Community Experiments

##### 2.4.1 Pilot experiments and species set selection

In our experiments, a *species set* is a group of eight species selected from the pool of 16 strains. In pilot experiments, we examined community assembly in two such sets across eight glucose concentrations ranging from 0.03% to 0.5% (Fig. S3). Among cultures with valid colony counts, community extinction (no detectable CFU) was rare at glucose concentrations of 0.1% or below (2 of 225 cultures) but frequent at 0.2% or above (88 of 204 cultures). One possible explanation is that acid production during glucose metabolism exceeded the buffering capacity of the medium. We therefore selected 0.03% and 0.1% glucose for the main experiments to vary nutrient availability while limiting community-wide extinction.

For comparison, Hu et al. [3, 4] varied interaction strength by adding glucose and urea to a complex medium containing yeast extract and soytone. Their intermediate- and high-nutrient media contained 0.5% and 2% glucose, respectively, compared with a maximum of 0.1% in our main experiments. Both studies added 10 mM phosphate. The higher glucose and urea concentrations in their media may have allowed larger metabolically driven pH shifts, although differences in medium composition preclude a direct comparison of pH dynamics from the formulations alone. The two studies may therefore have sampled different dynamical regimes.

Following the pilot experiments, we conducted an exploratory screen of species sets (e1). These observations motivated a focus on competitive dominance. For the subsequent experiment (e2), candidate eight-species sets were generated randomly and selected using a pairwise competitiveness-gap score: the difference between the squared mean competition scores of the two highest-ranked species.

Candidates were considered sequentially in both glucose conditions and retained while both the corresponding score-bin quota and the medium-specific quota remained available. The six score bins, $[0, 0.1)$, $[0.1, 0.2)$, $[0.2, 0.3)$, $[0.3, 0.4)$, $[0.4, 0.5)$ and $[0.5, 1]$, had combined targets of 6, 6, 3, 3, 5 and 5 species sets across the two media. We retained 14 candidate sets per medium and added two reference sets per medium. Across both experiments, we tested 13 randomly sampled species sets in both media without filtering by competition score. Of the 26 species set–medium combinations, 11 (42%) were classified as multistable (Supplementary Table 1).

For subsequent analyses, we adopted the current top-down-control metric for its more direct interpretation as the top competitor's advantage over the runner-up across alternative pairwise states (Section 5.4.4).

##### 2.4.2 Community assembly and propagation

Across the two experiments and two glucose media, we tested 48 species sets, counting the same set separately in each experiment and medium in which it was tested (Supplementary Table 1). For each species set, we prepared 24 initial mixtures, each of which started one culture. We used the same 24 patterns of high and low initial abundance for every set. For each mixture, we combined equal volumes of the eight source cultures, each at either high ($\mathrm{OD} = 5$) or low ($\mathrm{OD} = 0.05$) density. Each species therefore contributed approximately $\mathrm{OD} = 5/8$ or $\mathrm{OD} = 0.05/8$ after mixing. This yielded $48 \times 24 = 1{,}152$ cultures.

Cultures were propagated by daily 1:30 dilution in their assigned fresh medium (0.03% or 0.1% glucose). Cultures were sampled before perturbation at day 10 in the 2022 experiment and day 9 in the 2024 experiment. At the subsequent transfer, the eight-species inoculum for the corresponding species set was added as a mock invasion perturbation, and cultures were propagated with the same daily dilution schedule through day 16.

Supplementary Table 1: Species sets used in the community experiment. Each of the 48 rows lists one species set of eight strains (strain labels as in Fig. 1) and the glucose concentration in M9K minimal medium, 0.03% or 0.1%. Species-set IDs give the experiment (e), plate (p) and column (c). Selection stage: E, exploratory e1 screen; I, initial E2 candidates accepted before the first score-bin rejection; L, later score-selected E2 candidates; R, E2 reference sets. Mono and Multi denote one or multiple clusters occupied by the selected endpoints, respectively. We defined clusters using both sampling days and counted each culture once. The 13 randomly sampled sets tested in both media comprised the first seven e1 sets and the first six e2 sets in each medium.

| Species set | Strains | | | | | | | | Glucose | Stage | Outcome |
|---|---|---|---|---|---|---|---|---|---|---|---|
| e1p1c1 | 84 | 95 | 48 | 79 | 107 | 75 | 66 | 4 | 0.03% | E | Multi |
| e1p1c2 | 27 | 84 | 81 | 79 | 107 | 78 | 66 | MYb27 | 0.03% | E | Multi |
| e1p1c3 | 6 | 78 | 84 | 107 | 48 | 13 | 81 | 79 | 0.03% | E | Mono |
| e1p1c4 | 51 | 13 | 107 | MYb27 | 80 | 27 | 48 | 75 | 0.03% | E | Multi |
| e1p2c1 | MYb27 | 84 | 75 | 81 | 13 | 48 | 6 | 95 | 0.03% | E | Multi |
| e1p2c2 | 51 | 80 | 48 | 27 | 4 | 95 | 13 | 78 | 0.03% | E | Mono |
| e1p2c3 | 66 | 79 | 6 | 13 | MYb27 | 51 | 78 | 107 | 0.03% | E | Multi |
| e1p2c4 | 13 | 48 | 51 | 75 | 78 | 80 | 84 | 95 | 0.03% | E | Multi |
| e1p3c1 | 84 | 95 | 48 | 79 | 107 | 75 | 66 | 4 | 0.1% | E | Mono |
| e1p3c2 | 27 | 84 | 81 | 79 | 107 | 78 | 66 | MYb27 | 0.1% | E | Mono |
| e1p3c3 | 6 | 78 | 84 | 107 | 48 | 13 | 81 | 79 | 0.1% | E | Mono |
| e1p3c4 | 51 | 13 | 107 | MYb27 | 80 | 27 | 48 | 75 | 0.1% | E | Mono |
| e1p4c1 | MYb27 | 84 | 75 | 81 | 13 | 48 | 6 | 95 | 0.1% | E | Multi |
| e1p4c2 | 51 | 80 | 48 | 27 | 4 | 95 | 13 | 78 | 0.1% | E | Mono |
| e1p4c3 | 66 | 79 | 6 | 13 | MYb27 | 51 | 78 | 107 | 0.1% | E | Multi |
| e1p4c4 | 13 | 48 | 51 | 75 | 78 | 80 | 84 | 95 | 0.1% | E | Mono |
| e2p1c1 | 81 | 79 | MYb27 | 95 | 107 | 48 | 13 | 66 | 0.03% | I | Mono |
| e2p1c2 | 4 | 80 | 13 | 66 | 79 | 51 | 81 | MYb27 | 0.03% | I | Mono |
| e2p1c3 | 78 | 6 | 48 | 13 | 107 | 81 | 79 | 80 | 0.03% | I | Multi |
| e2p1c4 | 107 | 6 | 75 | 84 | 4 | 79 | 27 | 81 | 0.03% | I | Mono |
| e2p2c1 | 84 | 79 | MYb27 | 48 | 4 | 27 | 51 | 95 | 0.03% | I | Mono |
| e2p2c2 | 51 | 78 | 6 | 75 | 84 | 81 | 107 | 13 | 0.03% | I | Multi |
| e2p2c3 | 80 | 66 | 95 | 48 | 79 | MYb27 | 75 | 107 | 0.03% | I | Multi |
| e2p2c4 | 66 | 13 | 75 | 80 | MYb27 | 81 | 4 | 84 | 0.03% | L | Mono |
| e2p3c1 | 80 | 48 | 84 | 66 | 13 | 95 | 6 | 51 | 0.03% | L | Multi |
| e2p3c2 | 81 | 4 | 84 | 66 | 51 | 80 | 27 | 79 | 0.03% | L | Multi |
| e2p3c3 | 95 | 51 | 79 | 84 | 4 | 13 | 107 | 81 | 0.03% | L | Mono |
| e2p3c4 | 51 | 107 | 79 | 66 | 80 | MYb27 | 48 | 4 | 0.03% | L | Multi |
| e2p4c1 | 13 | 66 | 95 | MYb27 | 51 | 79 | 75 | 48 | 0.03% | L | Multi |
| e2p4c2 | 75 | 81 | 84 | 66 | 27 | 48 | 51 | 79 | 0.03% | L | Multi |
| e2p4c3 | 4 | 6 | 27 | 66 | 79 | 81 | 107 | MYb27 | 0.03% | R | Mono |
| e2p4c4 | 13 | 48 | 51 | 75 | 78 | 80 | 84 | 95 | 0.03% | R | Multi |
| e2p5c1 | 81 | 79 | MYb27 | 95 | 107 | 48 | 13 | 66 | 0.1% | I | Mono |
| e2p5c2 | 4 | 80 | 13 | 66 | 79 | 51 | 81 | MYb27 | 0.1% | I | Mono |
| e2p5c3 | 78 | 6 | 48 | 13 | 107 | 81 | 79 | 80 | 0.1% | I | Multi |
| e2p5c4 | 107 | 6 | 75 | 84 | 4 | 79 | 27 | 81 | 0.1% | I | Mono |
| e2p6c1 | 84 | 79 | MYb27 | 48 | 4 | 27 | 51 | 95 | 0.1% | I | Mono |
| e2p6c2 | 51 | 78 | 6 | 75 | 84 | 81 | 107 | 13 | 0.1% | I | Multi |
| e2p6c3 | 13 | 84 | 75 | 66 | 27 | 4 | 48 | 6 | 0.1% | L | Mono |
| e2p6c4 | 80 | 48 | 84 | 66 | 13 | 95 | 6 | 51 | 0.1% | L | Multi |
| e2p7c1 | 81 | 4 | 84 | 66 | 51 | 80 | 27 | 79 | 0.1% | L | Mono |
| e2p7c2 | 79 | 95 | 48 | 51 | 107 | MYb27 | 4 | 13 | 0.1% | L | Mono |
| e2p7c3 | 95 | 51 | 79 | 84 | 4 | 13 | 107 | 81 | 0.1% | L | Mono |
| e2p7c4 | 51 | 81 | 48 | 107 | 84 | 78 | 95 | 4 | 0.1% | L | Mono |
| e2p8c1 | 80 | 27 | 107 | 51 | 78 | 66 | 81 | 6 | 0.1% | L | Mono |
| e2p8c2 | 4 | 6 | 79 | 84 | 13 | 80 | 81 | 107 | 0.1% | L | Multi |
| e2p8c3 | 84 | 95 | 48 | 79 | 107 | 75 | 66 | 4 | 0.1% | R | Multi |
| e2p8c4 | 13 | 48 | 51 | 75 | 78 | 80 | 84 | 95 | 0.1% | R | Mono |

For CFU-scale bookkeeping, expected initial community composition, $N_{\text{ini,comm}}$, was estimated from the transfer dilution, high/low source state, equal source-volume mixing, and species-specific source CFU. For sequencing-based composition analysis, day-0 OD designs were projected into sequencing-fraction space using the mock-community calibration described below. Community compositions before and after the perturbation were measured by 16S sequencing to obtain relative abundance for each species.

### 3 Quantifying population abundance and community composition

#### 3.1 Plating and CFU counting

Cultures were quantified by drop plating serial dilutions on NM agar. Unless otherwise noted, cultures were serially diluted 10-fold in PBS in microtiter plates and 5 $\mu$L droplets from each dilution were plated onto NM agar. For the automated high-throughput workflow, the first dilution was prepared by transferring 5 $\mu$L culture into 45 $\mu$L PBS in 384-well plates, mixing on a MixMate at approximately 1800–2000 rpm, and plating 5 $\mu$L droplets from serial dilutions, typically $10^{-6}$ to $10^{-1}$ or $10^{-6}$ to $10^{-2}$, using a Viaflo 384. In workflows using acoustic liquid handling, the $10^{-1}$ dilution was prepared by pipetting 5 $\mu$L into 45 $\mu$L PBS, and subsequent 10-fold dilutions were generated by Echo transfer of 2.5 $\mu$L into 22.5 $\mu$L PBS. For selected manually processed plates, serial dilutions were prepared by transferring 10 or 20 $\mu$L culture into 90 or 180 $\mu$L PBS containing 0.4% Tween.

After droplets dried, agar plates were incubated at 30 $^\circ$C. Plates were imaged after colony growth, typically after 18–24 h and, when slower-growing colonies required additional separation, again on later days. Colony counts were obtained from plate or microscope images, with colonies assigned to species by the strain-specific colony morphologies of the 16-member strain panel where species-specific CFU were required. CFU values were reported as colonies per 5 $\mu$L of undiluted culture after multiplying the count from the selected dilution by the reciprocal dilution factor. These CFU measurements were used to estimate initial abundances from preculture CFU, transfer dilution, and mixing ratio, and to estimate endpoint abundances for single-species and pairwise experiments from the final-day plated cultures. Endpoint composition of the full community experiment was measured by 16S sequencing rather than by CFU, with CFU used for preculture and mock-community calibration and for selected plated checks.

#### 3.2 16S sequencing and data analysis

##### 3.2.1 DNA extraction and library preparation

Community and mock-community samples were processed from cell pellets in 384-well plates. Samples were centrifuged, the supernatant was removed, and pellets were resuspended in TES buffer. A 25 $\mu$L aliquot was transferred to a fresh 384-well PCR plate. Enzymatic lysis was initiated by acoustic dispensing of 100 nL ReadyLyse lysozyme solution (Lucigen/Biosearch Technologies; diluted 1:5 in TES) and 150 nL Metapolyzyme (Sigma-Aldrich/Merck; reconstituted in PBS) into each well, followed by overnight incubation at 30 $^\circ$C with shaking. The next day, 500 nL Proteinase K (New England Biolabs; 1:2 dilution of a 20 mg/mL stock) and 1.25 $\mu$L 20% SDS were added, giving 1% SDS final concentration, followed by incubation for 30 min at 55 $^\circ$C.

To improve lysis of species that are inefficiently lysed enzymatically, the lysate was transferred to deep-well plates containing 30–50 mg of 0.1 mm glass/$ZrO_2$ beads (BioSpec) per well and 40 $\mu$L water containing 50 nL RNase A (Omega Bio-Tek; 100 mg/mL). Plates were bead-beaten in a TissueLyser at 30 Hz for two 2.5 min intervals, with the plate flipped between intervals. Proteinase

K was heat-inactivated at 95 °C for 5 min, and lysates were diluted to one-third concentration in water before PCR.

Full-length 16S amplicons were generated in 5 $\mu$L reactions containing 2.5 $\mu$L 2X Hot-Start PCR Master Mix (Biotechrabbit), 1.4 $\mu$L PCR-grade water, 0.05 $\mu$L each of 20 $\mu$M forward and reverse barcoded primers, and 1 $\mu$L template prepared by a further fivefold dilution of the one-third-strength lysate in water. The template addition corresponded to 0.2 $\mu$L of one-third-strength lysate per reaction. The thermocycling program was 94 °C for 5 min; 30 cycles of 94 °C for 1 min, 55 °C for 1 min, and 72 °C for 2 min; followed by 72 °C for 10 min and a final hold at 4 °C.

Amplicon libraries were prepared following Oxford Nanopore Technologies' Ligation sequencing amplicons V14 workflow for SQK-LSK114 (`https://nanoporetech.com/document/ligation-sequencing-amplicons-sqk-lsk114`), using the MinION or PromethION device branch as appropriate for each sequencing run. Approximately 2000 fmol amplicon DNA in 100 $\mu$L was used as input. Reaction scale was increased relative to the standard low-input amplicon workflow, and incubation times were extended: end repair was performed for 20 min at 20 °C followed by 20 min at 65 °C, with 0.6X AXP bead cleanup. Adapter ligation used Quick T4 ligase for 20 min, followed by 0.5X AXP bead cleanup. Library quality was checked by PicoGreen quantification and 2% agarose gel electrophoresis; the expected PCR product was approximately 1.6 kb. Sequencing was performed in two Oxford Nanopore runs using MinION and PromethION devices.

##### 3.2.2 Mock community preparation

Two mock-community plates were prepared and sequenced alongside the experimental samples to measure species-specific differences between OD-based mixing ratios and recovered sequencing fractions. The mock composition table contained 192 samples across two plates. Each mock sample contained 8 nonzero species from the 16-species pool, with known OD-based input compositions. The design included all-high-OD mixtures, one-high-OD/seven-low-OD mixtures, two-high-OD/six-low-OD mixtures, and two sets of mixtures drawn from the experimental initial-condition table, where the high and low source states corresponded to OD5 and OD0.05, respectively. These categories contained 40, 40, 40, 40, and 32 mock samples, respectively. OD and CFU summaries for the OD5 source cultures were recorded for all 16 species; the source notes indicate that the CFU estimate for species 78 was underestimated by at least an order of magnitude because of colony interference.

Mock-community count data were processed with the same read-processing, background-correction, and sequencing-quality filters as experimental samples. The filtered mock data were used to fit species-specific OD-to-sequencing conversion factors, $k_{\mathrm{OD}\to\mathrm{seq}}$. For each species, $k_i > 0$ was estimated by minimizing the squared difference between normalized OD-weighted fractions and normalized sequencing fractions:

$$p_i^{(\mathrm{OD}\to\mathrm{seq})} = \frac{\mathrm{OD}_i k_i}{\sum_j \mathrm{OD}_j k_j}.$$

The fitted conversion was then used to project day-0 community OD compositions from `ini_comm_8s.csv` into sequencing-fraction space. For the calculated day-0 samples, these fractions were converted to read counts by assuming 4000 total reads.

##### 3.2.3 Sequencing data analysis

Raw Oxford Nanopore reads were processed into sample-by-species count tables with a reproducible workflow. Large basecalled `fastq.gz` files were first split into 1,000,000-read chunks to make quality filtering and demultiplexing tractable in parallel. Reads were retained only if they had mean quality at least Q15 and length 1400–1800 bp, enriching for near-full-length 16S amplicons while removing truncated products and low-quality reads. The retained reads were demultiplexed with MiniBar [5] with a maximum edit distance of 6 at each barcode end and a 150 bp barcode search window. We processed the chunks concurrently using GNU Parallel [6]. Reads assigned in the reverse orientation were reverse-complemented before downstream analysis.

Species assignment used a curated 16-species full-length 16S reference database. This database was generated from previous single-strain Nanopore sequencing data rather than from the mixed-community reads: high-quality reads for each strain were aligned, consensus bases were called using a 90% agreement threshold with IUPAC ambiguity codes where needed, and the 16 consensus sequences were combined into one FASTA reference. The reference represented species 4, 6, 27, 66, 79, 81, 107, MYb27, 13, 48, 51, 75, 78, 80, 84, and 95.

Before mapping, reads were screened against the curated reference database with reference-based chimera detection in `vsearch`. This step removed likely PCR chimeras that could otherwise map partially to more than one species. Nonchimeric reads were then mapped to the same database with `minimap2` using the Nanopore read preset. Only primary alignments with mapping quality at least 20 were counted as species assignments. Reads that did not map, mapped with low confidence, or had an edit distance larger than expected from the Q15 quality filter were kept as quality-control categories rather than assigned to species. The high-edit-distance threshold was $10^{-Q/10} \times 1500 + 1$, which equals 48 for Q15. Per-sample count files were generated with `samtools` and combined into count tables with a custom Python script. Software versions recorded in the pipeline environments were `seqkit` 2.8.2, `NanoFilt` 2.8.0, `vsearch` 2.28.1, `minimap2` 2.28, and `samtools` 1.19.2.

Count tables from the two sequencing runs were then merged for downstream analysis. To correct low-level barcode hopping or carryover, each species’ background count was estimated from samples whose inoculated species set excluded that species: unexpected raw counts below 50 were collected, and one plus the integer 99th percentile was used as the species-specific background. The resulting correction was small across the 16 species, ranging from 1 to 6 reads per species per sample with a median of 2 reads. This background was subtracted from raw species counts and negative values were clipped to zero. After this correction, reads assigned to species absent from the inoculated species set were removed from species abundances and instead counted as unexpected reads.

Samples were retained only if they had more than 50 processed reads, less than 1% unknown reads (unexpected species plus unmapped reads), less than 10% high-edit-distance reads, and less than 2% unmapped or low-mapping-quality reads among raw reads. When a sample appeared in both sequencing runs, the single available run was retained if only one existed. If both existed and exactly one passed quality control, the passing run was retained. If both passed, or if both failed before merging, species and quality-control counts were summed across runs and the quality filters were recalculated on the combined sample.

### 4 Generalized Lotka–Volterra Model with Optional Allee Effect

#### 4.1 Model Overview

We use a generalized Lotka–Volterra (gLV) model with an optional Allee-effect multiplier as an analytically tractable simulation model. The dynamics are

$$\frac{dN_i}{dt} = r_i^{\text{eff}} N_i \left( 1 + \frac{1}{K_i} \sum_{j=1}^{S} A_{ij} N_j \right) \frac{N_i^{\theta_i}}{N_i^{\theta_i} + \beta_i^{\theta_i}} - \delta N_i, \tag{1}$$

with an effective growth rate

$$r_i^{\text{eff}} = r_i \frac{K_{\text{comm}} - \sum_{j=1}^{S} N_j}{K_{m,\text{comm}} + \left(K_{\text{comm}} - \sum_{j=1}^{S} N_j\right)}, \tag{2}$$

where $K_{\text{comm}} = 3.0$ and $K_{m,\text{comm}} = 0.1$. In most scenarios $r_i^{\text{eff}} \approx r_i$, and this community-capacity term mainly prevents unrealistic blow-up when mutualistic interactions dominate. We set $r_i = 0.8$, $K_i = 1$, $A_{ii} = -1$, $\delta = 0$, and $\theta_i = 1$. The Allee multiplier is assigned a value of zero in the $0/0$ case. Setting $\beta_i = 0$ gives the ordinary gLV layer, for which an isolated species has logistic-form dynamics with equilibrium near $N_i^* = 1$. In the scenario with Allee effects, each species has an independently drawn threshold

$$\log_{10}(\beta_i) \sim \mathcal{N}(-2, 2^2). \tag{3}$$

The resulting species-level threshold distribution has median 0.01.

We integrated the ODEs in Python 3.12 using adaptive RK45, with absolute tolerance $10^{-6}$ and relative tolerance $10^{-3}$.

#### 4.2 Hierarchical Interaction Matrix

We adapted hierarchical and structured random-interaction models (Poley et al., 2023; Allesina et al., 2015) to generate matrices with controlled competitive hierarchy and reciprocal-interaction correlation, separating the effect of network organization from mean interaction strength.

We set the diagonal to self-limitation, $A_{ii} = -1$. For $i \neq j$, we generate interactions as

$$A_{ij} = \mu_A + \sigma z_{ij} + \nu(x_i - x_j), \tag{4}$$

where $(z_{ij}, z_{ji})$ is a bivariate normal pair from $N(0, 1)$ with correlation $\gamma$ (we use $\gamma = 0$), and $x_i$ are sorted hierarchy positions from $U(0, 1)$ draws: $x_{(1)} \geq \cdots \geq x_{(S)}$.

This construction makes hierarchy interpretable: if $x_i > x_j$, then $A_{ij} > A_{ji}$ on average, so higher-ranked species are less harmed by lower-ranked species. We control hierarchy with $H_A \in [0, 1]$ while keeping total interaction variance approximately fixed to:

$$\text{Var}(A_{ij}) \approx \sigma^2 + \frac{\nu^2}{6} = \sigma_{\text{total}}^2, \tag{5}$$

implemented via substituting the following into Eq. (4)

$$\sigma = \sigma_{\text{total}}\sqrt{1 - H_A}, \qquad \nu = \sigma_{\text{total}}\sqrt{6H_A}. \tag{6}$$

The $1/6$ term is an approximate correction term for the variance of the triangle distribution $(x_i - x_j)$. This design ensures that both $\text{Var}(A_{ij})$ and $\text{Mean}(A_{ij})$ stay the same across different hierarchy $H_A$ levels, so that we can largely isolate the effect of hierarchy level.

#### 4.3 Random Parameter Generation

We varied mean interaction strength and hierarchy level in two scenarios (Supplementary Table 2). For the scenario without Allee effects, we generated 400 independent species sets for each of five interaction means and six hierarchy levels (12,000 systems). This analytically tractable scenario allowed us to reconstruct systems compatible with pairwise outcomes and quantify composition and divergence uncertainty given pair outcomes. For the general scenario with Allee effects, we generated

| Parameter | Meaning | Value / Distribution (default) |
|---|---|---|
| *Fixed Parameters* | | |
| $S$ | Number of species | 8 |
| $r_i$ | Intrinsic growth rate | 0.8 for all $i$ |
| $K_i$ | Species carrying-scale parameter | 1 for all $i$ |
| $\delta$ | Dilution rate | 0 |
| $A_{ii}$ | Self-limitation | $-1$ |
| $K_{\text{comm}}$ | Community capacity | 3.0 |
| $K_{m,\text{comm}}$ | Capacity half-saturation | 0.1 |
| $\sigma_{\text{total}}$ | Total off-diagonal scale | 0.5 |
| $\gamma$ | Reciprocal-noise correlation | 0 |
| $\theta_i$ | Allee multiplier exponent | 1 for all $i$ |
| *Scenario without Allee effects* | | |
| $\mu_A$ | Mean off-diagonal interaction | $\{-1.4, -1.2, -1.0, -0.8, -0.6\}$ |
| $H_A$ | Hierarchy level | $\{0.0, 0.2, 0.4, 0.6, 0.8, 1.0\}$ |
| Replicates | Independent species sets per $(\mu_A, H_A)$ | 400 |
| $\beta_i$ | Allee threshold | 0 for all $i$ |
| *General scenario with Allee effects* | | |
| $\mu_A$ | Mean off-diagonal interaction | $\{-1.4, -1.0, -0.6\}$ |
| $H_A$ | Hierarchy level | $\{0.0, 0.2, 0.4, 0.6, 0.8, 1.0\}$ |
| Replicates | Independent species sets per $(\mu_A, H_A)$ | 100 |
| $\beta_i$ | Species-level Allee threshold | $\log_{10}(\beta_i) \sim \mathcal{N}(-2, 2^2)$ |

Supplementary Table 2: Parameter generation for scenarios without and with Allee effects.

100 independent species sets for each of three interaction means and the same six hierarchy levels (1,800 systems). We included this scenario to evaluate practical prediction methods under more complex dynamics. Practical prediction methods were evaluated in both scenarios; subsets used in individual analyses are specified with the corresponding figures.

The conditional graphical analysis of systems with Allee effects selected a higher-replication subset from a separate simulation ensemble generated with the same model equations and fixed parameters. The analyzed subset fixed $\mu_A = -1.0$, crossed the six hierarchy values above with three geometric-mean Allee thresholds, $\bar{\beta} \in \{10^{-4}, 10^{-3}, 10^{-2}\}$, and contained 400 independently generated species sets per cell (7,200 systems total). Within a species set, thresholds were drawn as $\log_{10}(\beta_i) \sim \mathcal{N}(\log_{10} \bar{\beta}, 2^2)$. This design was used for the conditional-strength landscape with Allee effects and its representative graphs; it is distinct from the 100-system-per-cell scenario with Allee effects used for the other simulation summaries.

#### 4.4 Simulation Protocols

We integrated all gLV simulations, with and without Allee effects, over $t \in [0, 5000]$, by which time most communities had reached equilibrium.

**Single-species growth.** For each species, we simulate a one-species submodel from $N_{\text{ini}} \in \{10^{-7}, \ldots, 10^{0}\}$. These simulations provide the single-species growth curves used to quantify Allee effects, with simulations without Allee effects serving as the baseline.

**Pairwise interactions.** For each pair, we simulate from a $3 \times 3$ grid of initial populations: $(N_{i,\text{ini}}, N_{j,\text{ini}}) \in \{0.005, 0.05, 0.5\}^2$.

**Community dynamics.** For each full 8-species model, we simulate 24 initial conditions in which each species is independently initialized at $1/8$ or $0.01/8$ with equal probability. The same nine pairwise and 24 community initial conditions are shared across parameter settings and the scenarios with and without Allee effects.

### 5 Calculating ecological properties and summary statistics

#### 5.1 Overview

We compute metrics at four levels: single-species, pairwise, interaction-network, and community. We apply the same core definitions to experiments and simulations, only change thresholds where measurement scales differ (for example, CFU in experiments versus dimensionless abundances in simulations) and add pre-processing to deal with experimental noise.

For quick reference, Supplementary Table 3 summarizes what each metric captures in intuitive terms.

#### 5.2 Single-strain growth metrics and Allee effects

For each species, growth is initiated from multiple initial population sizes $N_{\text{ini}}$ spread on a $\log_{10}$ scale. Final population size $N_{\text{fin}}$ is measured at endpoint of the experiment or simulation. A species is classified as “growing” at a given $N_{\text{ini}}$ if $N_{\text{fin}} \geq \theta_{\text{growth}}$, and “not growing” otherwise, where $\theta_{\text{growth}} = 0.1$ (dimensionless) in simulations and $\theta_{\text{growth}} = 10\,\text{CFU}$ per $5\,\mu\text{L}$ in experiments.

A species exhibits an *Allee effect* when there exists a critical initial density—the *Allee threshold* $\theta_{\text{Allee}}$—above which the population can grow and below which the population fails to grow. From species-level outputs, we calculate *Allee-effect prevalence* ($F_{\text{Allee}}$), the *median Allee threshold* ($\widetilde{\theta}_{\text{Allee}}$) and the *maximum Allee threshold* ($\theta_{\text{Allee}}^{\text{max}}$):

$$F_{\text{Allee}} = \frac{\text{number of species with Allee effect}}{\text{total number of species in set}}, \tag{7}$$

$$\widetilde{\theta}_{\text{Allee}} = \text{median}_i\big(\theta_{\text{Allee},i}\big), \tag{8}$$

$$\theta_{\text{Allee}}^{\text{max}} = \text{max}_i\big(\theta_{\text{Allee},i}\big). \tag{9}$$

In downstream analysis, we mostly use log10-transformed threshold values.

**Experimental data.** Initial inocula below 1 CFU per 5 $\mu$L were excluded because establishment can be dominated by random sampling noise. For each species and glucose medium, we pooled the retained initial densities and classified growth and no growth using the final-count threshold $\theta_{\text{growth}} = 10$ CFU per 5 $\mu$L. Growth at every tested density indicated “always grow”, no growth at every density indicated “always extinct”, and the occurrence of both outcomes indicated an Allee effect, or monospecies bistability. Strain 48 was classified as ultimately extinct in both media from its continuing decline, although it had not reached extinction by day 6. This trajectory-based classification was applied before calculating prevalence.

We estimated a finite Allee threshold by the geometric mean of the lowest initial density supporting growth and the highest initial density failing to grow. For noisy series these two observations can

| Metric | Intuitive meaning | Included in the conditional graph (Section 10.2)? |
| --- | --- | --- |
| *Single-species level* | | |
| Allee-effect prevalence ($F_{\text{Allee}}$) | Fraction of species that require a sufficiently high starting density to grow. | Yes, where applicable |
| Median Allee threshold ($\widetilde{\theta}_{\text{Allee}}$) | Typical Allee threshold across species in the same species set. | No |
| Maximum Allee threshold ($\theta_{\text{Allee}}^{\text{max}}$) | Largest Allee threshold in the species set (the hardest species to establish from low density). | No |
| *Pairwise level* | | |
| Strict pair-bistability fraction ($B_{\text{pair}}^{\text{strict}}$) | Conservative estimate of how many species pairs are bistable. | Yes for experiments |
| Permissive pair-bistability fraction ($B_{\text{pair}}^{\text{permissive}}$) | Permissive estimate of how many species pairs are bistable. | No |
| Strict pairwise interaction strength ($I_{\text{pair}}^{\text{strict}}$) | Conservative estimate of the mean number of fitted gLV coefficients below $-1$ per pair. | No |
| Permissive pairwise interaction strength ($I_{\text{pair}}^{\text{permissive}}$) | Permissive estimate of the mean number of fitted gLV coefficients below $-1$ per pair. | No |
| Pair-bistability fraction ($B_{\text{pair}}$) | Simulation analog of the experimental strict pair-bistability fraction. | Yes for simulations |
| Pairwise interaction strength ($I_{\text{pair}}$) | Simulation analog of the experimental interaction-strength metric. | No |
| *Interaction-network level* | | |
| Hierarchy (pairwise alignment; $H_{\text{pair}}$) | Weighted consistency of competitive advantages across complete three-species subsets. | No |
| Top-down control ($T$) | Gap between the less-favorable performance of the top-ranked species and the more-favorable performance of the runner-up. | Yes |
| Top-species minimum score ($C_{\text{top,min}}$) | Less-favorable competitive performance of the top-ranked species across partners. | No (robustness only) |
| Top-species maximum score ($C_{\text{top,max}}$) | More-favorable competitive performance of the top-ranked species across partners. | No |
| Top-species state dependence ($\Delta C_{\text{top}}$) | Difference between the less- and more-favorable scores of the top-ranked species; more negative values indicate greater state dependence. | No |
| *Community level* | | |
| Community divergence ($D$) | Average Aitchison distance among community endpoints. | Yes |
| Multistability ($M$) | One minus the fraction of outcomes in the largest composition cluster; larger values indicate more outcomes outside the largest endpoint state. | Yes |
| Biomass variability ($\text{CV}_{\text{OD}}$) | Temporal coefficient of variation of total community OD (experimental only). | No |

Supplementary Table 3: Plain-language summary of metrics used across analysis levels.

occur in either order; they were sorted to define the lower and upper bounds. For numerical summaries across species, a zero lower bound was replaced by 1 and an infinite upper bound by $10^8$ CFU per 5 $\mu$L before taking the geometric mean. These substitutions allow finite summaries but do not change the growth classifications. Threshold summaries were transformed as $\log_{10}(1 + \text{threshold})$.

**Simulation data.** Since there is no noise, we simply define $\theta_{\text{Allee}} = \min\{N_{\text{ini}} : \text{species grows}\}$, corresponding to $\theta_{\text{lower}}$ in experiment. If a species never grows at any tested density ('never grow'), its threshold is assigned to be 10 (dimensionless, $10 \times K_i$, with $K_i = 1$ in these simulations). We count a species as having Allee effect if $\theta_{\text{Allee}} > 10^{-4}$.

#### 5.3 Pairwise outcome metrics

Colonies that could not be assigned to either species by colony morphology were recorded as unidentified or unexpected colonies. We excluded pair-culture measurements when these colonies exceeded 5% of total CFU, allowing a small tolerance for colonies that were difficult to distinguish and for contamination that could arise during serial dilution and plating.

For each pair $(i, j)$, we classify outcomes from different initial conditions and biological replicates into discrete states based on extinction and bistability thresholds. We defined a community-extinction threshold $\theta_{\text{ext}}$ (total CFU $< 100$ per 5 $\mu$L for experiments; $10^{-4}$ for simulations) to identify low-abundance communities likely approaching extinction. We used a gap threshold $\Delta_{\text{bistable}} = 0.5$ to distinguish non-extinction states.

- Experimental outcomes with total CFU below the threshold are classified as a **mutual extinction state**.

For experimental outcome classification, each species' fraction was its CFU count divided by total CFU. For simulations and composition fitting, fractions were calculated using only the abundances of the two species:

$$f_{i \leftarrow j}^{(k)} = \frac{N_{i,\text{fin}}^{(k)}}{N_{i,\text{fin}}^{(k)} + N_{j,\text{fin}}^{(k)}}. \tag{10}$$

If the pair culture was classified as extinct, we assigned $f_{i \leftarrow j}^{(k)} = f_{j \leftarrow i}^{(k)} = 0$; the two fractions are therefore not complements in the extinction state.

We then evaluate the distribution of $f_{i \leftarrow j}^{(k)}$ across different initial condition $k$ to identify none-extinct steady states:

- If a gap $\geq \Delta_{\text{bistable}}$ exists in the distribution of $f_{i \leftarrow j}^{(k)}$, the non-extinction outcomes are partitioned into **two distinct states** on either side of that gap (indicating bistability).

- If no such gap exists, all non-extinction outcomes belong to **one single state**.

**Strict and permissive pair-bistability fractions.** A pair is classified as multistable when it exhibits multiple distinct outcome states—including the extinction state—as defined above. Because experimental replicates are noisy, we distinguish three certainty levels:

- *Clearly multistable*: at least two states (among extinction, lower-$f_i$ and higher-$f_i$) each contain $\geq 2$ biological replicates;

- *Potentially multistable*: two or more states are observed, but fewer than two of them contain $\geq 2$ biological replicates (the apparent multistability could reflect noise);

- *Clearly monostable*: only one state is observed and contains all replicates.

For the endpoint-state summary in Fig. S13, a non-extinct state is classified as coexistence when both cluster-mean species fractions are at least 0.001 (0.1%), and as exclusion otherwise. This state-type threshold does not change the clustering or the stability categories above. Each observed state is counted once. Within each stability category, the inner donut ring shows the proportions of extinction, coexistence and exclusion states, scaled to the angular span of the corresponding outer pair-count sector. Distinct coexistence states can therefore contribute to pairwise multistability.

The *strict pair-bistability fraction* is the lower-bound estimate, and the *permissive pair-bistability fraction* is the upper-bound estimate:

$$B_{\text{pair}}^{\text{strict}} = \frac{\text{number of clearly multistable pairs}}{\text{number of classified pairs}}, \tag{11}$$

$$B_{\text{pair}}^{\text{permissive}} = \frac{\text{number of clearly + potentially multistable pairs}}{\text{number of classified pairs}}. \tag{12}$$

**Strict and permissive pairwise interaction strengths.** Following previous studies [3, 7], we define pairwise interaction strength as the number of fitted Lotka–Volterra interaction coefficients below $-1$: coexistence has neither coefficient below $-1$ (score 0), exclusion has one (score 1), and bistability has both (score 2). The mutual-extinct states are rare and are not compatible with the gLV framework, so we *ignore* them and classify pairs based only on their non-extinction outcomes. For each pair with at least one non-extinction replicate, we examine the non-extinction states using an experimental relative-abundance threshold $\theta_{\text{coexist}} = 0.001$:

- If both non-extinction states are present (i.e., the gap criterion is met among non-extinction replicates): the pair is *bistable*, scored $s_{ij} = 2$;

- If only one non-extinction state is present: we check the mean $f_i^k$ in that state; if $\theta_{\text{coexist}} <= \text{mean}(f_i^k) <= 1 - \theta_{\text{coexist}}$, the pair shows *coexistence* ($s_{ij} = 0$); otherwise, the pair shows *competitive exclusion* ($s_{ij} = 1$);

- If only the extinction cluster is observed (no non-extinction replicates): the pair is excluded ($s_{ij} = \text{NaN}$).

For *strict pairwise interaction strength*, a non-extinction state is retained only if it is supported by at least two biological replicates; for *permissive pairwise interaction strength*, one replicate is sufficient. We apply the scoring rule above to the retained states. If only one state is retained, its mean species fraction determines whether the score is coexistence (0) or exclusion (1):

$$I_{\text{pair}}^{\text{strict}} = \overline{s}_{\text{strict}} = \frac{1}{|\mathcal{P}|} \sum_{(i,j) \in \mathcal{P}} s_{ij}^{\text{strict}}, \tag{13}$$

$$I_{\text{pair}}^{\text{permissive}} = \overline{s}_{\text{permissive}} = \frac{1}{|\mathcal{P}|} \sum_{(i,j) \in \mathcal{P}} s_{ij}^{\text{permissive}}, \tag{14}$$

where $\mathcal{P}$ is the set of pairs with at least one retained non-extinction state for the corresponding metric. The key distinction between the two pairwise metrics is that bistability fraction treats extinction as one of the possible alternative stable states (a pair switching between extinction and growth is multistable), whereas interaction strength excludes extinction-only pairs and classifies the remaining non-extinction outcomes to characterize the competitive interaction strength between species.

**Simulation data.** Deterministic pairwise simulations have no replicate noise and the outcomes are clearly clustered into different states, so there is no strict/permissive distinction. We therefore report one *pair-bistability fraction*, $B_{\text{pair}}$, and one *pairwise interaction strength*, $I_{\text{pair}}$, as the simulation analogs of the experimental metrics.

**Literature data.** Published pairwise evidence included quantitative abundances, reported outcome categories, and inhibition or growth-response assays. Assay-specific processing, replicate aggregation and study inclusion for the hierarchy and prediction analyses are described in Sections 9.1 and 9.5.

#### 5.4 Interaction-network metrics

##### 5.4.1 Hierarchy

**Pairwise alignment.** We quantified interaction hierarchy using a continuous extension of triangle transitivity [8]. Averaging over species trios with all three pairwise measurements keeps the scale comparable across species sets with different numbers of species and is robust to missing pairwise measurements. Our extension weights comparisons by relative abundance differences, giving more weight to exclusion than to dominance when both species coexist.

We defined the mean competitive margin of species $i$ against species $j$ as

$$q_{ij} = \left\langle \frac{N_i - N_j}{N_i + N_j} \right\rangle_{\text{pair}}, \qquad q_{ji} = -q_{ij}. \tag{15}$$

To assess whether the advantage of $i$ over $j$ agrees with their performance against a third species $k$, we calculated

$$A_{ij|k} = q_{ij}(q_{ik} - q_{jk}). \tag{16}$$

For example, if $i$ dominates $j$ and also performs better than $j$ against $k$, both factors are positive and the comparison supports a consistent competitive order. Opposite signs indicate disagreement.

We combined the three comparisons within each species triple:

$$H_{\text{pair}} = \frac{1}{2|\mathcal{T}|} \sum_{(i,j,k)\in\mathcal{T}} \left[ \underbrace{q_{ij}(q_{ik} - q_{jk})}_{i \text{ versus } j} + \underbrace{q_{ik}(q_{ij} - q_{kj})}_{i \text{ versus } k} + \underbrace{q_{jk}(q_{ji} - q_{ki})}_{j \text{ versus } k} \right]. \tag{17}$$

Here, $\mathcal{T}$ contains triples with $i < j < k$ and usable observations for all three pairs; endpoints where both species were extinct were excluded when calculating the margins. The factor $1/2$ avoids counting each margin product twice.

Comparisons are weighted by the competitive margins: consistent exclusion gives $|q_{ij}| = 1$, whereas unequal coexistence gives a smaller margin and therefore less weight. Equal abundance gives zero. This measured hierarchy is distinct from the imposed model parameter $H_A$; it is undefined without a complete triple.

For the empirical hierarchy survey (Fig. 3B), competitive margins were defined differently when interactions were measured using assays other than coculture experiments; the definitions are given in Section 9.1. Studies with nested designs were represented by the enclosing species network for each condition. Our study contributes one full 16-strain network per glucose medium. Null networks permute observed margins among measured links and randomize their signs (1,999 draws), preserving margin magnitudes and link coverage. We report central 90% null intervals and one-sided, plus-one-corrected $p$ values; the unadjusted significance threshold is 0.05, excluding degenerate nulls.

##### 5.4.2 Alternative hierarchy measures

For robustness, we compared pairwise alignment with three alternative hierarchy measures using the same competitive margins (Fig. S30). *Unweighted triangle transitivity*, $H_{\text{tri}}$, retains only the direction of each advantage: we replaced $q_{ij}$ by $\text{sign}(q_{ij})$ in Eq. 17 and used complete triples with no tied pairs. Coexistence therefore contributes a direction whenever the mean abundances differ. The score is undefined if no such triple is available.

*Weighted global-order agreement* measures how closely the pairwise competitive advantages follow a single species ranking, extending the minimum-inconsistency ordering of Slater [9]:

$$H_{\text{order}} = \frac{1}{|\mathcal{P}|} \max_{\pi} \sum_{(i,j)\in\mathcal{P},\ i<j} q_{ij}\,\text{sign}(\pi_j - \pi_i). \tag{18}$$

Here, $\pi_i$ is the position of species $i$ in the ranking, with stronger competitors placed earlier and each species assigned a distinct position. $\mathcal{P}$ contains species pairs with usable measurements, each counted once. We choose the ranking that maximizes agreement with the measured competitive margins and average over these pairs. Exclusion receives more weight than unequal coexistence; pairs with no average abundance difference contribute zero.

*Weighted Landau index* measures how unevenly competitive advantages are distributed among species. We extended Landau's linearity index [10] by replacing binary wins with fractional wins, $(1 + q_{ij})/2$. For each species, we subtracted the neutral value $1/2$ from each fractional win and summed across measured partners:

$$c_i = \sum_{j\in\mathcal{N}_i} \left( \frac{1 + q_{ij}}{2} - \frac{1}{2} \right) = \frac{1}{2} \sum_{j\in\mathcal{N}_i} q_{ij}, \qquad H_{\text{Landau,w}} = \frac{12}{S(S^2 - 1)} \left( \sum_i c_i^2 + \frac{m}{2} \right). \tag{19}$$

Here, $S$ is the number of species, $\mathcal{N}_i = \{j : \{i, j\} \in \mathcal{P}\}$ contains the measured partners of species $i$, and $m$ is the number of unmeasured species pairs. Following de Vries [11], we treated either species as equally likely to win each unmeasured pair. Averaging over these independent assignments gives the correction $m/2$; measured margins remain unchanged.

For complete networks with binary wins and no ties, the unweighted Landau index is linearly related to unweighted triangle transitivity:

$$H_{\text{Landau}} = \frac{3 + (S - 2)H_{\text{tri}}}{S + 1}. \tag{20}$$

##### 5.4.3 Pair–community consistency

**Pair–community consistency.** For each pair of species $i$ and $j$, let $N_i, N_j$ denote abundances in pair culture and $N_i', N_j'$ abundances in a community endpoint. We compared the mean pair-culture competitive margin with the margin in each community endpoint:

$$q_{ij} = \left\langle \frac{N_i - N_j}{N_i + N_j} \right\rangle_{\text{pair}}, \qquad q_{ij}' = \frac{N_i' - N_j'}{N_i' + N_j'}.$$

Among community endpoints obtained from all tested initial mixtures, we retained those in which at least one of the two species exceeded 1% of total community abundance. Below, brackets denote averaging over these retained community endpoints. We included a focal pair in $\mathcal{P}_C$ only when at least four community endpoints met this criterion and its pair-culture margin $q_{ij}$ was available. These endpoints came from 24 initial mixtures per species set in the simulations; the number of observed endpoints, including replicates of the same initial mixture, varied among experimental datasets. Pair–community consistency was then

$$C = \frac{1}{|\mathcal{P}_C|} \sum_{(i,j)\in\mathcal{P}_C} q_{ij} \left\langle q'_{ij} \right\rangle. \tag{21}$$

Positive contributions indicate that the same species has the competitive advantage in pair culture and in the community; negative contributions indicate a reversal. Multiplication gives less weight to weak competitive margins. For our study, we first converted community composition to CFU-equivalent proportions using the species-specific CFU-to-sequencing calibration, so that community and pair-culture margins were comparable. The abundance cutoff was also applied to these CFU-equivalent proportions.

**Alternative pair–community consistency.** *Pair–community discrepancy.* To check that the hierarchy–consistency relationship did not depend on the product-based score, we also calculated the mean absolute discrepancy between pair-culture and community margins:

$$\Delta_{\mathrm{PC}} = \frac{1}{|\mathcal{P}_C|} \sum_{(i,j)\in\mathcal{P}_C} \left\langle \left| q_{ij} - q'_{ij} \right| \right\rangle. \tag{22}$$

The same species sets, focal pairs and retained endpoints were used for both scores. Absolute differences were calculated before averaging over endpoints, then averaged equally across focal pairs. This score ranges from zero to two; zero indicates exact preservation of the focal species ratio, and smaller values indicate closer agreement. The general relationship with hierarchy was consistent across the two definitions (Fig. S20). Repeating the analysis with a 0.1% abundance cutoff gave the same qualitative trends (not shown).

##### 5.4.4 Top-down control

**Top-down control.** For each species pair, we summarized the fraction of species $i$, $f_{i\leftarrow j}$, defined in Section 5.3. For experimental and literature data, we first grouped non-extinct endpoints into states and calculated the mean fraction within each state, $\bar{f}^{(s)}_{i\leftarrow j}$. We then defined the minimum, mean and maximum state fractions as $\ell_{ij} = \min_s \bar{f}^{(s)}_{i\leftarrow j}$, $m_{ij} = \mathrm{mean}_s\, \bar{f}^{(s)}_{i\leftarrow j}$, and $u_{ij} = \max_s \bar{f}^{(s)}_{i\leftarrow j}$. Giving each state equal weight prevents more frequently sampled states from dominating the score. With only one retained state, all three summaries are equal. For simulations, we calculated the minimum, mean and maximum directly across non-extinct endpoints.

We averaged these fractions equally across measured partners to obtain each species' mean, minimum and maximum competition scores:

$$\mathrm{CS}_{i,\mathrm{mean}} = \mathrm{mean}_j\, m_{ij}, \tag{23}$$

$$\mathrm{CS}_{i,\mathrm{min}} = \mathrm{mean}_j\, \ell_{ij}, \tag{24}$$

$$\mathrm{CS}_{i,\mathrm{max}} = \mathrm{mean}_j\, u_{ij}. \tag{25}$$

We ranked species by decreasing $\mathrm{CS}_{i,\mathrm{mean}}$ and indexed them by rank, with 1 denoting the top competitor and 2 the runner-up. Top-down control is the top competitor's minimum score minus the runner-up's maximum score.

$$T = \mathrm{CS}_{1,\min} - \mathrm{CS}_{2,\max}. \tag{26}$$

**Top-species scores.** For the top competitor alone, we calculated the *top-species minimum score*, *top-species maximum score* and *top-species state dependence*, respectively (Fig. S31 and Fig. S32).

$$C_{\mathrm{top},\min} = \mathrm{CS}_{1,\min}, \tag{27}$$

$$C_{\mathrm{top},\max} = \mathrm{CS}_{1,\max}, \tag{28}$$

$$\Delta C_{\mathrm{top}} = \mathrm{CS}_{1,\min} - \mathrm{CS}_{1,\max}. \tag{29}$$

The difference $\Delta C_{\mathrm{top}}$ is non-positive. More negative values indicate greater variation in the top competitor's performance across pairwise states.

#### 5.5 Community divergence and multistability

We quantified community divergence by the mean Aitchison distance between endpoint compositions, following Silverstein et al. [12]. We quantified multistability separately by clustering endpoints. Aitchison distance compares log-ratios, capturing proportional changes in less abundant species that contribute relatively little to Bray–Curtis dissimilarity. We compared key results using Bray–Curtis dissimilarity in Fig. S6 and Fig. S26.

For each culture we selected its pre-perturbation composition (day 10 in 2022 or day 9 in 2024) when it passed sequencing quality control (1,097 cultures). We used the day 16 composition when the earlier measurement was unavailable (40 cultures). The remaining 15 cultures lacked a usable sample at either time. This gave each culture equal weight and prioritized assembly before the mock invasion. We used the same 1,137 endpoints for divergence, multistability, pair–community consistency and prediction scoring. For divergence and composition prediction we normalized abundances over the eight inoculated species. Let $n$ denote the number of selected endpoints per species set (21–24). For simulations, $n = 24$.

Each endpoint is represented as a composition vector $\mathbf{p} = (p_1, \ldots, p_S)$, where $p_i = N_i / \sum_j N_j$ is the relative abundance of species $i$ clipped at $\epsilon = 10^{-3}$, which corresponds to the detection limit in the experiment. We then apply the centered log-ratio (CLR) transformation with base-10 logarithms:

$$\mathrm{clr}(\mathbf{p}) = \Big(\log_{10}(p_1) - g,\ \ldots,\ \log_{10}(p_S) - g\Big), \qquad g = \frac{1}{S}\sum_{i=1}^{S} \log_{10}(p_i). \tag{30}$$

The Aitchison distance between two compositions is the Euclidean distance in CLR space:

$$d_A(\mathbf{p}_a, \mathbf{p}_b) = \left\| \mathrm{clr}(\mathbf{p}_a) - \mathrm{clr}(\mathbf{p}_b) \right\|_2. \tag{31}$$

To identify states on a common basis before and after perturbation, we clustered all available compositions from both sampling days within each species set (2,120 samples in total). We used the full 16-strain sequencing profiles for this pooled dendrogram, with average linkage on Aitchison distances and a cut at 3.0 chosen by visual inspection (Fig. S1). Each selected endpoint retained its pooled cluster assignment. We calculated cluster frequencies using only the selected endpoints and identified the largest cluster from those counts. Let $n_c$ be the number of selected endpoints in cluster $c$, so $\sum_{c \in C} n_c = n$. For simulations we applied the same linkage and threshold to the 24 endpoints. For transitions we compared both observations of each culture with measurements at both times.

We define community divergence $D$ and multistability $M$ as

$$D = \frac{1}{\binom{n}{2}} \sum_{a<b} d_A(\mathbf{p}_a, \mathbf{p}_b)\,, \tag{32}$$

$$M = 1 - \frac{\max_c n_c}{n}. \tag{33}$$

Divergence $D$ describes how far apart endpoints are from each other. Multistability $M$ describes one minus the fraction of sampled outcomes in the largest basin of attraction, as estimated by the largest endpoint cluster; it is zero when all endpoints belong to a single cluster. However, cluster definition involves a partly subjective choice of cutoff. The threshold used here is relatively conservative for simulated data without noise and may merge two clusters that differ in only one species. We therefore emphasize divergence throughout as a more objective measure of sensitivity to initial conditions and assembly history, which often correlates with but does not exclusively reflect multistability.

For experimental OD trajectories, we also compute

$$\mathrm{CV}_{\mathrm{OD}} = \frac{\overline{\mathrm{Std}(OD_t)}}{\overline{\mathrm{Mean}(OD_t)}}, \tag{34}$$

where we average over late-time points after the early stabilizing phase, practically this means using data from days 5-16.

#### 5.6 Statistical summaries

The species set is the unit of community-level summaries. Pearson correlations and ordinary least-squares fits describe linear associations unless a rank-based analysis is specified. Simulation resampling retains repeated parameter conditions of the same species-set identity together. Analysis-specific uncertainty calculations and matching rules are described below. Single planned tests are reported with nominal two-sided $P$; empirical $P$ values treat species sets as independent and are approximate, because species and pairwise measurements are shared among sets. Where several tests address one question, the procedure follows the question:

- **Is an association general across published systems?** Random-effects meta-analysis of per-system effect sizes (Section 9.4; Fig. 4A, C; Fig. S20). Per-system estimates are shown with 95% confidence intervals. This study is excluded from pooling and tested as a single planned test, because the associations were first identified in its data; pooling only published systems keeps the test of generality independent of the data that suggested it.

- **Which of several tested associations are supported?** Benjamini–Hochberg adjustment within the family: the 26 correlations of the driver screen (Fig. S32; Fig. 4F shows eight of them), and the per-system tests across published systems listed in supplementary statistics panels.

- **Does a method perform better in a particular system?** Holm adjustment across systems, because each per-system verdict is named individually (Fig. S23).

### 6 Sampling interaction matrices consistent with pairwise outcomes (Fig. 3)

Different interaction matrices can produce the same pairwise outcomes but different community outcomes. We used the analytically tractable gLV model without Allee effects to sample compatible interaction matrices and measure how much community composition and divergence remain uncertain when the pairwise outcomes are known. The commonality analysis separating hierarchy from pair–community consistency and diversity is described with Fig. S19.

#### 6.1 Reconstructing compatible interaction matrices

For each of five mean interaction strengths and six generating hierarchy levels, we analyzed 100 species sets. Each set had nine starting conditions per pair and 24 initial mixtures per species set. For pair classification, abundances below $10^{-4}$ were treated as extinct. We first classified pairs as coexisting when both species survived in at least five of the nine starting conditions. Among the remaining pairs, those showing only coexistence or exclusion by the same winner were classified as directional exclusion. All other pairs were classified as bistable.

For coexisting species $i$ and $j$, the interaction coefficients can be determined from their equilibrium abundances by setting the gLV growth equations to zero:

$$A_{ij} = \frac{N_i^* - 1}{N_j^*}, \qquad A_{ji} = \frac{N_j^* - 1}{N_i^*}.$$

Here, $N_i^*$ and $N_j^*$ are the mean equilibrium abundances, obtained by averaging the simulated coexistence outcomes.

Exclusion by species $i$ requires $A_{ij} > -1$ and $A_{ji} < -1$. Bistability requires both coefficients to be below $-1$ and a winner-switch boundary consistent with the tested starting compositions. With equal growth rates and carrying capacities, this boundary is

$$\left(\frac{N_j}{N_i}\right)_{\text{boundary}} = \frac{-A_{ji} - 1}{-A_{ij} - 1},$$

which must lie strictly between $L$ and $U$. Here, $L$ is the largest tested starting ratio $N_j/N_i$ won by species $i$, and $U$ is the smallest won by species $j$.

We drew each unresolved coefficient pair from normal distributions with the generating mean interaction strength and standard deviation 0.5, accepting only values satisfying these constraints. The generating hierarchy was not used in reconstruction.

We generated nine compatible interaction matrices per species set and simulated each from the same 24 initial mixtures, using the model parameters and integration settings specified above. Together with the original system, these gave ten endpoint distributions consistent with the same pairwise evidence. We compared these distributions using the uncertainty measures in Sections 8.2 and 8.3.

#### 6.2 Varying individual interaction coefficients (Fig. 3E)

We varied one unresolved interaction coefficient at a time to measure its effect on community composition (Fig. 3E). This analysis used 600 systems at mean interaction strength $-1.2$. For each system, we used the first compatible reconstruction as the reference matrix. For each unresolved coefficient, we tested nine replacement values satisfying the pairwise constraints in Section 6.1, holding all other coefficients fixed.

Replacement values followed a normal distribution with mean $-1.2$ and standard deviation 0.5, restricted by those exclusion and bistability constraints. For bistable pairs, we varied $A_{ij}$ while holding $A_{ji}$ fixed and kept the winner-switch ratio strictly between $L$ and $U$. The nine replacement values were equally spaced probability quantiles from 0.05 to 0.95 of the restricted distribution. Each perturbed matrix was simulated from the same 24 initial conditions as the reference matrix. Sensitivity was the mean Aitchison OT distance between these nine perturbed endpoint distributions and the reference system's endpoint distribution.

We divided systems into four equally sized groups by measured hierarchy, with 150 systems per group. We averaged sensitivity first across coefficients within each system, then equally across systems. Confidence intervals used 2,000 bootstrap resamples of species-set identities, retaining their systems across generating hierarchy levels and keeping the four group memberships fixed.

#### 6.3 Removing pairwise information among lower-ranked species (Fig. 3G)

We used the same 600 systems as in Fig. 3E. In each system, we ranked species by their mean relative abundance in isolated pairs. For each of the nine compatible matrices (Section 6.1), we kept all interaction coefficients involving the top $k$ species fixed and resampled only the off-diagonal coefficients among the remaining species (Fig. 3G). We drew each replacement independently from a normal distribution with the same mean ($-1.2$) and standard deviation (0.5) used to generate the original systems. Self-interaction coefficients remained fixed, and all eight species remained in the community. We reused the same random draws across values of $k$ so that comparisons reflected which pairwise information was retained.

At each value of $k$, we simulated the reconstructed systems and recalculated uncertainty across the original and nine reconstructed endpoint distributions. Retaining the top two species preserves information for 13 of the 28 pairs and resamples the 15 pairs among the other six species. Retaining seven or eight species preserves every pair. We calculated group means and 95% confidence intervals using the same hierarchy groups and 2,000 species-set bootstrap resamples as in Fig. 3E. Rank-abundance summaries were calculated by normalizing each endpoint, then averaging across starting conditions and systems.

### 7 Predicting community outcomes from pairwise measurements (Fig. 4)

We used pairwise measurements to predict community composition in simulated and experimental systems. From the predicted endpoint distributions, we calculated species presence frequencies and community divergence (Eq. 32). Section 8 describes how we evaluated these predictions.

#### 7.1 Pairwise sampling

We matched experimental pair measurements by glucose medium and retained those in which unidentified colonies or potential contaminants accounted for at most 5% of total CFU. We classified pair endpoints with fewer than 100 total CFU per 5 $\mu$L as mutual extinction in our experiment and used a total abundance threshold of $10^{-4}$ in simulations. In published studies, we matched measurements by species, culture conditions and endpoint definitions.

We counted mutual extinctions in our experiment as measured outcomes and retained them for sampling. We treated zero-total pair cultures in published studies as missing and excluded them from both pair coverage and sampling. We required measurements for at least 80% of the pairs in each species set. All pairs were measured in our experiment. Among the published studies, only Clark et al. had incomplete pair coverage.

For each Top-two or Full-pair prediction, we independently sampled one endpoint per measured pair. A sampled mutual extinction provided no within-pair abundance fraction and therefore no fitting constraint for that draw. We repeated sampling and fitting 24 times per species set to obtain a distribution of predicted compositions.

#### 7.2 Top-two and Full-pair prediction: community fitting

We ranked species by their mean within-pair fraction across sampled observations, breaking exact ties randomly. Top-two prediction fitted pairs involving at least one of the two highest-ranked species; Full-pair prediction fitted all available pairs. Both retained all species. For eight species, Top-two uses at most 13 of 28 pair links in the fit, while all available pairs contribute to ranking.

Let $N_i'$ be the predicted relative abundance of species $i$ in the community (the primed abundances in Fig. 4A, normalized to sum to one), and $r_{ij}$ its observed fraction within a sampled pair $(i, j)$. We fitted the community composition by minimizing

$$\mathcal{L} = \sum_{(i,j)\in E} m_{ij} \left( \frac{N_i'}{m_{ij}} - r_{ij} \right)^2, \qquad m_{ij} = N_i' + N_j', \quad N_i' \geq 0, \quad \sum_i N_i' = 1.$$

Here, $E$ is the set of pairs selected for fitting. We used measured pair fractions, including zero and one. A pair contributes zero when both predicted abundances are zero. Weighting each discrepancy by the pair's combined predicted abundance gives more influence to pairs that contribute more to the community.

When the selected pairs formed disconnected groups of species, we connected those groups with equal-fraction constraints. We added one link from a representative of the first group to a representative of each remaining group. These links set the relative abundances of groups that were otherwise unconstrained by the sampled pairs.

We solved this convex optimization directly over nonnegative abundances that sum to one, using Clarabel. The equivalent pair contribution $[N_i' - r_{ij} m_{ij}]^2 / m_{ij}$ was represented by a second-order cone constraint, allowing zero abundances. We checked feasibility and the objective against the solver's dual bound to an absolute tolerance of $10^{-7}$. The composition floor was applied only when calculating Aitchison distances (Section 8.1).

For our experiment, we converted predicted CFU fractions to sequencing fractions using the species-specific ratios of sequencing-per-OD to CFU-per-OD calibration factors, then renormalized. Simulation and literature predictions remained on the abundance scale of their respective observations. For both composition and divergence we scored predictions against the endpoints selected as described in Section 5.5.

#### 7.3 Top-two with veto

Top-two prediction tended to overestimate the number of species persisting together at a community endpoint (Fig. S24C–D). To reduce this bias, we introduced a veto inspired by the pairwise exclusion rule of Friedman et al. [13].

We first fitted community composition as described in Section 7.2. For each measured pair used in the fit, we flagged a species if its relative abundance was below 1% in the sampled pair but both species reached at least 1% in the predicted community. We removed the flagged species with the lowest predicted community abundance and refitted the remaining species. We repeated this procedure until no species was flagged.

#### 7.4 Published and adapted prediction methods

We evaluated five published predictors on their original datasets using the same species sets as for Top-two and Full-pair prediction (Section 9.3). We also applied three rules across studies.

**Friedman rule.** The Friedman rule [13] predicts species presence. We used the authors' pair classifications for their data. Elsewhere, we classified pairs by median relative abundance, treating a fraction below 1% as exclusion. For each complete pairwise network, we required a unique set of mutually coexisting species that collectively excluded all other species.

**Adapted Ortiz rule.** We adapted the rule of Ortiz et al. [2] by removing any species whose relative abundance fell below 1% against any measured opponent. We averaged pair fractions among the remaining species and normalized them to predict community composition. If no species remained, we assigned equal fractions to all species.

**Adapted Meroz rule.** We extended the weighted geometric mean of Meroz et al. [14] to species sets of different sizes. For each species $j$, we calculated its weight $w_j$ as the geometric mean of its mean pairwise fractions against all measured opponents. For species $i$, let $J_i$ contain its measured opponents with positive weight and let $f_{ij}$ be its mean fraction against $j$. We calculated

$$q_i = \prod_{j \in J_i} f_{ij}^{w_j / \sum_{k \in J_i} w_k}$$

and normalized the $q_i$ to sum to one. A zero fraction against a positive-weight opponent gives $q_i = 0$. We omitted three species sets in which at least one species had no positive-weight opponent. For complete trios this procedure reproduces the published rule.

#### 7.5 Prediction using a graph neural network

We used a graph neural network (GNN) to ask two questions. In simulations, how closely can a model trained on pairwise outcomes approach the composition uncertainty estimated from compatible interaction matrices? In our experiment, how well does the same model predict community composition and divergence compared with Top-two prediction, without further training?

We chose a GNN because it applies the same rules to every species and can accommodate species sets of different sizes. We followed the message-passing framework of Gilmer et al. [15], representing species as nodes and pairwise measurements as directed edges. The network used no species identifiers. The simulations and our experiment used eight species per set. We also applied the trained GNN to published species sets of different sizes (Section 8).

**Pairwise measurements and edge vectors.** Our aim was to predict the distribution of community outcomes across initial mixtures. In our pair experiments, the relationship between the initial mixture and the final composition was often unclear and could be sensitive to measurement noise. We therefore summarized the initial mixtures and the observed outcomes separately, without requiring the network to learn which initial mixture produced each outcome.

For each focal species $i$ and partner $j$, the edge vector $\mathbf{e}_{ij}$ contains 32 learned features summarizing their pair cultures from the perspective of $i$. For each observation, we supplied the two initial relative abundances and the two final relative abundances, always listing $i$ first. We represented mutual extinction by the endpoint $(0, 0)$. Reversing the species order gives the inputs for $\mathbf{e}_{ji}$.

We used separate encoders for initial mixtures and endpoints. Each transformed the two relative abundances of each observation into 32 features, then took the mean and maximum of each feature across observations. A second transformation reduced these 64 values to 32. We concatenated the two summaries and $\ln(1 + n_{ij})$, where $n_{ij}$ is the number of pair observations, and transformed the resulting 65 values into $\mathbf{e}_{ij}$. Throughout this architecture, each transformation was a multilayer perceptron with one hidden layer and a SiLU activation between the two linear layers. The two transformations within each encoder used 32 hidden units each, and all other perceptrons used 64.

**Species representations and message passing.** The node vector $\mathbf{h}_i^{(t)}$ contains 64 learned features describing species $i$ in the context of the other species in the set. We initialized it from the mean of its edge vectors over all partners:

$$\mathbf{h}_i^{(0)} = F_0\left(\frac{1}{S-1}\sum_{j \neq i} \mathbf{e}_{ij}\right),$$

where $S$ is the number of species. Thus, the initial node vector summarizes how species $i$ behaves across its pair cultures. It has no single abundance assigned to it.

In each of three rounds $(t = 0, 1, 2)$, the message from $j$ to $i$ combined the current representations of both species with their pairwise measurements. We updated all species simultaneously:

$$\begin{aligned}
\mathbf{m}_{j \to i}^{(t)} &= M_t\left([\mathbf{h}_i^{(t)}, \mathbf{h}_j^{(t)}, \mathbf{e}_{ij}]\right), \\
\mathbf{h}_i^{(t+1)} &= \mathrm{LayerNorm}\left(\mathbf{h}_i^{(t)} + U_t\left([\mathbf{h}_i^{(t)}, \mathrm{mean}_{j \neq i}\, \mathbf{m}_{j \to i}^{(t)}, \max_{j \neq i} \mathbf{m}_{j \to i}^{(t)}]\right)\right).
\end{aligned}$$

Brackets denote concatenation. Means and maxima are taken separately for each feature. The message function $M_t$ maps 160 inputs to 64 features. The update function $U_t$ maps 192 inputs to a 64-feature adjustment, which we added to the previous node vector before layer normalization. Each round had its own functions, shared across species. Edge vectors remained fixed throughout.

**Predicting community composition.** The network predicted a four-component Gaussian mixture in centered log-ratio (CLR) space:

$$q(\mathbf{z}) = \sum_{k=1}^{4} w_k \mathcal{N}_{\mathrm{CLR}}(\mathbf{z}; \boldsymbol{\mu}_k, \sigma_k^2 I), \qquad p_i = \frac{10^{z_i}}{\sum_j 10^{z_j}}.$$

A shared perceptron mapped each final node vector to four values, one for each component. For each component $k$, we centered these values across species to obtain the mean vector $\boldsymbol{\mu}_k$ in the zero-sum CLR space. A second perceptron took the feature-wise means and maxima of the final node vectors across species and returned eight values. We applied a softmax to the first four to obtain the mixture weights $w_k$ and transformed each remaining value $a_k$ into a scale $\sigma_k = 0.08 + 1.92/(1 + \exp(-a_k))$.

For each prediction, we sampled 24 compositions from this mixture. We smoothly suppressed relative abundances below 0.001, converted experimental predictions to sequencing fractions and renormalized each composition.

**Training and evaluation.** The simulation dataset comprised 3,000 gLV systems without Allee effects, 1,800 with Allee effects and 588 consumer–resource systems. We weighted the three model families equally during training and validation. We divided the systems into five folds, keeping all parameter settings of a species set together. In each round, we used three folds for training, one for validation and one for testing. We pretrained the pair encoders to reconstruct the distributions of initial and final abundance ratios from simulated pairs.

We trained the GNN to minimize the Sinkhorn divergence [16], a debiased entropic OT discrepancy between predicted and observed composition distributions in CLR space, with regularization 0.2. We used AdamW [17] with a learning rate of $3 \times 10^{-4}$, weight decay $10^{-4}$ and batches of 48, for at most 60 epochs. Model selection used family-balanced simulation validation error, favoring simpler training recipes within one standard error of the best. We averaged errors over three separately scored samples of 24 compositions per held-out simulated system and over five separately evaluated fold models per experimental species set. We used no experimental community outcomes for training or model selection.

In gLV simulations without Allee effects, GNN composition error declined with increasing hierarchy, closely tracking the estimated composition uncertainty (Fig. S25). Averaged across interaction strengths as in Fig. 4B, mean error remained 0.26–0.37 Aitchison OT units above the uncertainty estimate in all ten hierarchy bins. Individual systems could have lower errors because uncertainty measures the average distance between compatible systems (Section 8.2). In our experiment, the GNN had higher mean composition error than Top-two prediction (1.80 versus 1.57) but lower mean absolute error in divergence (0.49 versus 0.64).

#### 7.6 Controls and null models

**Average pair strength.** For each species, we averaged its relative abundance first across endpoints for each measured opponent and then equally across opponents. We normalized these averages across species to obtain a single predicted composition. For our experiment, we converted the prediction to sequencing fractions as in Section 7.2.

**Shuffled Top-two.** We randomly permuted species labels, applying the same permutation to all predicted endpoints of a species set. We averaged scores over ten distinct permutations, or all six permutations for trios. This shuffle preserves divergence.

**Shuffled GNN.** Within each species set, we randomly permuted the pairwise inputs, keeping all observations of a pair together and randomizing the order of the two species. We used the same shuffle for all five fold models.

**Sampling reference.** For species sets with at least four observed endpoints, we randomly divided the endpoints into two equally sized groups, omitting one random endpoint when the count was odd. We compared the groups using the same metrics as for predictions and averaged the scores over 100 splits.

### 8 Quantifying uncertainty and prediction error (Figs. 3–4)

We quantified uncertainty by comparing the outcomes of compatible systems (Section 6) and prediction error by comparing predicted and observed outcomes (Section 7).

For our experiment and ten published systems, we reported two metrics each for composition, divergence and species presence (Fig. S24). For each method and metric, we averaged scores over repeated evaluations within each species set, then across eligible species sets with predictions.

#### 8.1 Distance between community compositions

We represented community outcomes as distributions across initial mixtures or replicates and quantified the difference between two endpoint distributions using optimal transport (OT). This score measures the minimum average distance needed to transform one distribution into the other. For distributions $P = \{\mathbf{p}_a\}_{a=1}^{n}$ and $Q = \{\mathbf{q}_b\}_{b=1}^{m}$, we calculated

$$D_{\mathrm{OT}}(P, Q) = \min_{\pi_{ab} \geq 0} \sum_{a=1}^{n} \sum_{b=1}^{m} \pi_{ab}\, d(\mathbf{p}_a, \mathbf{q}_b), \qquad \sum_{b} \pi_{ab} = \frac{1}{n}, \quad \sum_{a} \pi_{ab} = \frac{1}{m}. \tag{35}$$

Here, $\mathbf{p}_a$ and $\mathbf{q}_b$ are endpoint compositions in $P$ and $Q$, respectively; $d$ is the distance or dissimilarity between them, and $\pi_{ab}$ is the weight assigned to matching endpoint $a$ with endpoint $b$. Each endpoint receives equal weight within its distribution. The constraints ensure that all of this weight is matched, without discarding or duplicating it. When each distribution contains only one distinct composition, whether sampled once or repeatedly, OT reduces to the distance $d$ between the two compositions.

**Aitchison OT.** For each endpoint composition, we replaced relative abundances below 0.001 with 0.001 and calculated Aitchison distances as defined in Eq. (31). For the Friedman colony-fraction data, we used a floor of 0.01 to account for the coarser detection limit.

**Bray–Curtis OT.** We also calculated OT using Bray–Curtis dissimilarity in place of Aitchison distance:

$$d_{\mathrm{BC}}(\mathbf{p}, \mathbf{q}) = \frac{1}{2} \sum_{i=1}^{S} |p_i - q_i|. \tag{36}$$

Here, $\mathbf{p}$ and $\mathbf{q}$ contain the relative abundances of the same $S$ species. We used normalized fractions without applying a floor. Bray–Curtis measures differences in abundance fractions, giving an alternative to the log-ratio differences measured by Aitchison distance.

**Nearest-neighbor distance.** For the supplementary score comparisons, we matched each endpoint to its closest endpoint in the other distribution and averaged the distances in both directions:

$$E_{\mathrm{NN}} = \frac{1}{2} \left( \frac{1}{n} \sum_{a} \min_{b} d_{ab} + \frac{1}{m} \sum_{b} \min_{a} d_{ab} \right), \qquad d_{ab} = d_A(\mathbf{p}_a, \mathbf{q}_b). \tag{37}$$

An endpoint can be the closest match for several endpoints in the other set. This score therefore emphasizes whether similar outcomes occur in both distributions, with less emphasis on their frequencies. Each directional average is reported separately where indicated.

#### 8.2 Composition uncertainty and prediction error

*Composition uncertainty* measures uncertainty in community composition given pair outcomes. For the ten compatible systems constructed in Section 6.1, we calculated the mean OT distance over all 45 pairs:

$$U_C = \frac{1}{45} \sum_{a<b} D_{\mathrm{OT}}(P_a, P_b),$$

where $P_a$ is the community endpoint distribution of compatible system $a$.

*Idealized prediction error* treats each compatible reconstruction as a prediction of the original system. We calculated it as the mean OT distance between the original system's composition distribution and those of its nine reconstructions. This error was strongly correlated with composition uncertainty (Fig. S17). When the same pairwise evidence permits different community outcomes, a prediction based only on that evidence cannot correctly identify the outcome of every compatible system.

*Practical prediction error* was the OT distance between the observed and predicted composition distributions for each method, including the Top-two and Full-pair methods applied to experimental data (Section 7.2). We used Aitchison OT for the main analysis and also calculated Bray–Curtis OT for the six-metric comparison (Fig. S24A–B).

**Aitchison OT with species-number adjustment.** To examine the relationship between hierarchy and prediction error within species sets of comparable size, we subtracted the mean for each input species number from both quantities:

$$E_c^* = E_c - \overline{E}_{S_c}, \qquad H_c^* = H_c - \overline{H}_{S_c}, \qquad r_{\text{adj}} = \text{cor}(H^*, E^*). \tag{38}$$

For species set $c$, $E_c$ is its Aitchison OT error, $H_c$ its measured hierarchy and $S_c$ its input species number. The barred quantities are means across species sets with that species number. We then correlated the resulting within-group deviations. With $N$ species sets and $K$ species-number groups, two-sided correlation tests used $N - K - 1$ degrees of freedom. Approximate 95% confidence intervals used the Fisher transformation with standard error $1/\sqrt{N - K - 2}$ when defined.

#### 8.3 Divergence and multistability uncertainty and prediction error

*Divergence uncertainty* measures uncertainty in community divergence given pair outcomes. We calculated the mean absolute difference in divergence across pairs of compatible systems, and evaluated *multistability uncertainty* in the same way. For $K$ systems with scores $X_a$, this is the mean absolute difference

$$U_X = \frac{1}{\binom{K}{2}} \sum_{a<b} |X_a - X_b|, \qquad X \in \{D, M\}.$$

Here, $D$ is divergence and $M$ is multistability, as defined in Section 5.5. The divergence uncertainty analysis used ten systems: the original system and nine compatible reconstructions (Section 6.1).

For composition and divergence, we averaged uncertainty across the 100 species sets in each parameter combination. The 95% confidence intervals were the 2.5th and 97.5th percentiles of means from 2,000 bootstrap resamples. Each resample selected species-set identities and retained their corresponding systems across all parameter combinations.

**Prediction error.** We measured divergence prediction error by the absolute difference between predicted divergence $\widehat{D}_c$ and observed divergence $D_c$. Across $N$ species sets, the mean absolute error (MAE) was

$$e_{D,c} = |\widehat{D}_c - D_c|, \qquad \text{MAE}_D = \frac{1}{N} \sum_{c=1}^{N} e_{D,c}. \tag{39}$$

For Fig. S24E–F, we also calculated signed bias as the mean of $\widehat{D}_c - D_c$ across species sets. We included species sets common to the composition benchmark and Fig. 4D. A single predicted composition gives zero divergence.

We calculated multistability error in the same way as divergence MAE, replacing $D$ with the multistability score $M$. MAE expresses prediction error in the original metric units. We used it because many species sets have divergence close to zero: correlations can then depend strongly on a few high-divergence species sets and become undefined if all values are equal. Correlation also measures association rather than how closely predictions match observations.

Where shown, we calculated predictive $R^2$ as

$$R^2_{\text{pred}} = 1 - \frac{\sum_c (\widehat{D}_c - D_c)^2}{\sum_c (D_c - \overline{D})^2}, \tag{40}$$

where $\overline{D}$ is the mean observed divergence. Negative values mean that the predictions have greater squared error than predicting this mean for every species set. The score is undefined when observed divergence has zero variance. Panels labeled “residual MAE” report the mean absolute difference between each plotted value and its fitted value, summarizing the scatter around the regression line.

#### 8.4 Species presence prediction error

For each species, we calculated the fraction of endpoints at which its relative abundance reached at least 1%. We subtracted the observed frequency from the predicted frequency. Averaging the absolute differences across species gave the mean absolute error (MAE), and averaging the signed differences gave the bias (Fig. S24C–D).

#### 8.5 Relative performance of prediction methods

We compared Top-two with its shuffled control and with Full-pair on matched species sets (Fig. 4A). We defined the advantage of Top-two for composition prediction as the reduction in mean Aitchison OT error relative to each comparator, expressed as a percentage of the mean shuffled Top-two error,

$$A_s = 100 \, \frac{\overline{E}_{s,\text{comp}} - \overline{E}_{s,\text{Top-two}}}{\overline{E}_{s,\text{shuffled}}}, \tag{41}$$

where $\overline{E}_{s,m}$ is the mean Aitchison OT error of method $m$ across the matched species sets of system $s$. Positive values favour Top-two. We excluded trios from the Full-pair comparison because Top-two retains every pair in a trio.

We used two-sided paired Wilcoxon signed-rank tests within each system. For each comparison, we applied the Benjamini–Hochberg correction across the ten published systems and reported the unadjusted $P$ value for our experiment (Fig. S23B). We pooled $A_s$ across published systems as described in Section 9.4.

### 9 Literature reanalysis

#### 9.1 Study inclusion and data preparation

We reanalyzed studies with measured partial or complete pairwise networks. Hierarchy analyses included quantitative coculture outcomes and explicitly identified inhibition or growth-response proxies. Composition prediction required community endpoints with matching strain identities and compatible pairwise culture conditions. Study-specific subsets, exclusions and data sources are summarized in Supplementary Table 4.

For published studies, we counted each inoculated species set of at least three strains separately for each experimental condition. We grouped all initial mixtures and replicate cultures of that set under the same condition. For divergence analyses, we generally required multiple starting compositions or histories for the same species set under the same final conditions. For Gould/Jones, we also evaluated variation among individual hosts receiving the same inoculum. Convergence was an eligible outcome. Endpoint dispersion alone does not establish multistability, as communities may still be converging at the time of measurement. Where planned culture and starting-design counts were known, primary endpoint-distribution analyses required at least 50% recovery of each; unknown denominators were not assumed complete.

We used numerical source data where available and identified categorical extraction or graphical digitization explicitly. Missing observations remained missing. Following the preprocessing in the code of Ortiz et al. [2], we treated blank species counts in otherwise recorded replicates as zero and wholly blank replicates as missing. Quantitative pair endpoints were normalized within each pair before averaging signed abundance contrasts. Joint extinction has no defined contrast and was omitted. Coculture ties and neutral growth responses were retained as zero. For inhibition assays, reciprocal non-inhibition was omitted and reciprocal inhibition retained as a tie; these assays provide proxies, not inferred coculture fractions.

#### 9.2 Hierarchy survey

Networks required at least four strains and one complete usable triple; no minimum pair-coverage fraction was imposed. Strain rosters were preserved, including strains with missing links. Measured hierarchy was averaged across complete triples as defined in Section 5.4.1. The empirical hierarchy survey (Fig. 3B) comprised 79 literature networks and two 16-strain networks from our experiment. For nested designs, the figure represents the enclosing species network in each condition rather than its overlapping subsets; in our experiment, this is the full 16-strain network per glucose medium. Available assay coverage and usable-margin coverage were distinguished.

Each network was compared with 1,999 permutations of its observed margins among usable links, with independently randomized orientations. We report central 90% null intervals and upper-tail, plus-one-corrected probabilities, using an unadjusted significance threshold of 0.05. Constant null distributions received no significance call.

#### 9.3 Pair-based prediction methods and matched comparison

We compared our Top-two predictor with five published predictors that use monoculture and/or pairwise measurements to predict multispecies composition (Fig. S23). Each published predictor was evaluated on its original dataset using the same species sets as the Top-two and Full-pair predictors. The methods differ in their inputs and in how they translate pairwise observations into community abundances. The comparison uses the pair-based versions described below, rather than models additionally trained on measured multispecies outcomes.

**Venturelli et al. (2018): dynamical prediction.** Venturelli et al. [18] fitted generalized Lotka–Volterra models to monoculture and pairwise time series. Species growth depends on intrinsic growth rates and abundance-dependent effects of other species. The fitted model is then simulated with the community's initial conditions and experimental dilution schedule to predict its dynamics. We used the authors' T3 parameters, trained on monocultures, equal-start pairs and pairs started at 5:95 and 95:5 ratios; T4, which adds full-community time series, was not used. We simulated each community from its measured starting fractions at a total $OD_{600}$ of 0.01 per strain, with 1:20 dilutions at 24 and 48 h, and compared the prediction with the final 71.4-h sample.

**Clark et al. (2021): Bayesian dynamical prediction.** Clark et al. [19] used a generalized Lotka–Volterra model with Bayesian parameter inference to predict community abundances. To train their initial model (M1), the authors first fitted growth and self-interaction parameters to monoculture time series. They then updated the model using absolute abundances measured at 48 h in pairs containing at least one butyrate producer. They used phylogenetic relatedness to impute interaction coefficients for species never cultured together. We evaluated M1's community composition predictions by normalizing the deposited posterior median abundances to sum to one.

**Meroz et al. (2021): weighted geometric averaging.** Meroz et al. [14] predicted trio composition directly from pairwise endpoint fractions. For each species, its fractions against the other two species are combined by a weighted geometric mean. Each partner's weight is the geometric mean of that partner's own fractions in its two pairwise competitions, so partners that perform well across pairs receive greater weight. The three resulting values are normalized to sum to one. We reconstructed this rule using the authors' prediction functions.

**Ortiz et al. (2021): exclusion rules and arithmetic averaging.** Ortiz et al. [2] used pairwise endpoint fractions to identify survivors and predict community composition. For trios, a species was excluded if its fraction fell below 0.01 against either partner. The remaining species were assigned the mean of their fractions against the other survivors, then normalized; a single survivor took the whole community, and no survivors gave equal fractions. For sets of four or eight species, we used the released iterative rule: starting with all species, survival was reassessed against the current survivors using a 0.02 threshold until the survivor set stopped changing. Fractions were then averaged among survivors and normalized.

Predictions were averaged over bootstrap resamples of pair replicates: 100,000 for trios and 2,000 for larger species sets. We followed the source trio preprocessing for AU37; larger species sets used curated pair measurements from the same host genotype as the target community. The comparison included 20 AU37 trios, two SS104 quartets and one set of eight species in each host genotype. Bootstrap means were scored as single predicted compositions.

**Ishizawa et al. (2024): coupled endpoint-abundance equations.** Ishizawa et al. [20] defined the effect of species $j$ on species $i$ as the change in $\log_{10}$ absolute abundance of $i$ from monoculture to the pair, divided by the $\log_{10}$ abundance of $j$ in that pair. In their pairwise predictor (Eq. 4, here called M1), each species' log abundance in a community equals its log abundance in a pair plus the pair coefficients of the remaining species multiplied by their predicted log abundances, averaged over the choice of pair. The resulting linear equations are solved jointly for endpoint abundances, without integrating a growth trajectory. We used M1 because the alternative predictor (here called M2) additionally requires measurements from three-species communities. We normalized the deposited M1 predictions to obtain relative abundances.

**Top-two and Full-pair predictions.** We used the abundance-weighted fitting procedure described in Section 7.2, generating 24 predicted compositions per species set. Measured pair fractions, including zeros and ones, were used directly; composition floors were applied only for Aitchison scoring. Top-two retains measured pair constraints involving either of the two highest-ranked species; Full-pair uses all available constraints. Study-specific pair selection and endpoint matching follow Supplementary Table 4.

**Extension to more species and missing pairs.** We applied the trio rule implemented by Meroz et al. to their original dataset. The cross-study extension is described separately in Section 7.4. For Ortiz et al., we used the published trio rule for three species and the iterative rule for larger species sets. The Ishizawa method, both gLV models, Top-two and Full-pair can accommodate species sets of different sizes. The Meroz, Ortiz and Ishizawa rules require every pair in the species set; we applied them only to species sets with complete pairwise measurements. gLV models require every interaction coefficient: Venturelli et al. measured all 66 pairs, whereas Clark et al. imputed unmeasured coefficients from phylogenetic relatedness. Top-two and Full-pair use whichever pairs are available, linking disconnected species groups by equal-fraction constraints; they were therefore also applied to the incomplete Clark network (species sets with at least 80% pair coverage).

**Common scoring and interpretation.** We compared 259 matched species sets: Clark, 102; Meroz, 23; Ishizawa, 99; Venturelli, 11; and Ortiz, 24. Each method was scored against the same observed endpoints using Aitchison and Bray–Curtis OT, as defined in Sections 8.1 and 8.2. Published central predictions were treated as single compositions; posterior or bootstrap uncertainty was not treated as biological endpoint variability. Common scoring harmonizes evaluation, but training inputs and point-versus-distribution predictions differ among methods.

#### 9.4 Pooling across published systems

We used random-effects meta-analysis to estimate the mean effect across published systems. We excluded our own experiment because its data first suggested the associations examined here.

For each analysis, we fitted an intercept-only model [21],

$$y_s = \mu + u_s + \varepsilon_s, \qquad u_s \sim \mathcal{N}(0, \tau^2), \qquad \varepsilon_s \sim \mathcal{N}(0, v_s). \tag{42}$$

Here $y_s$ is the observed effect in system $s$, $\mu$ is the mean underlying effect across systems and $u_s$ is the deviation of that system's true effect from the mean. The sampling variance $v_s$ describes how much the estimate would vary across repeated samples of species sets from the same system. We assumed independent system effects and sampling errors. For each candidate between-system variance $\tau^2$, we calculated a weighted mean and selected the variance that maximized the restricted likelihood. The fitted mean was

$$\hat{\mu} = \frac{\sum_s w_s y_s}{\sum_s w_s}, \qquad w_s = \frac{1}{v_s + \hat{\tau}^2}. \tag{43}$$

More precise estimates receive greater weight, and the weights become more similar as between-system heterogeneity increases.

For Fig. 4C, we calculated Pearson's correlation $r_s$ between interaction hierarchy and Top-two prediction error across species sets within each published system $s$. For correlations, we used Fisher's transformation $y_s = \operatorname{atanh}(r_s)$ to stabilize the variance of Pearson's $r_s$ and make its sampling distribution approximately normal. For $n_s$ species sets, the approximate sampling variance was $v_s = 1/(n_s - 3)$. This applies to hierarchy versus Top-two prediction error under Aitchison and Bray–Curtis optimal transport (Fig. 4C; Fig. S26 and Fig. S27), to hierarchy versus pair–community consistency $C$ and discrepancy $\Delta_{\mathrm{PC}}$ (Fig. S20), and to the divergence analyses (Fig. S28 and Fig. S29). We repeated the hierarchy–error analysis for Full-pair and the adapted Ortiz and Meroz predictors using the species sets with predictions from each method. For the species-number-adjusted correlation (Fig. S27), hierarchy and error were centred within each input-species-number group before correlation, and the sampling variance was $v_s = 1/(n_s - K_s - 2)$, where $K_s$ is the number of species-number groups in system $s$. Pooling required a finite transformed correlation and a positive variance denominator ($n_s > 3$ for ordinary correlations and $n_s > K_s + 2$ for adjusted correlations).

For Top-two's advantage (Section 8.5), each system contributed $y_s = A_s$ with the delta-method variance of a ratio of means,

$$v_s = \frac{100^2}{n_s \, \overline{S}_s^{\,2}} \, \widehat{\mathrm{Var}}\left( \Delta_c - \frac{A_s}{100} S_c \right), \tag{44}$$

where $\Delta_c$ is the paired difference in error for species set $c$, $S_c$ its shuffled-Top-two error and $\overline{S}_s$ their mean. For $k$ published systems, we used the modified Hartung–Knapp standard error

$$\mathrm{SE}(\hat{\mu}) = \sqrt{\frac{\max(1, q)}{\sum_s w_s}}, \qquad q = \frac{\sum_s w_s (y_s - \hat{\mu})^2}{k - 1}. \tag{45}$$

The lower bound of one prevents the residual adjustment from reducing the model-based standard error. We used a $t$ distribution with $k - 1$ degrees of freedom to construct 95% confidence intervals and, where indicated, to test $H_0\colon \mu = 0$ using the two-sided statistic $\hat{\mu}/\mathrm{SE}(\hat{\mu})$. For correlations, we back-transformed the fitted mean and interval limits with tanh. For the advantage, systems without an applicable comparison (identical predictions) or with a single eligible species set were not pooled.

Per-system correlations are shown with 95% Fisher-transformed confidence intervals; tests for published systems in the main figure summarize the pooled effects. Pooled $P$ values are reported for prediction advantage, hierarchy–prediction error and pair–community consistency. Only four published systems yielded estimable correlations for divergence, and definitions of divergence varied among studies. For hierarchy versus divergence (Fig. S28), we report an exploratory pooled estimate without a test. For predicted divergence and top-down control versus observed divergence (Fig. S29), we report only within-system correlations and their confidence intervals. Method comparisons and their multiple-testing correction are described in Section 8.5.

#### 9.5 Study characteristics and analysis inclusion

Supplementary Table 4: Published systems, experimental coverage and inclusion in the reanalysis. Inclusion counts refer to analyzed networks or species sets, not replicate cultures; matched method comparisons can use smaller subsets. DOI links identify each source paper.

| Study | System and culture conditions | Pairwise experiments | Community experiments | Data availability | Included for hierarchy | Included for divergence | Included for composition | Data exclusions and scope notes |
|---|---|---|---|---|---|---|---|---|
| Lopes, Amor & Gore 2024 [22] | Six respiratory-associated strains; 10% BHI ± glutamate, 30°C; five daily 1:100 transfers. | 6/15 pairs among four strains; two starts, three replicates; selective CFU. | One six-strain set in two media; six shared biased starts, six replicates. | Numerical source tables, Figs. 2/5d (pairs), 1/5 (communities); abundance percentages. | Yes; 2 networks. | Yes; 2. | Projection only; see note. | Four-strain projection: both omitted species have zero recorded endpoints. Used for divergence prediction, not the main composition-error cohort; transient endpoints possible. |
| Wright, Gupta & Vetsigian 2021 [23] | Five actinobacteria; starch/amino-acid agar, 28°C; three 12-day cycles, 1:50 transfer. | 9/10 pairs; 5 or 14 starts, two replicates; spore CFU. | Seven trios and one quartet; 16–19 starts, two replicates; cycle-3 CFU. | Source CSVs: input and yield CFU estimates. | No. | Yes; 7. | Yes; 7. | Pair selection focused on bistability. Network excluded from the hierarchy survey. Trio 2/15/17 excluded from predictions: 14/38 endpoints recovered. |
| Wright & Vetsigian 2016 [24] | 18 actinobacteria; agar-coated tubes, 28°C; three 12-day cycles, 1:50 transfer. | 146/153 classified pairs; reciprocal rare-invader starts; endpoint rpoB sequencing. | None; triplets inferred from pairs. | Categorical outcomes extracted from Fig. 2 colors. | Yes; 1 network. | No. | No. | Available-replicate consensus; exclusion ±1, coexistence/bistability 0; unknown links missing. Quantitative fractions unavailable. |
| Lax & Gore 2023 [25] | Five wine yeasts; grape juice, six ethanol levels (0–5%), 25°C; seven daily 1:10 transfers. | 10/10 pairs per condition; two contrasting starts; colony fractions. | One five-species set at six ethanol levels; seven starts, two wells per condition. | Deposited Comp6 pair and Comp6/6B community fractions. | Yes; 6 networks. | Yes; 6. | Yes; 6. | Conditions kept separate; other experimental cohorts excluded. Exact rare-start fractions and shared juice lots unresolved; day-7 endpoints need not be equilibria. |

Continued on next page

Supplementary Table 4 (continued)

| Study | System and culture conditions | Pairwise experiments | Community experiments | Data availability | Included for hierarchy | Included for divergence | Included for composition | Data exclusions and scope notes |
|---|---|---|---|---|---|---|---|---|
| Ishizawa et al. 2024 [20] | Seven duckweed bacteria on Lemna minor; Hoagland medium, 28°C; ten days, frond transfer on day 5. | 21/21 pairs; equal-OD start, six flasks; CFU/mg plant. | 99 species sets (3–7 strains), 506 flasks; seven-strain set also has seven biased starts, three flasks each. | Source tables: CFU/mg plant, averaged technical counts. | Yes; 1 network. | Yes; 1. | Yes; 99. | Divergence uses the seven-strain multiple-start experiment; convergence remains an eligible outcome. Pair CFU vectors normalized before averaging. |
| Chang et al. 2023 [26] | Soil/plant enrichment isolates; M9 + 0.2% glucose, 30°C; 48-h transfers, 1:125. | 144/159 retained pairs across 12 networks; three starts; eight cycles, automated colony counts. | 12 enrichment references, 5–13 endpoint ESVs; transfer-12 sequencing. | Source archive: 432 pair endpoints and community ESV fractions. | Yes; 9 networks. | No. | No. | Three three-strain networks excluded by the four-strain survey minimum. We could not establish strain-level matches for prediction because multiple isolates could share an ESV and the inoculated species sets were unknown. Pair assays focused on strains already coexisting in enrichments. Missing links were not imputed. |
| Higgins et al. 2017 [27] (preprint) | 20 soil-grain isolates; diluted nutrient broth, 25°C; daily 1:100 transfer, 5–7 cycles. | 187/190 resolved pairs; two biased starts; colony-count categories. | One set of 20 strains; one equal-OD start, three cultures. | Pair categories extracted from Fig. 2d; community fractions digitized from Fig. 5c. | Yes; 1 network. | No. | No. | Quantitative pair fractions unavailable; supplementary duplicate panels not pooled. Wins ±1, coexistence/bistability 0; unresolved links missing. |
| Buyanbadrakh et al. 2026 — coculture [28] | Six gut strains; GAM ± 1 mM guanine, anaerobic, 37°C; 48-h batch culture. | 9/15 pairs per medium; equal-OD start, two replicates; qPCR-scaled OD. | Four trios in two media; one start, two 48-h endpoints per target. | Source tables: qPCR copy estimates and species OD estimates. | No. | No. | Yes; 8. | Pair selection focused on acid-producing strains. Network excluded from the hierarchy survey. Each trio has complete internal pairs; media separate; no alternative starts. |

Continued on next page

Supplementary Table 4 (continued)

| Study | System and culture conditions | Pairwise experiments | Community experiments | Data availability | Included for hierarchy | Included for divergence | Included for composition | Data exclusions and scope notes |
|---|---|---|---|---|---|---|---|---|
| Buyanbadrakh et al. 2026 — spent medium [28] | 34 reciprocal gut strains; GAM spent medium ± nutrient replenishment, anaerobic, 37°C. | 561/561 reciprocal pairs; donor–recipient OD-curve AUC relative to fresh medium. | None under the spent-medium assay. | Source tables: AUC and $\log_2$ growth effects. | Yes; 2 proxy networks. | No. | No. | Not coculture fractions. Average directional repeats; classify $\log_2$ effects at ±0.5, then take the sign of the reciprocal category difference. Self/donor-only links excluded; ties retained. |
| Venturelli et al. 2018 [18] | 12 human-gut bacteria; Anaerobic Basal Broth, 37°C; daily 1:20 transfer, about 72 h. | 66/66 pairs; equal-OD start; 16S mean fractions. Biased starts measured for 15 pairs. | Full twelve-strain and 12 leave-one-out species sets; one start, six cultures each. | Deposited mean fractions; selected pair samples G/6 and H/7. | Yes; 1 network. | No. | Yes; 11. | CH omission excluded because reported values matched the CA omission. BU omission excluded due to author-reported contamination. Hierarchy uses equal-start pair means; extra biased starts not pooled. Community means do not resolve endpoint variability. |
| Weiss et al. 2022 [29] | 12 OMM gut bacteria; AF medium, 37°C anaerobic; daily 1:100 transfer. | 66/66 pairs, three experiments; equal-OD start; 72-h qPCR. | Two species sets in seven medium labels; 105 endpoint wells; ten-day qPCR. | Source tables: corrected qPCR copy estimates. | Yes; 1 network. | No. | No. | 65/66 usable pair links. Pair and community assays were incompatible for prediction. |
| Clark et al. 2021 [19] | 25 selected gut strains (26 screened); DM38, 37°C anaerobic; 48-h batch culture. | 110/300 screened pairs; 109 accepted; equal-OD start; 16S and OD. | 443 species sets (3–25 strains), 1,049 sample records; one equal-OD start. | Author numerical dataset: processed 16S fractions and QC annotations. | Yes; 1 network. | No. | Yes; 102. | 102 targets have at least 80% pair coverage (63 complete). Author contamination/HB exclusions applied; missing links retained. Survey preserves the 26-strain roster (109/325 links); producer-centered sampling. |

Continued on next page

Supplementary Table 4 (continued)

| Study | System and culture conditions | Pairwise experiments | Community experiments | Data availability | Included for hierarchy | Included for divergence | Included for composition | Data exclusions and scope notes |
| --- | --- | --- | --- | --- | --- | --- | --- | --- |
| Maynard et al. 2017 [30] | 37 wood-decay fungal isolates; malt-extract agar, 22°C; up to eight weeks. | 615/631 interspecific pairs; standardized opposing growth fronts; takeover or deadlock. | None; multispecies communities are model outputs. | Source CSV: win, loss and deadlock categories. | Yes; 1 network. | No. | No. | Conspecific pairs not assayed; 16 interspecific pairs missing. Wins $\pm 1$, deadlock 0; deadlock does not imply equal abundances. Original isolate IDs retained. |
| Friedman, Higgins & Gore 2017 [13] | Eight soil bacteria; M9 + galacturonate/serine, 25°C; five 48-h cycles, 1:1,500. | 28/28 pairs; two biased starts, two planned replicates; colony fractions and OD. | 56 trios, eight seven-strain and one eight-strain set; multiple biased starts; 366 retained endpoints. | Author numerical tables: species OD and derived fractions. | Yes; 1 network. | Yes; 65. | Yes; 65 (63 matched). | Missing and all-zero endpoints excluded. We counted 54 repeated endpoint records with identical abundance values only once. Cycle 5 used, with 12 cycle-4 pair fallbacks. The matched comparison of Top-two with its shuffled control uses 63 species sets. The original rule predicts survival only. We evaluated it for presence frequency (Fig. S24C–D). |
| Ortiz et al. 2021 [2] | C. elegans AU37/SS104 with 15 bacterial strains; S medium + AXN, 25°C; four days, daily feeding. | 77/105 pairs per host (CFU/worm) and 55/55 pairs among 11 strains in liquid medium. | 24 measured species-set/host targets, including trios, quartets and eight-strain sets; one feeding design. | Source colony counts, dilutions and CFU/worm estimates. | Yes; 3 networks. | No. | Yes; 24. | Host genotypes separate. Host-free pairs used only for hierarchy, averaging six oriented fractions per pair at transfer 7. Incomplete/negative pair vectors rejected; blank species counts are zero and wholly blank replicates missing, following the authors' code; technical digests weighted by worm counts. No alternative starts. |

Continued on next page

Supplementary Table 4 (continued)

| Study | System and culture conditions | Pairwise experiments | Community experiments | Data availability | Included for hierarchy | Included for divergence | Included for composition | Data exclusions and scope notes |
|---|---|---|---|---|---|---|---|---|
| Schlatter et al. 2019 [31] | 52 prairie-soil isolates in pools of 18/17/17; starch-casein agar overlay assay. | 153/153, 136/136 and 136/136 pairs; killed-producer overlay; inhibition zones $> 2$ mm. | None; pools denote isolate origins. | Source S2 spreadsheet: binary inhibition matrices. | Yes; 3 proxy networks. | No. | No. | Soil pools separate. Reciprocal non-inhibition omitted; reciprocal inhibition is a tie. Usable links: 66, 77 and 72; no abundance inference. |
| Helfrich et al. 2018 [32] | 224 Arabidopsis leaf isolates; live-producer lawn assay; R2A + 0.5% methanol, room temperature, 2–3 days. | 24,976 reciprocal pairs in main screen; 1–2 replicates. Ten-strain subsets in six media also assayed. | None. | Source S1/S4/S24: categorical inhibition records. | Yes; 1 proxy network. | No. | No. | Unlisted S1 directions treated as non-inhibitory; weak/strong calls combined. Double non-inhibition omitted (708 usable links). Six follow-up networks lack complete usable triples and are excluded. |
| Kehe et al. 2021 [33] | 20 bacterial strains; M9, approximately 2-nL kChip droplets, 72 h; 40 carbon conditions. | 190 pairs per condition; 7,108 reciprocal pair–condition records; 1:1 start; GFP yield effects. | None. | Source numerical file: 15,200 directional growth effects plus self summaries. | Yes; 40 proxy networks. | No. | No. | Reciprocal finite effects required; missing values not imputed. Directional $\log_2$ effects classified at $\pm 0.5$, then reciprocal category contrast; ties retained. No significance call for the constant water-control null. |
| Ratzke, Barrere & Gore 2020 [7] | Eight bacterial strains; yeast-extract/soytone base with glucose/urea and buffer treatments; daily 1:10 transfer. | 26–28 pairs per condition across three conditions; day-5 CFU/mL, $30^\circ$C; one start. | Environmental enrichments at $25^\circ$C; unknown species rosters and no matched designed starts. | Source spreadsheets: pair CFU/mL, bulk OD/pH; raw community reads. | Yes; 3 networks. | No. | No. | Community enrichments do not match pair strains. Joint-zero and incomplete pairs excluded from hierarchy; usable links 24/17/28 across conditions. |

Continued on next page

Supplementary Table 4 (continued)

| Study | System and culture conditions | Pairwise experiments | Community experiments | Data availability | Included for hierarchy | Included for divergence | Included for composition | Data exclusions and scope notes |
|---|---|---|---|---|---|---|---|---|
| Meroz et al. 2021 [14] | 16 bacterial strains; three-carbon M9, 28°C; 48-h, 1:1,500 transfers. | 51/120 pairs started, 44 retained; one equal-OD start; colony counts. | 51 trios started; one start; 23 have complete pair coverage at transfer 7. | Source colony counts and processed fractions. | No. | No. | Yes; 23. | Pair selection emphasized coexistence. Network excluded from the hierarchy survey. Predictions use transfer 7, with contamination QC; evolved transfer-38 and re-isolate endpoints excluded. |
| Gould et al. 2018 [34]; Jones et al. 2022 [35] | Five fly-gut bacteria in adult Drosophila; glucose/yeast food, 25°C; ten days ± five germ-free-food days. | 10/10 pairs, 48 flies each; one inoculation design; selective CFU. | 16 species sets (10 trios, five quartets, one quintet); 48 flies each; 764 positive-total endpoints. | Source CSVs: calibrated CFU/fly estimates. | Yes; 1 network. | Yes; 16, host dispersion. | Yes; 16. | One shared Gould/Jones dataset. Published sex/feeding-regime pool retained; individual labels unavailable. Divergence measures between-host dispersion, not response to varied starts; four zero-total samples omitted. |
| Russel et al. 2017 [36] | 67 environmental bacteria; TSA producer-well/target-lawn assay, 24°C, three days. | 2,211/2,211 reciprocal pairs; one screen; clearing presence/absence. | None. | Author CSVs: 148 positive and 4,274 negative directional inhibition calls. | Yes; 1 proxy network. | No. | No. | Double non-inhibition omitted; reciprocal inhibition retained as a tie (147 usable links). Self assays excluded; original strain IDs retained. |

### 10 Causal Inference

#### 10.1 Overview

We used conditional graphical analysis to examine how ecological properties measured at the single-species, pairwise, interaction-network, and community levels relate after accounting for other variables in a prespecified graph [37]. We used the graphical causal model framework in DoWhy [38, 39]. It was applied separately to the gLV simulations without Allee effects, those with Allee effects, and the 48 experimental species sets.

We selected one quantity for each ecological role represented in the graph: Allee-effect prevalence $F_{\text{Allee}}$ where applicable, pair-bistability fraction $B_{\text{pair}}$, Top-down control $T$, community divergence $D$, and multistability $M$. Sections 5.2, 5.3, 5.4.4 and 5.5 define these quantities. For experimental causal inference, we used the strict pair-bistability fraction $B_{\text{pair}}^{\text{strict}}$, which counts only clearly multistable pairs; the permissive fraction $B_{\text{pair}}^{\text{permissive}}$ was not used. For simulations, $B_{\text{pair}}$ has no strict/permissive distinction. The experimental analysis additionally included glucose medium, denoted $G$, because the growth environment can affect ecological properties at every level. Selecting one quantity per role avoided redundant representations of closely related metrics while retaining the hypothesized progression from properties of individual species to pair interactions, network organization, and community outcomes.

The workflow had four stages: (i) prespecification of candidate arrows among ecological layers; (ii) conditional-association screening of those arrows; (iii) fitting an additive-noise graphical model and estimating the information contribution of each retained arrow; and (iv) resampling-based uncertainty estimation and targeted sensitivity analysis. Exact screening, resampling, and sensitivity scopes differ between the full-grid simulation summaries, representative graphs, and experimental analysis and are stated in their corresponding figure captions.

#### 10.2 Step 1: Prespecified Graph

The prespecified directed acyclic graphs encode the hypothesis that properties at finer ecological scales can contribute to properties at coarser scales. For the gLV simulations without Allee effects, the candidate arrows were

$$
\begin{aligned}
B_{\text{pair}} &\to T,\ D,\ M, \\
T &\to D,\ M.
\end{aligned}
\tag{46}
$$

Thus, pair bistability could contribute directly to network-level Top-down control or to either community outcome, while Top-down control could contribute directly to community divergence or multistability.

The graph for gLV systems with Allee effects added the single-species layer. Allee-effect prevalence was allowed to contribute to every downstream ecological layer:

$$
F_{\text{Allee}} \to B_{\text{pair}},\ T,\ D,\ M, \tag{47}
$$

in addition to all arrows for gLV systems without Allee effects in Eq. (46). The experimental graph used the same ecological arrows with $B_{\text{pair}}^{\text{strict}}$ in place of $B_{\text{pair}}$, and added glucose medium as a root with candidate arrows to all five ecological variables:

$$
G \to F_{\text{Allee}},\ B_{\text{pair}}^{\text{strict}},\ T,\ D,\ M. \tag{48}
$$

No candidate arrow was forced to remain in any current analysis.

#### 10.3 Step 2: Conditional-association Screening

For each candidate arrow $X \rightarrow Y$, we tested the rank-based partial association between $X$ and $Y$ conditional on the other candidate parents of $Y$, that is, conditional on $\mathrm{PA}(Y) \setminus \{X\}$. This asks whether the source retains evidence of association with the target after accounting for the other variables that the assumed graph allows to enter that target.

For the main experimental graph, a relationship was retained if $p < 0.1$ in at least 500 of 1,000 bootstrap samples. The graph was refitted in 100 resampled datasets, with arrow-strength intervals spanning the 5th to 95th percentiles. Figure-specific sample sizes, screening thresholds and support-cutoff comparisons are given in the corresponding supplementary captions. The matrix-robustness analysis additionally allowed the realized mean, variability and directional asymmetry of interactions to predict the ecological quantities.

#### 10.4 Step 3: Graphical-model Fitting and Arrow Strength

On each filtered graph, we assigned empirical distributions to root nodes and additive-noise models to non-root continuous nodes:

$$X_i = f_i(\mathrm{PA}_i) + \varepsilon_i, \qquad \varepsilon_i \perp\!\!\!\perp \mathrm{PA}_i. \tag{49}$$

We selected each function $f_i$ by five-fold cross-validation among linear regression, histogram gradient boosting, and quadratic polynomial regression. Polynomial models were excluded when the parent count exceeded five to reduce overfitting, and linear regression received a 5% advantage margin during model ranking so that a nonlinear model was selected only when it clearly reduced mean squared error.

For each retained arrow, for continuous outcomes, DoWhy arrow strength quantifies the increase in the target's conditional variance when information from that parent is removed by independently randomizing the parent from its marginal distribution [40, 39]. It therefore provides a common measure of the conditional information contribution of each retained arrow rather than merely repeating its partial-correlation coefficient.

#### 10.5 Step 4: Uncertainty and Interpretation

For uncertainty estimation, variables were standardized within resampled datasets before the graphical model was refitted and arrow strengths recalculated. We summarize the resulting resampled arrow-strength distributions with intervals; the number of refits and interval level are specified for each displayed analysis in its caption. Targeted sensitivity analyses varied the Top-down control definition and screening support where relevant, while the simulation robustness analysis separately examined whether realized interaction-matrix properties altered the inferred conditional graph.

The direction of an arrow is imposed by the prespecified ecological graph, not learned from observational data. Retained arrows and their strengths therefore represent conditional associations and information contributions under that assumed graph. They do not by themselves establish a biological mechanism, prove mediation, or show that the same relationship would persist under intervention.

### Part II
### Supplementary Figures

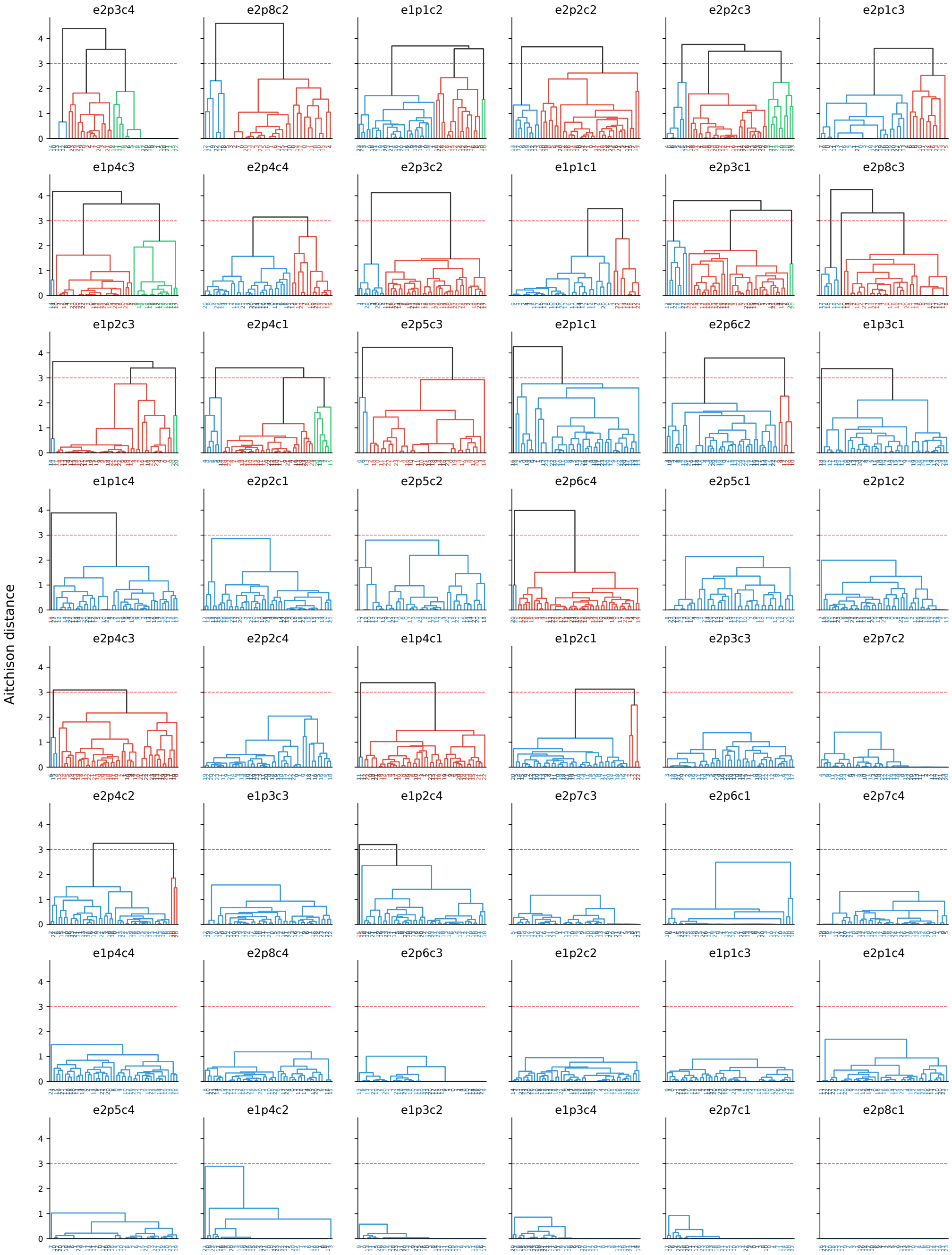

**Supplementary Fig. 1. Sequence-composition dendrograms for community outcome clustering.** Each panel groups the pooled final-day and day-16 compositions of one set of eight species. Samples were converted to relative abundance, floored at 0.001, and compared using Euclidean distance after a base-10 centered-log-ratio transformation. Average-linkage clustering was cut at distance 3.0 (red dashed line); branch colors identify the resulting endpoint states (Supplementary Methods, Section 5.5). Leaves are labeled by initial-mixture number. The same pooled clustering defines states at both sampling times, allowing persistence and transitions to be compared. Species sets are ordered by decreasing mean endpoint divergence.

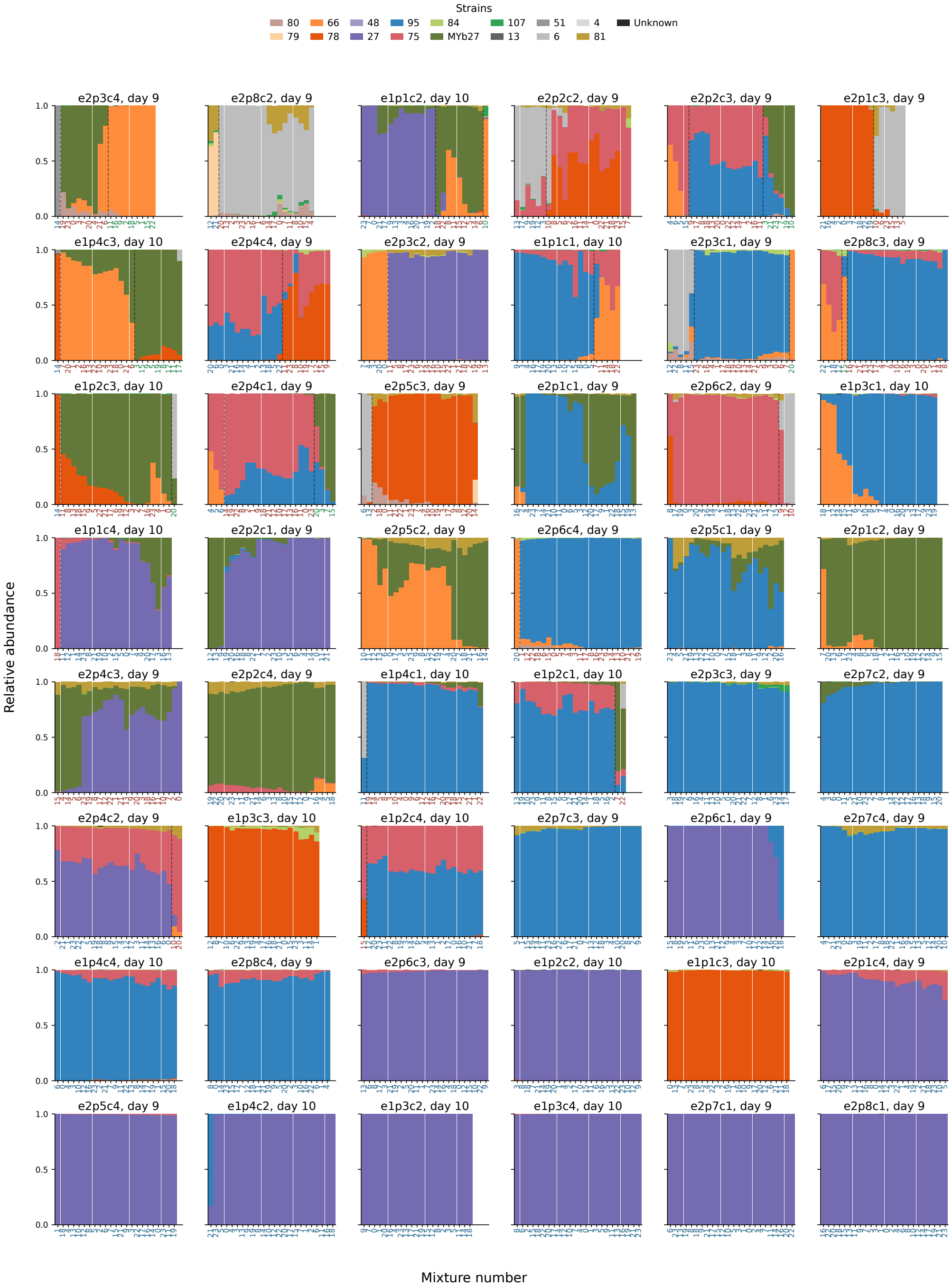

**Supplementary Fig. 2. Final-day community compositions grouped by sequence-based outcome clusters.** Each panel shows one set of eight species on its final analysis day: day 9 in experiment 2 or day 10 in experiment 1 (Supplementary Methods, Section 2.4.2). Each stacked bar is an initial-mixture replicate, and colors identify strains. Species sets are ordered by decreasing divergence across the selected endpoints. Within each species set, bars follow the pooled composition clustering shown in Supplementary Fig. 1; dashed lines separate endpoint states and colored mixture numbers mark state membership. The pooled order makes alternative states comparable between sampling times.

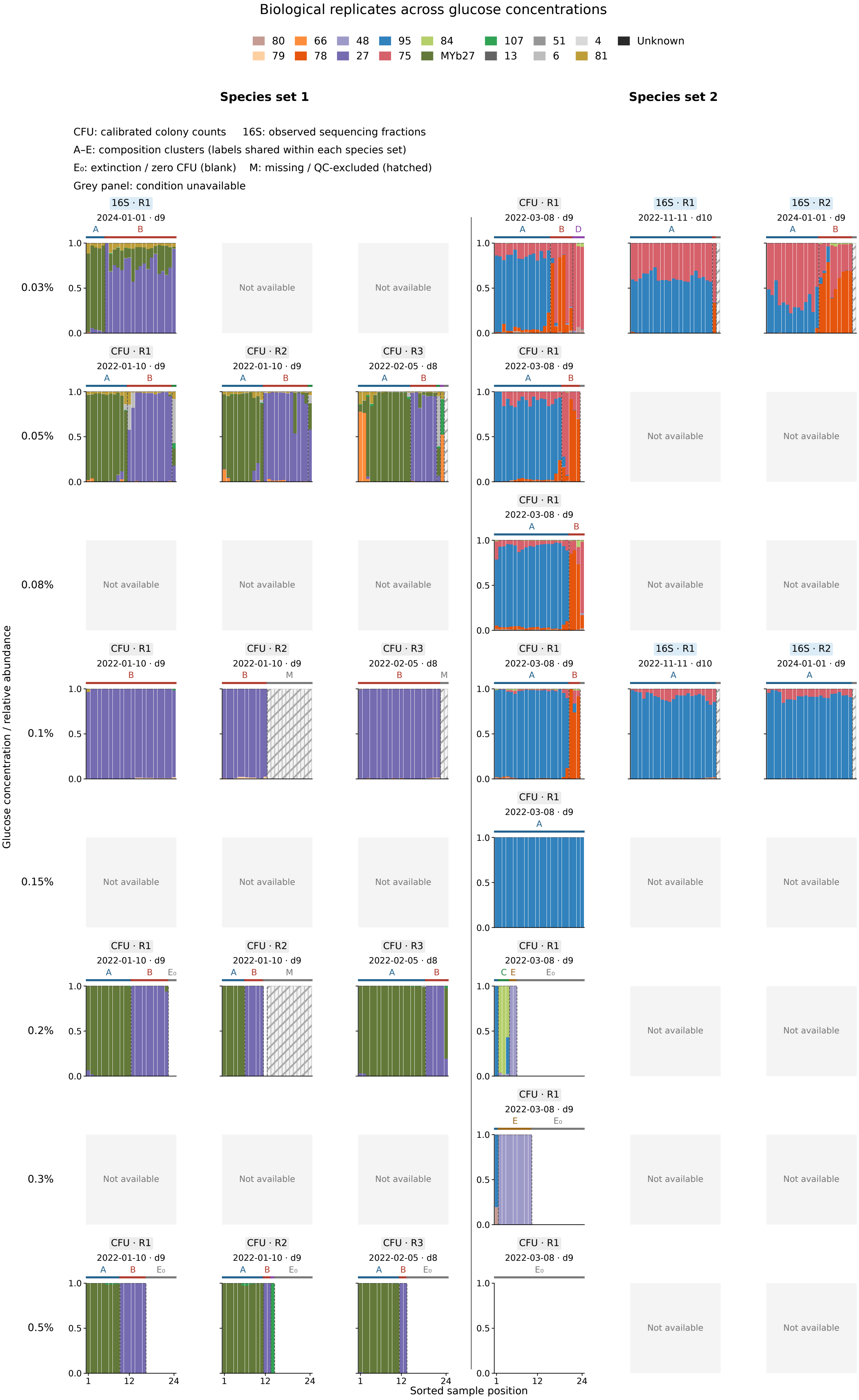

Biological replicates across glucose concentrations
80
79
66
78
48
27
95
75
84
MYb27
107
13
51
6
4
81
Unknown
Species set 1
Species set 2
CFU: calibrated colony counts 16S: observed sequencing fractions
A–E: composition clusters (labels shared within each species set)
$E_0$: extinction / zero CFU (blank) M: missing / QC-excluded (hatched)
Grey panel: condition unavailable
Glucose concentration / relative abundance
0.03%
16S · R1 2024-01-01 · d9 A B
1.0 0.5 0.0
Not available
Not available
CFU · R1 2022-03-08 · d9 A B D
1.0 0.5 0.0
16S · R1 2022-11-11 · d10 A
16S · R2 2024-01-01 · d9 A B
0.05%
CFU · R1 2022-01-10 · d9 A B
1.0 0.5 0.0
CFU · R2 2022-01-10 · d9 A B
CFU · R3 2022-02-05 · d8 A B
CFU · R1 2022-03-08 · d9 A B
1.0 0.5 0.0
Not available
Not available
0.08%
Not available
Not available
Not available
CFU · R1 2022-03-08 · d9 A B
1.0 0.5 0.0
Not available
Not available
0.1%
CFU · R1 2022-01-10 · d9 B
1.0 0.5 0.0
CFU · R2 2022-01-10 · d9 B M
CFU · R3 2022-02-05 · d8 B M
CFU · R1 2022-03-08 · d9 A B
1.0 0.5 0.0
16S · R1 2022-11-11 · d10 A
16S · R2 2024-01-01 · d9 A
0.15%
Not available
Not available
Not available
CFU · R1 2022-03-08 · d9 A
1.0 0.5 0.0
Not available
Not available
0.2%
CFU · R1 2022-01-10 · d9 A B $E_0$
1.0 0.5 0.0
CFU · R2 2022-01-10 · d9 A B M
CFU · R3 2022-02-05 · d8 A B
CFU · R1 2022-03-08 · d9 C E $E_0$
1.0 0.5 0.0
Not available
Not available
0.3%
Not available
Not available
Not available
CFU · R1 2022-03-08 · d9 E $E_0$
1.0 0.5 0.0
Not available
Not available
0.5%
CFU · R1 2022-01-10 · d9 A B $E_0$
1.0 0.5 0.0
1 12 24
CFU · R2 2022-01-10 · d9 A B $E_0$
1 12 24
CFU · R3 2022-02-05 · d8 A B $E_0$
1 12 24
CFU · R1 2022-03-08 · d9 $E_0$
1.0 0.5 0.0
1 12 24
Not available
Not available
Sorted sample position

**Supplementary Fig. 3. CFU and sequencing compositions across glucose concentrations.** Rows show eight glucose concentrations in ascending order; three replicate slots for each species set occupy the left and right halves. Each available panel contains 24 initial-mixture positions and is labeled by measurement method, replicate, experiment date and sampling day. CFU fractions are converted to sequencing-equivalent fractions using the species-specific preculture calibration (Supplementary Methods, Section 3.2.2); 16S panels show observed sequencing fractions. There are 25 available panels. Columns are replicate slots rather than fixed experiment identities: at 0.03% glucose, the first slot of Set 1 contains its sequencing experiment, whereas other available Set 1 panels contain CFU experiments. Colors identify species.

A–E denote composition clusters defined separately within each species set, pooling valid endpoints across glucose concentrations and methods. Average linkage is applied to Euclidean distances after a base-10 centered-log-ratio transformation with a 0.001 abundance floor, and cut at distance 3. Clusters containing at least 5% of pooled valid endpoints precede rarer groups; within each tier, labels follow a fixed ordering of centroid compositions. Thus a letter identifies the same pooled composition group across panels within a set, but does not imply the same state between sets or establish dynamical stability. Bars follow cluster order, then $E_0$ (extinction, recorded zero CFU; blank), then M (missing or QC-excluded; hatched). Grey panels denote unavailable conditions. Single-position groups retain their colored strip but omit the letter for readability. Sample positions are sorted independently within panels; they do not imply matched initial-mixture identities between experiments.

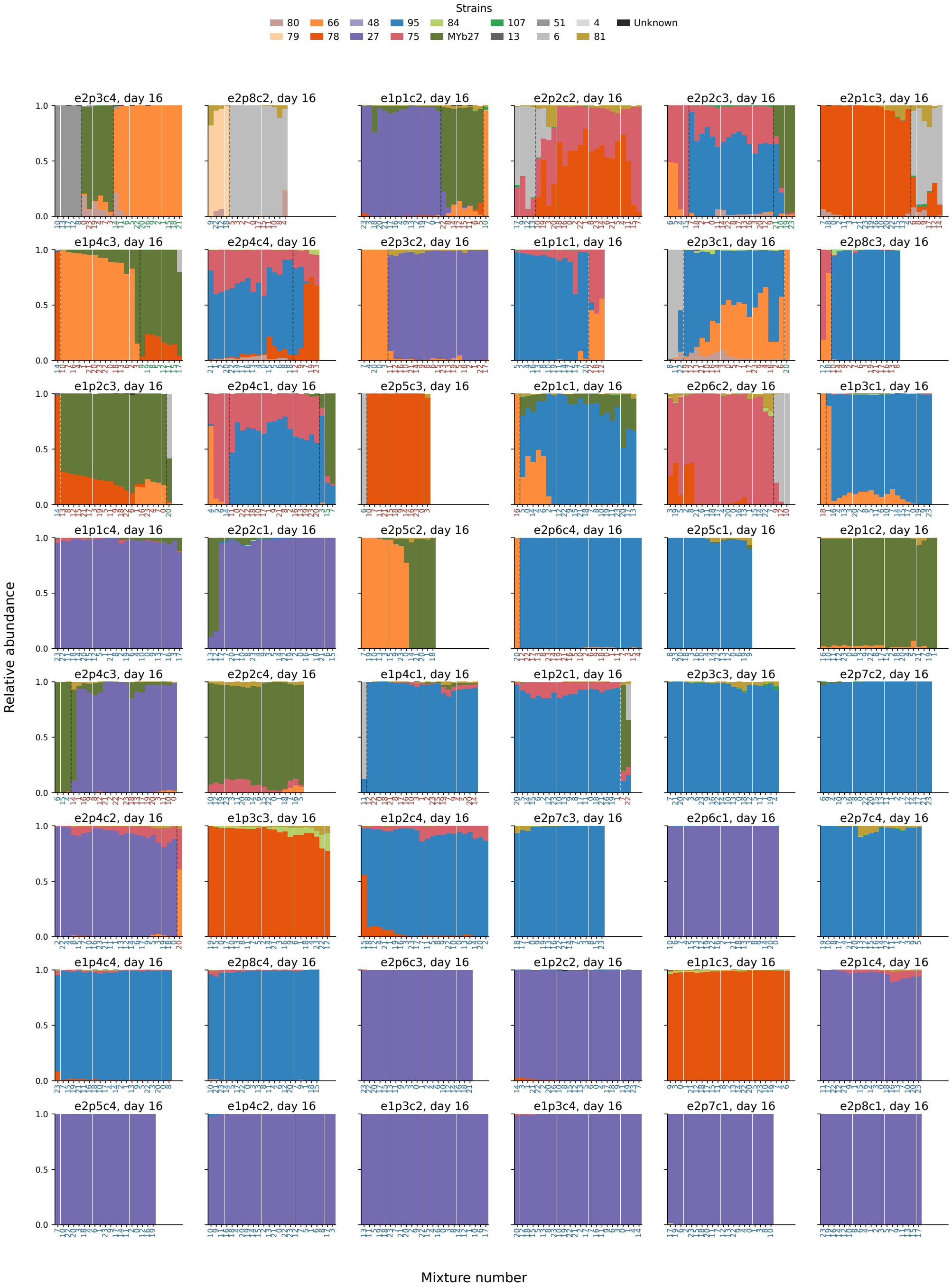

**Supplementary Fig. 4. Day-16 community compositions grouped by sequence-based outcome clusters.** Day-16 compositions of the same species sets and initial mixtures shown in Supplementary Fig. 2. Colors identify strains; dashed lines and colored mixture numbers mark the states defined by pooled final-day and day-16 clustering (Supplementary Methods, Section 5.5). Species sets appear in the same order. The common clustering and ordering allow persistent states and changes after the perturbation period to be compared directly.

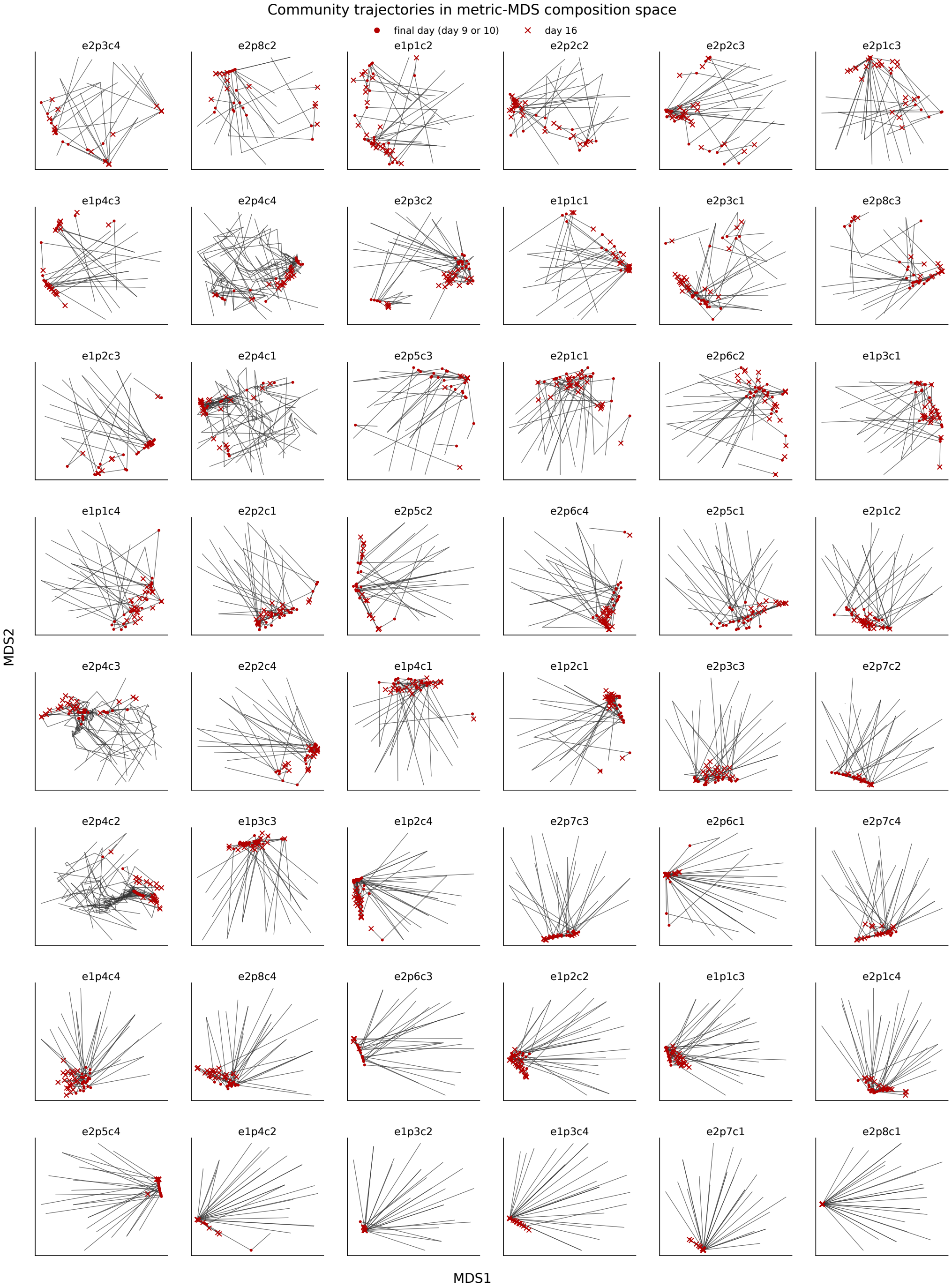

**Supplementary Fig. 5. Community assembly trajectories in sequence-composition space.** Metric multidimensional scaling of Aitchison distances (Supplementary Methods, Section 5.5), fitted separately for each eight-species set. For each distance, the larger read-count vector was scaled to the smaller total and rounded to limit sequencing-depth effects. The lowest-stress embedding from four initializations was retained (fixed seed, at most 300 iterations). Gray lines connect each initial mixture through time; red circles mark day 9/10 and crosses day 16. Panels follow decreasing divergence; their coordinates are not directly comparable.

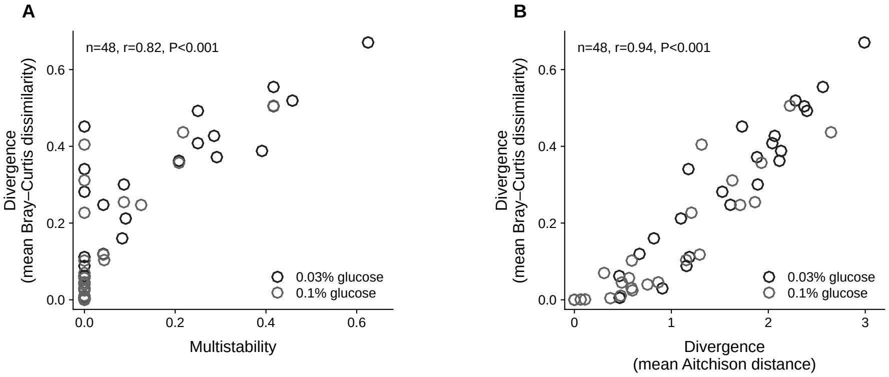

**Supplementary Fig. 6. Community divergence measured with Bray–Curtis dissimilarity. (A)** Equivalent to Figure 1D, with divergence measured as mean Bray–Curtis dissimilarity instead of mean Aitchison distance (Supplementary Methods, Section 5.5), for the same 48 sets of eight species. **(B)** Correlation between divergence measured by mean Bray–Curtis dissimilarity and mean Aitchison distance. Both divergence measures average all unordered pairs of the same selected endpoints, one per culture. Bray–Curtis uses normalized sequencing compositions without a pseudocount; Aitchison retains the $10^{-3}$ floor and base-10 CLR transformation. Multistability retains the original Aitchison-based endpoint clustering (average linkage, distance threshold 3), so this comparison tests the divergence measure rather than the clustering definition. Hollow octagons denote sets of eight species; black and gray distinguish 0.03% and 0.1% glucose. Statistics are pooled Pearson correlations with nominal two-sided $P$ values. Species sets overlap, and divergence and clustering use the same endpoint measurements; these correlations are descriptive.

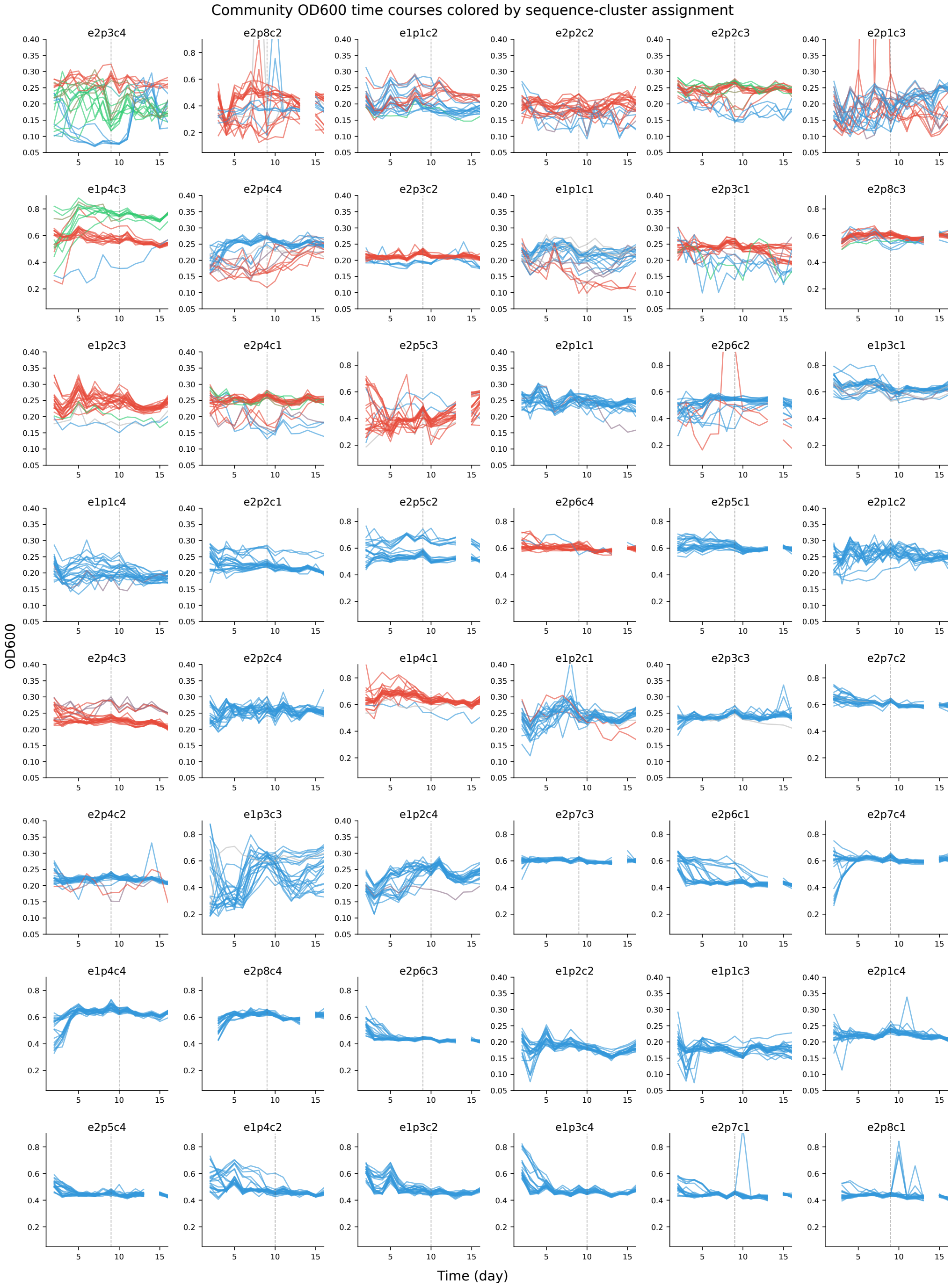

**Supplementary Fig. 7. Community OD600 time courses colored by sequence-cluster assignment.** Optical density at 600 nm for the 24 cultures of each species set over 16 days. Colors link biomass trajectories to the composition states identified by sequencing (Supplementary Methods, Section 5.5): a shared final-day/day-16 state has its cluster color, a transition has a blended color, and incomplete sequencing uses the available state color or gray. The dashed line marks the final analysis day (day 9 or 10). Species sets are ordered by decreasing endpoint divergence; vertical scales differ between glucose media to show variation within each environment. Optical density describes total biomass and is not used to assign composition states.

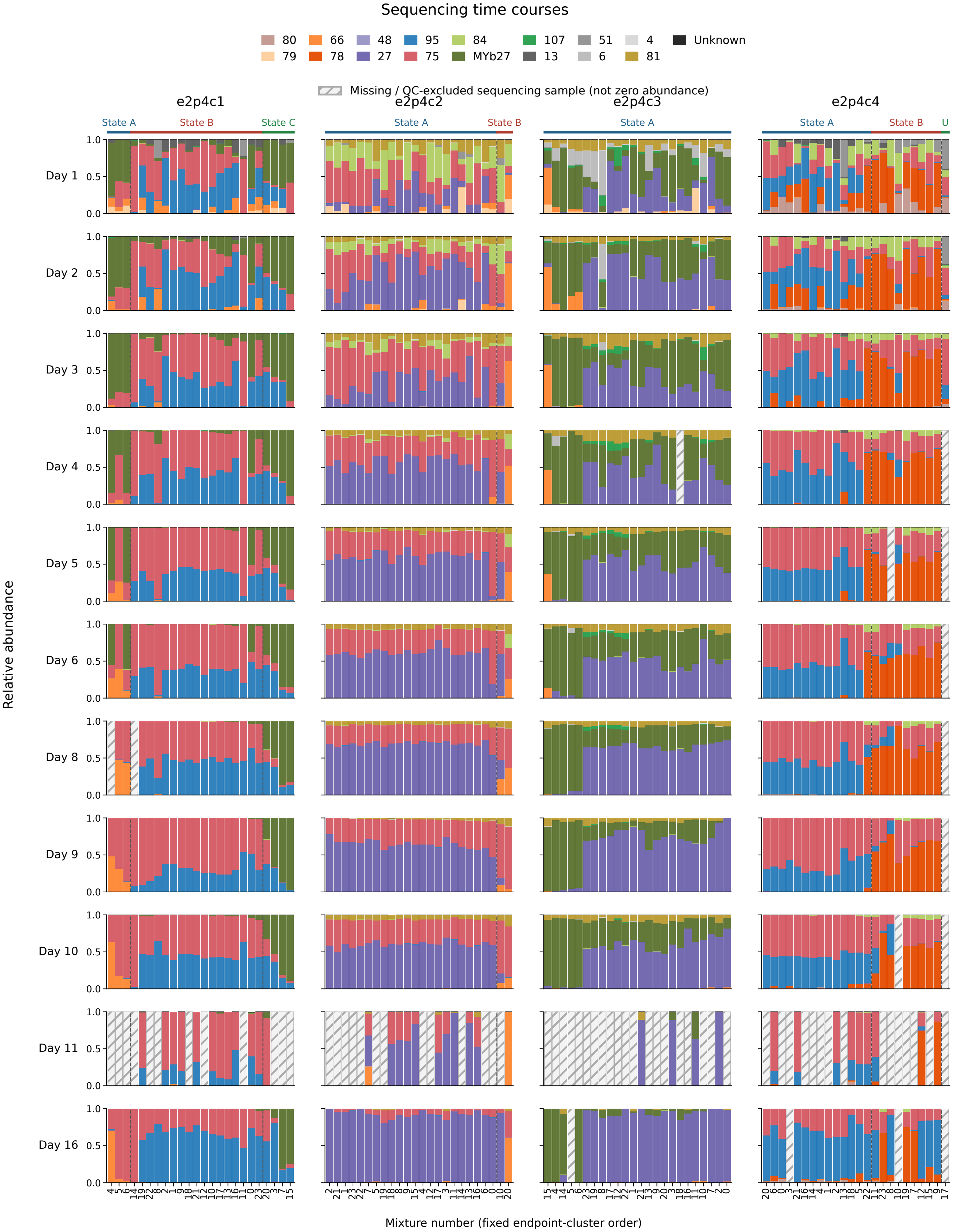

Hatching: missing sample. U: no endpoint assignment. States are community-specific.

**Supplementary Fig. 8. Selected community time courses measured by 16S sequencing show convergence toward stable composition states despite OD fluctuations, with occasional state hopping.** Sequencing relative abundances for the four densely sampled sets of eight species in 0.03% glucose. Columns identify species sets and rows show all sampled days from day 1 to day 16; inferred day-zero compositions are omitted. Each bar represents one initial mixture, with strain colors matching the endpoint-composition panels. Mixture positions remain fixed across days. They are grouped by the stored pooled day-9/day-16 composition clusters, using the day-9 assignment when available and the day-16 assignment otherwise, and ordered within groups by the stored hierarchical clustering order. A, B and C name these groups separately within each species set; letters do not imply equivalent states across species sets. U denotes a mixture with neither endpoint assignment. Dashed lines separate groups. Hatched positions indicate missing or QC-excluded sequencing samples (Supplementary Methods, Section 3.2.3), not zero abundance or extinction; no composition is imputed.

The time courses show persistent community compositions alongside occasional changes between composition states. Group labels describe endpoint assignments and are not independent classifications of each intermediate sample. The corresponding biomass trajectories are shown in Supplementary Fig. 7. Some trajectories retain similar relative composition despite appreciable OD fluctuations. For example, in e2p4c4 mixture 9, OD decreases from 0.235 on day 6 to 0.155 on day 8 while the Bray–Curtis dissimilarity between sequencing compositions is 0.041. Other trajectories show changes in both measurements; OD and relative composition report different aspects of community dynamics.

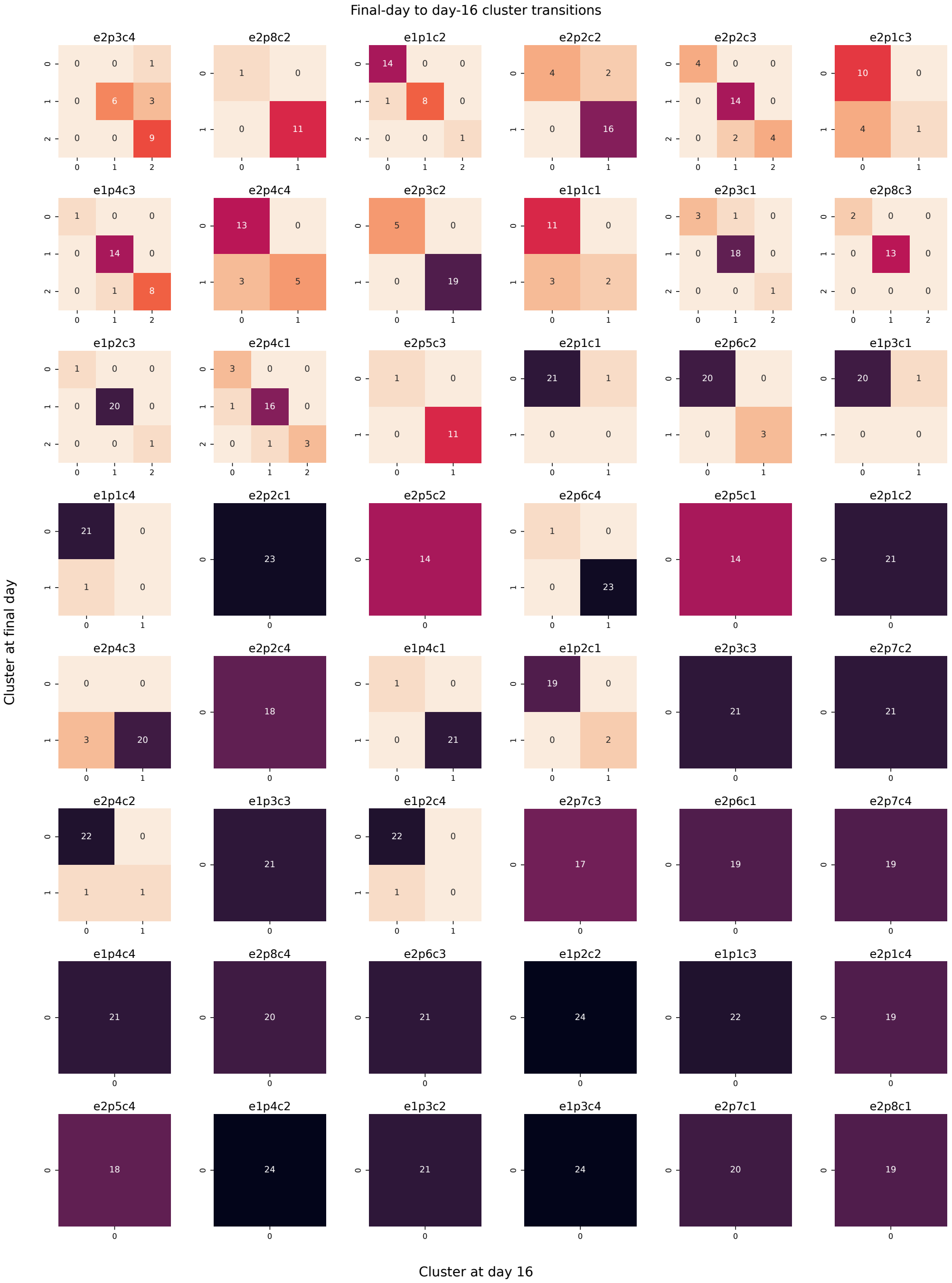

**Supplementary Fig. 9. Transitions between final-day and day-16 community sequence states.** Rows and columns show pre-perturbation (day 9/10) and day-16 states, respectively, using pooled endpoint clustering (Supplementary Methods, Section 5.5 and Supplementary Fig. 1). Numbers count matched cultures; color is the count divided by 24 starting mixtures. Cultures missing either state are omitted. Diagonal cells indicate persistence. Among the 25 sets with multiple states across both days (22 with multiple states among the selected endpoints), 491 of 522 matched cultures stayed in their state. Cultures left smaller states far more often than the largest state of their set (25/98 versus 6/424; two-sided Fisher's exact test, $P < 10^{-13}$). Of the 31 transitions, 25 led to a larger state, close to the 23.6 expected if destinations were drawn in proportion to state size ($P = 0.21$); the direction of transitions is therefore not evidence of bias beyond state size. State sizes are pooled-occupancy counts.

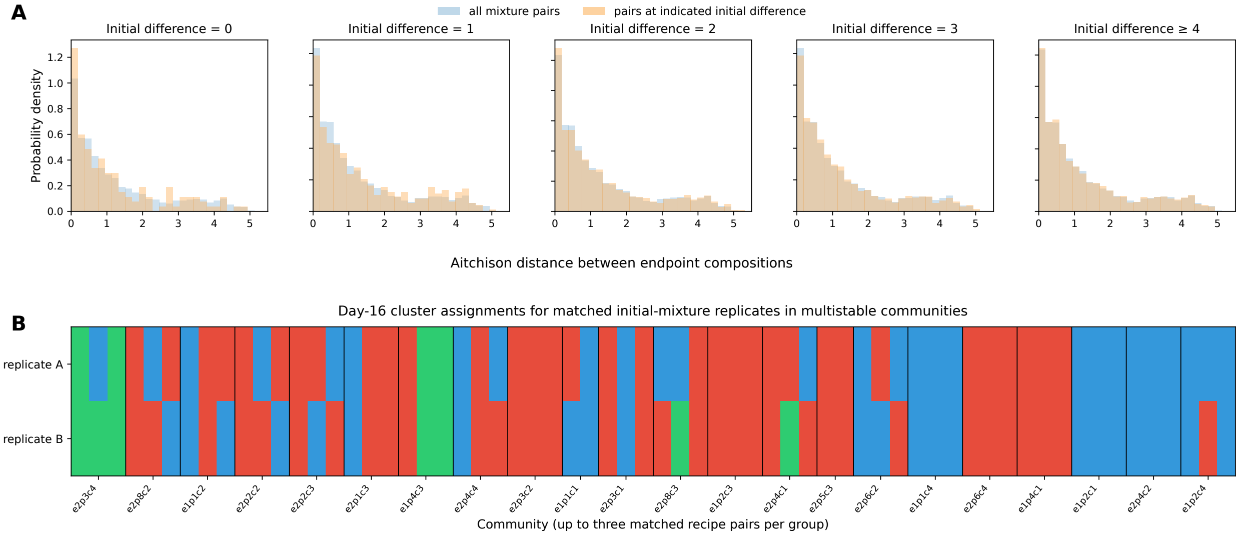

**Supplementary Fig. 10. Sensitivity of final community composition to initial mixture differences.** **(A)** Aitchison distances at the selected endpoints (Supplementary Methods, Section 5.5) between pairs of cultures from the same species set. Orange histograms select initial mixtures differing in the high- versus low-density inoculum of zero, one, two, three, or at least four species; blue histograms show all pairs of initial mixtures within each species set as a reference. Both use 29 equal-width bins from 0 to 5.5 and are normalized to probability density. **(B)** Final states of independent cultures with identical initial recipes, restricted to species sets classified as multistable. Each column is a matched replicate pair; the two rows show its two cultures, with colors identifying endpoint states. The comparison separates designed changes in starting composition from variation between repeated recipes. Distances sharing a culture are not independent replicates.

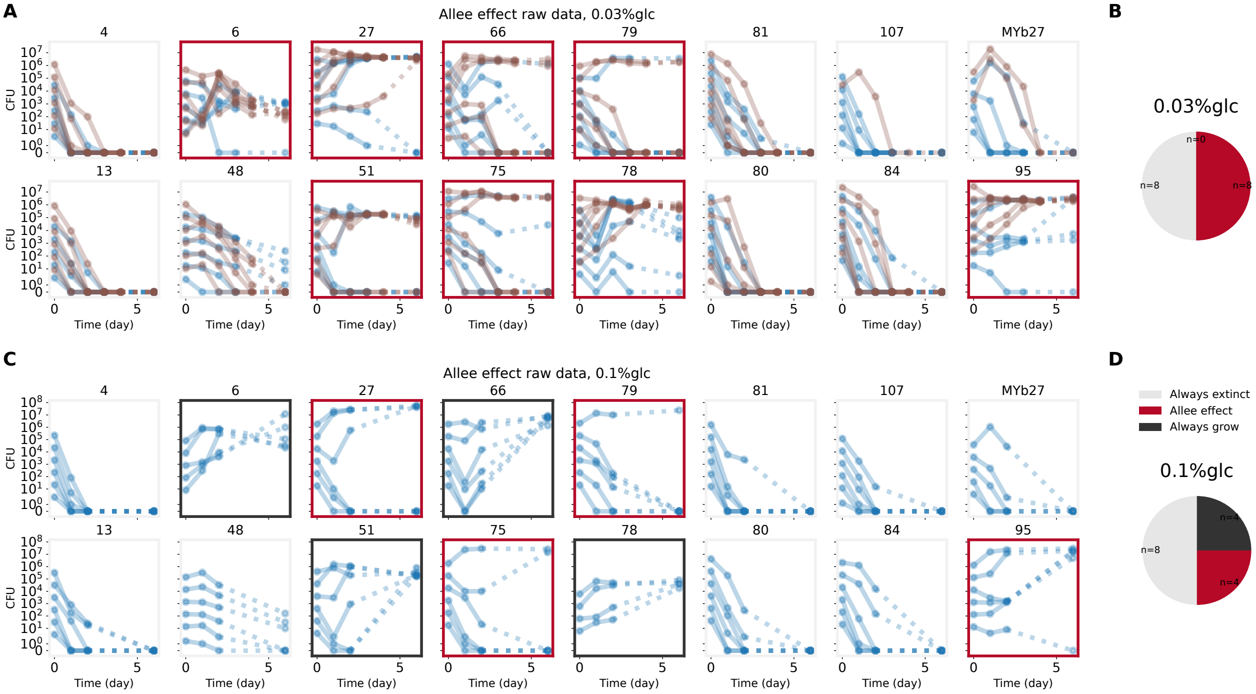

**Supplementary Fig. 11. Single-species Allee-assay trajectories and growth-class summaries.** **(A, C)** CFU trajectories from a dilution series for each isolate in 0.03% and 0.1% glucose. Lines follow individual starting cultures and panel borders indicate growth class (Supplementary Methods, Section 5.2). Initial densities below 1 CFU per 5 $\mu$L were excluded from classification; final counts of at least 10 CFU per 5 $\mu$L indicate growth. A finite starting-density threshold separates growth and extinction in the Allee class. Strain 48 was classified as extinct in both media using its declining trajectory. **(B, D)** The resulting counts are 8 extinct, 8 Allee and 0 always-growing isolates at 0.03% glucose, and 8, 4 and 4 at 0.1%. Pooled Allee prevalence is $12/32 = 37.5\%$ across species–medium combinations. Symmetric-log axes retain low counts and zeros while showing the full density range.

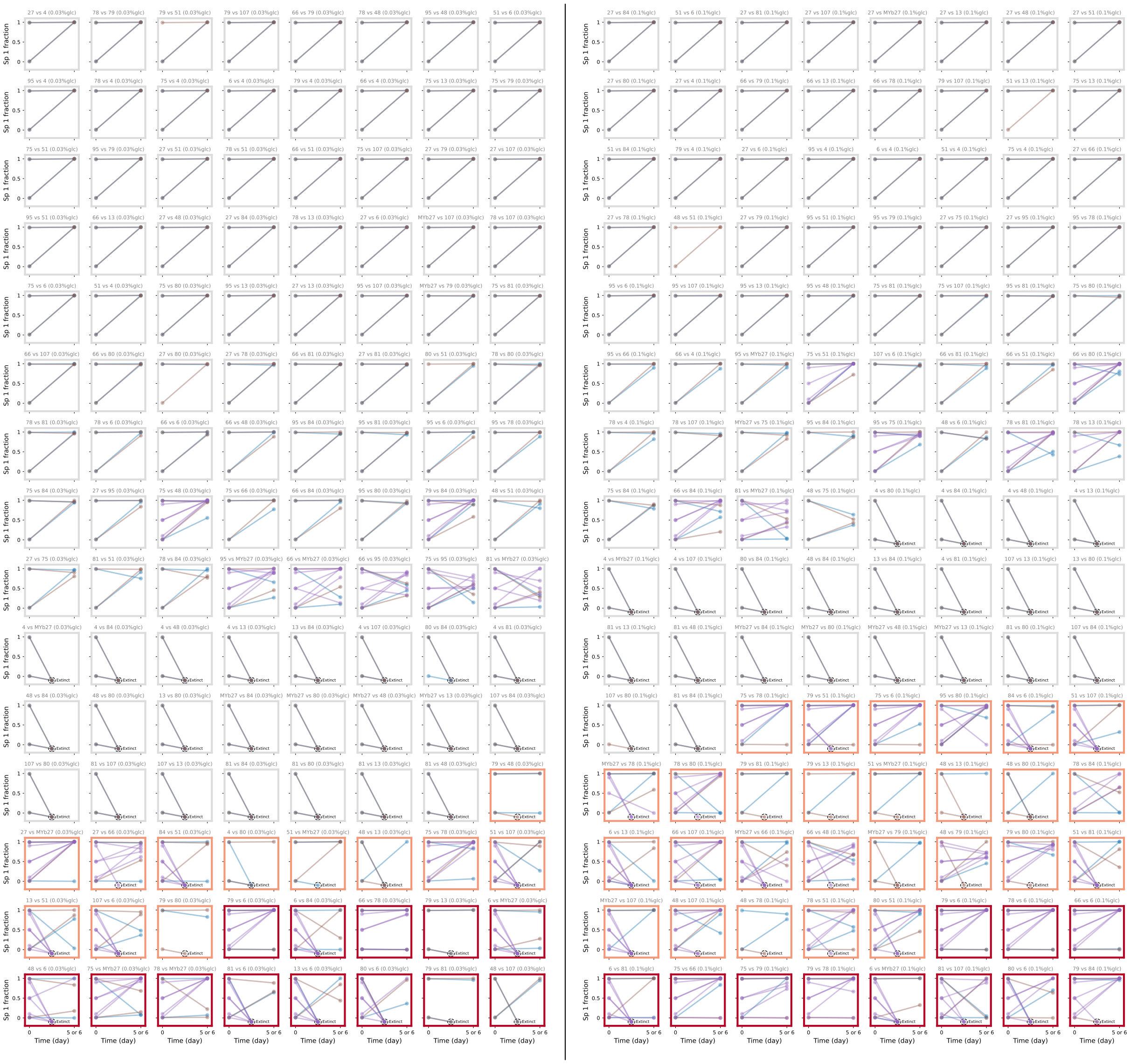

**Supplementary Fig. 12. Pairwise competition trajectories sorted by endpoint outcome class.** Each panel shows one species pair in 0.03% glucose (left) or 0.1% glucose (right). Lines connect the starting fraction of the first species to its endpoint fraction on day 5 or 6; colors distinguish biological replicates. Measurements with more than 5% contaminant CFU were excluded. Endpoints below 100 total CFU per 5 $\mu$L are plotted at the extinction marker (Supplementary Methods, Section 5.3). Within stability categories, panels are ordered by endpoint outcome; coexistence requires both mean species fractions to be at least 0.001. Borders indicate clear monostability, potential multistability or clear multistability according to the state-separation and replicate-support criteria in Supplementary Fig. 13. Connecting initial and final fractions makes dependence on starting composition visible without interpolating unmeasured time points.

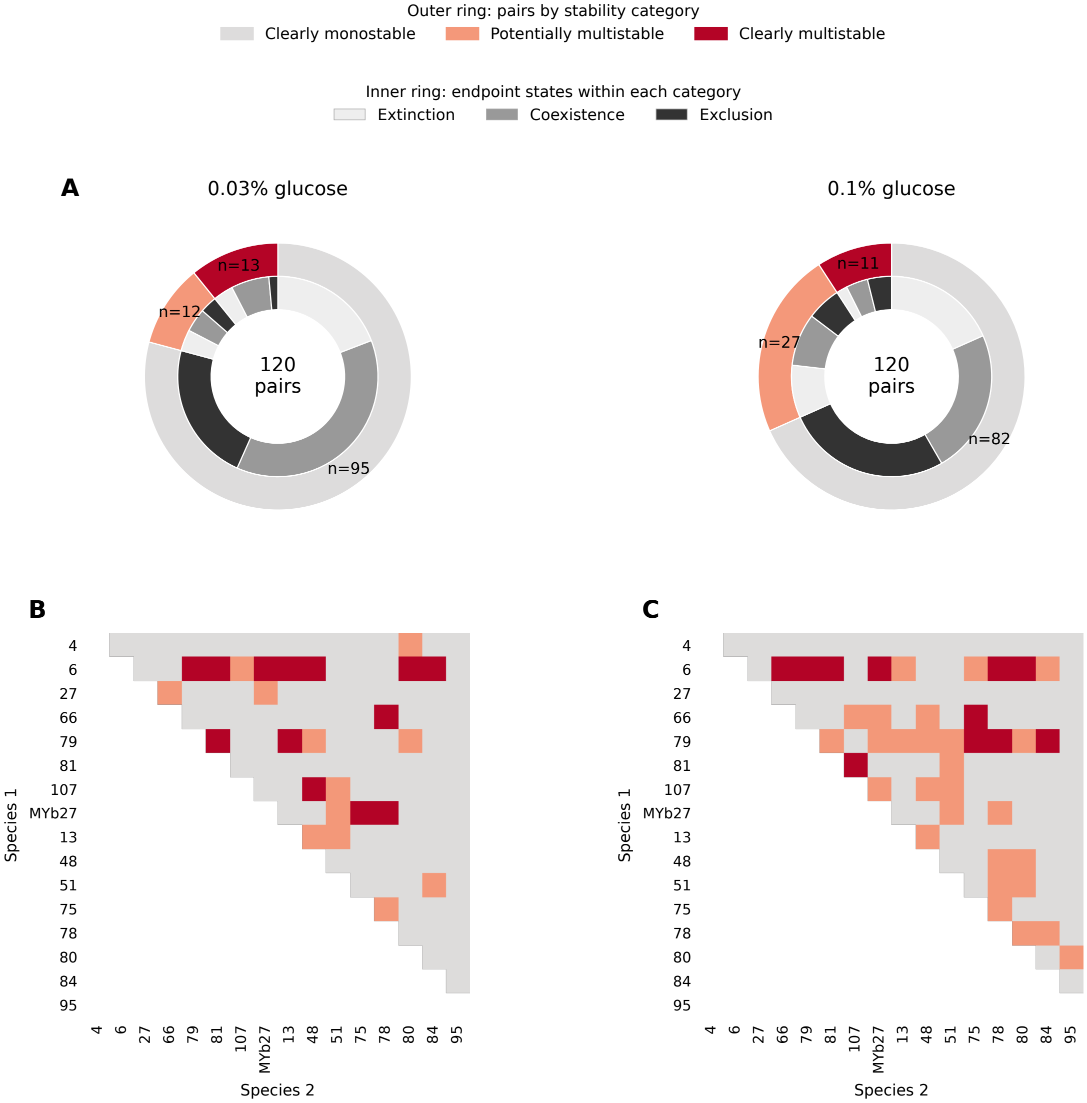

**Supplementary Fig. 13. Pairwise endpoint outcome categories across glucose media. (A)** Outer rings classify 120 species pairs per medium as clearly monostable, potentially multistable or clearly multistable; numbers count pairs. Within each outer sector, the inner ring shows the proportions of observed endpoint states classified as extinction, coexistence or exclusion. Coexistence requires both cluster-mean species fractions to be at least 0.001 (0.1%). Multistability can include coexistence at different relative abundances: four pairs in 0.03% glucose and one in 0.1% glucose have two coexistence states, each supported by at least two biological replicates. **(B, C)** The same stability classifications by species identity. State clustering and replicate-support criteria are described in Supplementary Methods, Section 5.3.

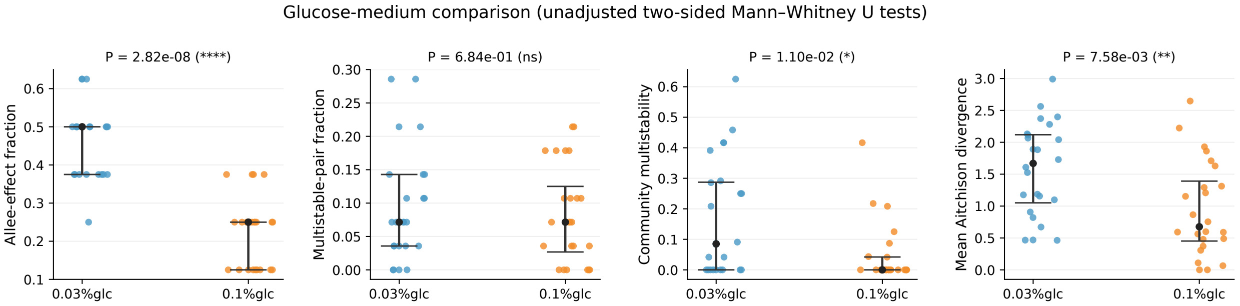

**Supplementary Fig. 14. Effect of glucose medium on Allee, pairwise, and community outcome metrics.** Comparison of 24 sets of eight species per glucose medium; black markers and bars show medians and interquartile ranges. Panels show Allee prevalence, clearly multistable pair fraction, multistability and divergence (Supplementary Table 3). Species fractions divide counts by eight; pair fractions divide by the number of classified pairs among the 28 possible pairs. Titles report two-sided Mann–Whitney $U$ tests, without multiplicity correction. Shared strains and pair measurements limit independence. In Fig. 2C–D, prevalence–divergence associations use two-sided Pearson correlations across all 48 species sets.

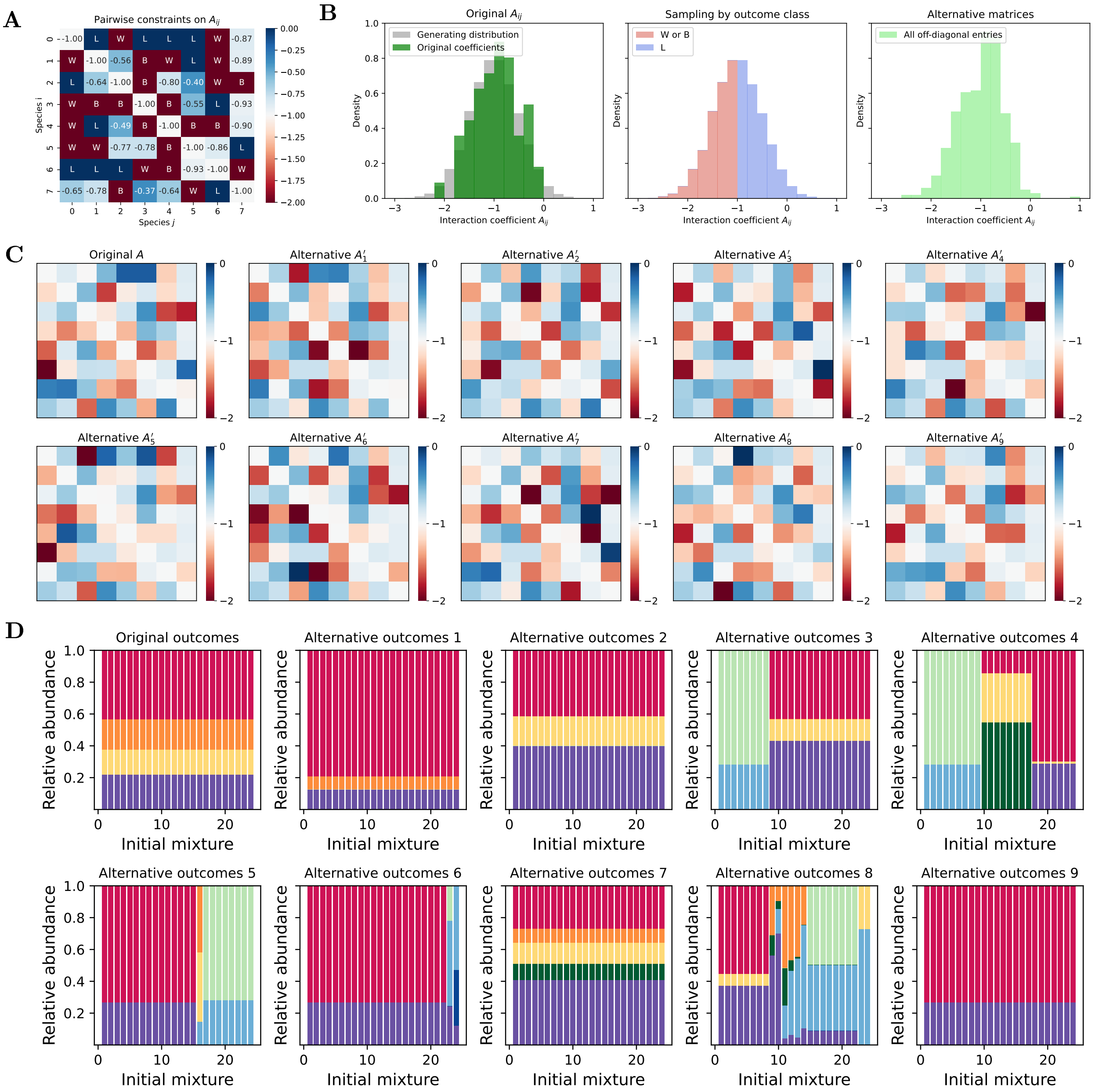

**Supplementary Fig. 15. Community outcomes under alternative interaction matrices consistent with the same pairwise outcome classes.** Eight-species gLV simulation without imposed hierarchy. **(A)** $A_{ij}$ is the effect of species $j$ on species $i$. Coexistence equilibria determine the numerical off-diagonal entries. For exclusion, W means $j$ wins ($A_{ij} < -1$) and L means $j$ loses ($A_{ij} > -1$). B denotes bistability, where either species can win depending on the starting ratio and both coefficients are below $-1$. For lettered entries, color indicates which side of $-1$ is allowed. **(B)** Original off-diagonal coefficients and their generating distribution (left), sampling distributions for unresolved coefficients (middle), and coefficients pooled across the nine alternatives (right). **(C)** Original matrix $A$ and nine alternatives $A'_1$–$A'_9$. **(D)** Endpoint compositions for the same 24 initial mixtures under each matrix, ordered separately by composition. Colors identify species. This simplified illustration uses only the outcome class to sample each unresolved coefficient independently. For bistable pairs, the uncertainty analysis in Fig. 3 also constrains the winner-switch ratio (the initial $N_j/N_i$ at which the winner changes) to lie between the nearest tested ratios won by opposite species (Supplementary Methods, Section 6.1).

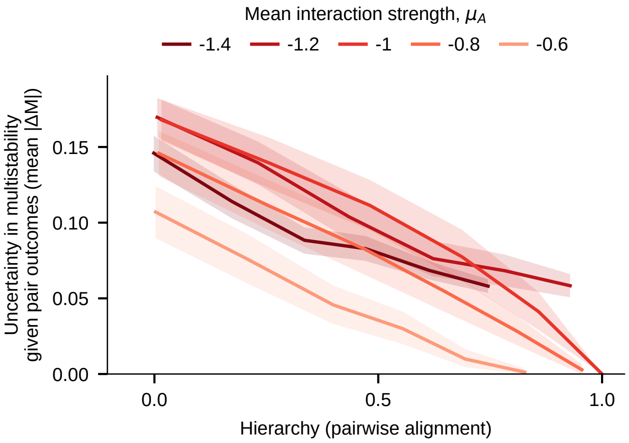

**Supplementary Fig. 16. Multistability uncertainty decreases with interaction hierarchy.** As in Fig. 3C, we compared ten gLV systems with identical pairwise outcomes for each species set (the original system and nine compatible reconstructions, Supplementary Methods, Section 6.1). Multistability $M$ is the fraction of the 24 endpoints outside the largest cluster. For each species set, we averaged $|M_a - M_b|$ over all 45 pairs of compatible systems. Each curve shows one mean interaction strength $\mu_A$. At each of six imposed hierarchy levels, the coordinates are the mean measured pairwise alignment and mean multistability uncertainty across 100 species sets. Shading shows 95% percentile intervals from 2,000 bootstrap resamples of species sets.

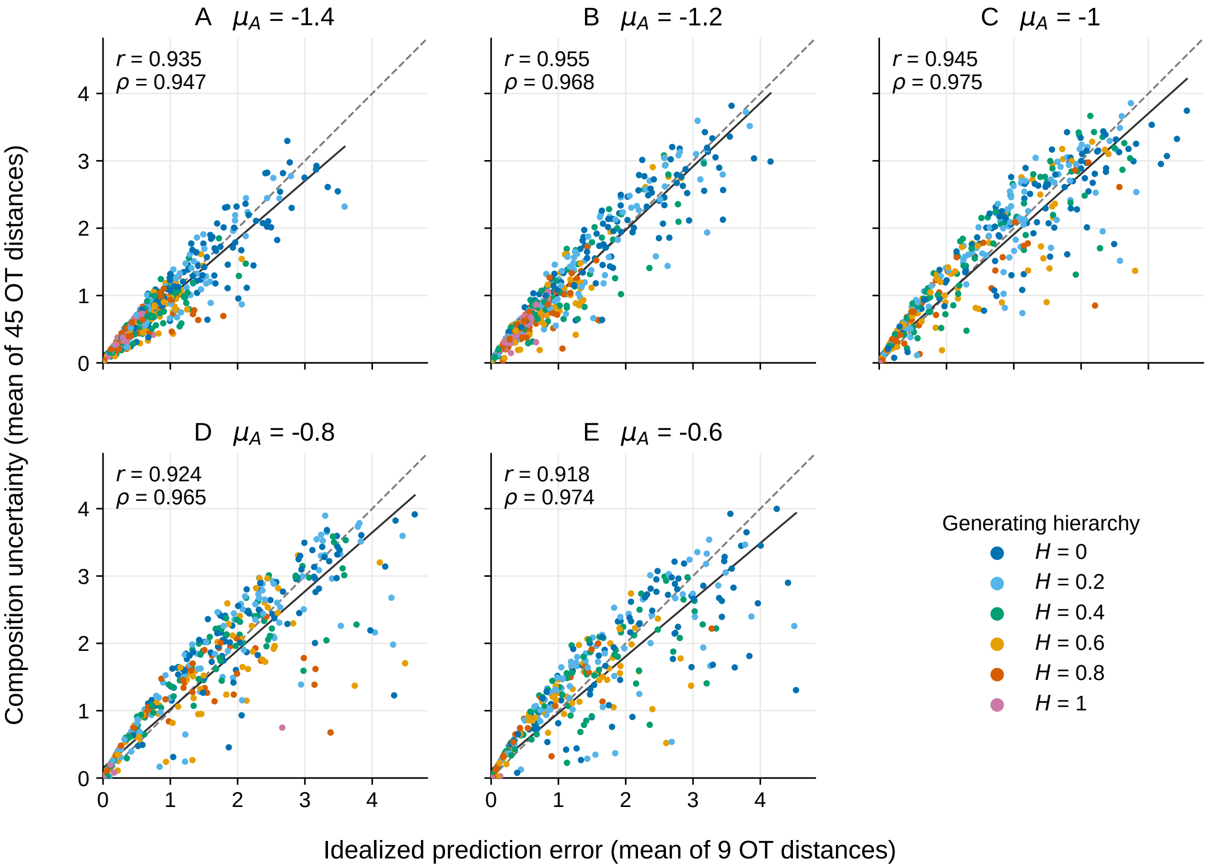

**Supplementary Fig. 17. Composition uncertainty and idealized prediction error.** Panels A–E show the 600 systems at each of five mean interaction strengths $\mu$, each with nine compatible reconstructions (Supplementary Methods, Section 6.1). Idealized prediction error is the mean optimal-transport (OT) distance from the original endpoint distribution to the nine reconstructed distributions. Composition uncertainty is the mean OT distance over all 45 pairs among these ten distributions. Endpoint distances use the Aitchison distance with a fraction floor of 0.001. Colors indicate generating hierarchy; solid lines show least-squares fits, dashed lines show equality, and $r$ and $\rho$ are Pearson and Spearman correlations. The two scores are strongly associated ($r = 0.918$–$0.955$). They share the nine original–reconstruction comparisons: $\mathrm{OT}_{45} = 0.2\,\mathrm{OT}_9 + 0.8\,\mathrm{OT}_{36}$, where $\mathrm{OT}_{36}$ averages distances between reconstructions.

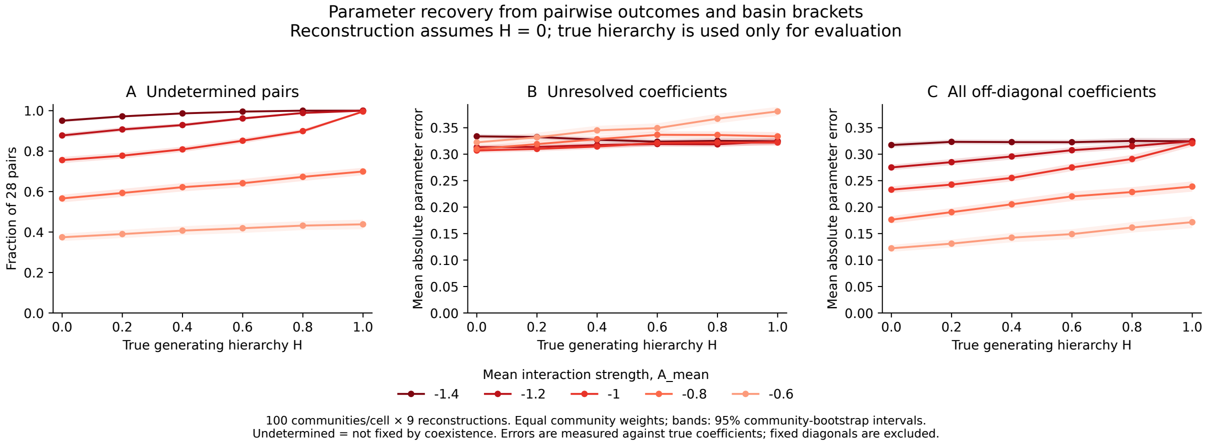

**Supplementary Fig. 18. Interaction-coefficient recovery and community prediction. (A)** Fraction of pairs whose coefficients remain unresolved by coexistence measurements. **(B)** Mean absolute error of unresolved coefficients. **(C)** Mean absolute error of all 56 off-diagonal coefficients. Systems and reconstructions as in Supplementary Methods, Section 6.1; generating hierarchy is used only for evaluation. Errors are averaged within each system across coefficients and reconstructions, then equally across systems, so systems with more unresolved coefficients do not receive greater weight. Bands are pointwise 95% intervals from 4,000 species-set bootstrap resamples. The one system without unresolved coefficients is omitted only from panel B. The comparison tests whether better community prediction requires more accurate numerical coefficient estimates.

**A** Linear models of composition uncertainty $U$ (600 systems per $\mu_A$; each model keeps a subset of the terms)

$$U = \beta_0 + \beta_H H_{\text{pair}} + \beta_C C + \beta_R R + \beta_S S + \varepsilon$$

| | | | | | $R^2$ **at** $\mu_A$ **=** | | | | |
|---|---|---|---|---|---|---|---|---|---|
| **Model** | $H_{\text{pair}}$ | $C$ | $R$ | $S$ | −1.4 | −1.2 | −1.0 | −0.8 | −0.6 |
| M1 Full model | ● | ● | ● | ● | 0.50 | 0.55 | 0.60 | 0.52 | 0.42 |
| M2 Without hierarchy | · | ● | ● | ● | 0.50 | 0.55 | 0.60 | 0.51 | 0.40 |
| **M3 Without consistency** | ● | · | ● | ● | 0.35 | 0.45 | 0.53 | 0.48 | 0.39 |
| M4 Without diversity | ● | ● | · | · | 0.50 | 0.54 | 0.60 | 0.50 | 0.42 |
| **M5 Hierarchy only** | ● | · | · | · | 0.31 | 0.41 | 0.49 | 0.42 | 0.38 |
| M6 Consistency only | · | ● | · | · | 0.49 | 0.54 | 0.59 | 0.49 | 0.40 |
| M7 Diversity only | · | · | ● | ● | 0.19 | 0.30 | 0.39 | 0.27 | 0.11 |

**How hierarchy-explained variance ($R_H^2$) is split**

$R_H^2$ = $R^2$ of M5: variance explained by hierarchy alone

- Consistency only: $s_{HC}$ = M3 + M2 − M7 − M1
- Consistency + diversity: $s_{HCV} = R_H^2 - u_H - s_{HC} - s_{HV}$
- Diversity only: $s_{HV}$ = M4 + M2 − M6 − M1
- Unique to hierarchy: $u_H$ = M1 − M2

(Mk: $R^2$ of model k; shares shown as % of $R_H^2$)

**Effect retained with diversity held fixed**

= $\beta_H$ in M3 / $\beta_H$ in M5

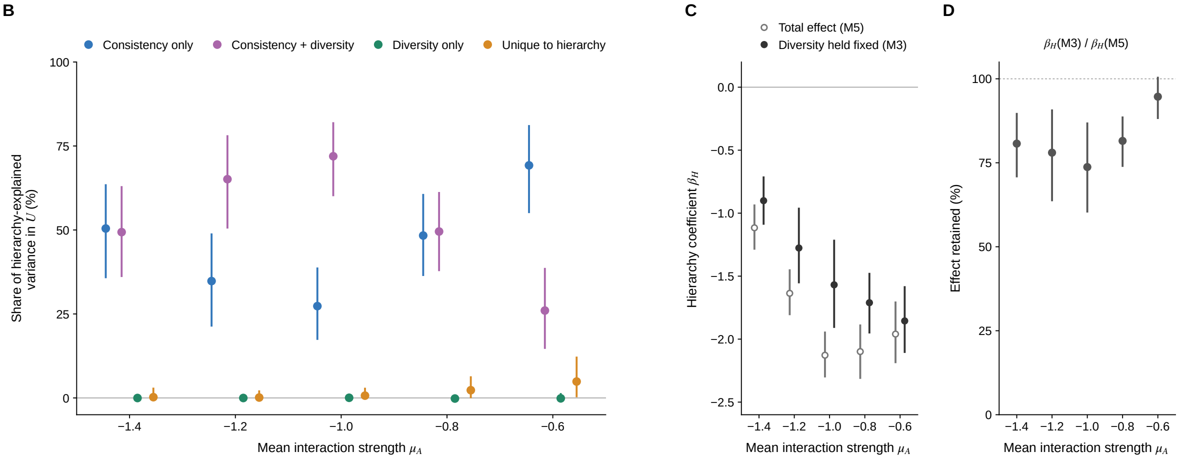

Points: original fit; bars: 95% intervals from 1,999 species-set resamples

**Supplementary Fig. 19. Diversity and pair–community consistency in hierarchy-explained compositional uncertainty.** gLV systems without Allee effects, 600 per mean interaction strength $\mu_A$ (Supplementary Methods, Section 6.1). **(A)** Linear models of composition uncertainty $U$ (Supplementary Methods, Section 8.2), fitted for each $\mu_A$ with all subsets of measured hierarchy $H_{\text{pair}}$, pair–community consistency $C$ (product score, 1% inclusion cutoff, at least four retained endpoints per pair) and diversity (richness $R$, species at relative abundance $\geq 0.001$, and Shannon diversity $S$, natural logarithm; entered together, averaged across starts); dots mark included terms and values are $R^2$. Right: $R_H^2$ (hierarchy alone, M5) and its four shares in terms of model $R^2$ values. **(B)** The four shares as percentages of $R_H^2$; “Consistency + diversity” is variance that consistency and diversity can each explain and that cannot be assigned to either; negative shares are retained. **(C)** Hierarchy coefficient $\beta_H$ without (M5) and with (M3) richness and Shannon diversity held fixed. **(D)** Retained share $\beta_H(\text{M3})/\beta_H(\text{M5})$. Points are original-data fits; bars are 95% percentile intervals from 1,999 resamples of species-set identities, each retaining all six hierarchy levels. Using imposed hierarchy $H_A$ instead of $H_{\text{pair}}$, entering diversity flexibly (cubic B-splines with six knots in $R$ and in $S$, plus $RS$), or excluding $H_A = 1$ gave retained shares of 56–95%. Because $R$, $S$ and $C$ are properties of the same endpoints as $U$, these analyses do not identify a causal pathway.

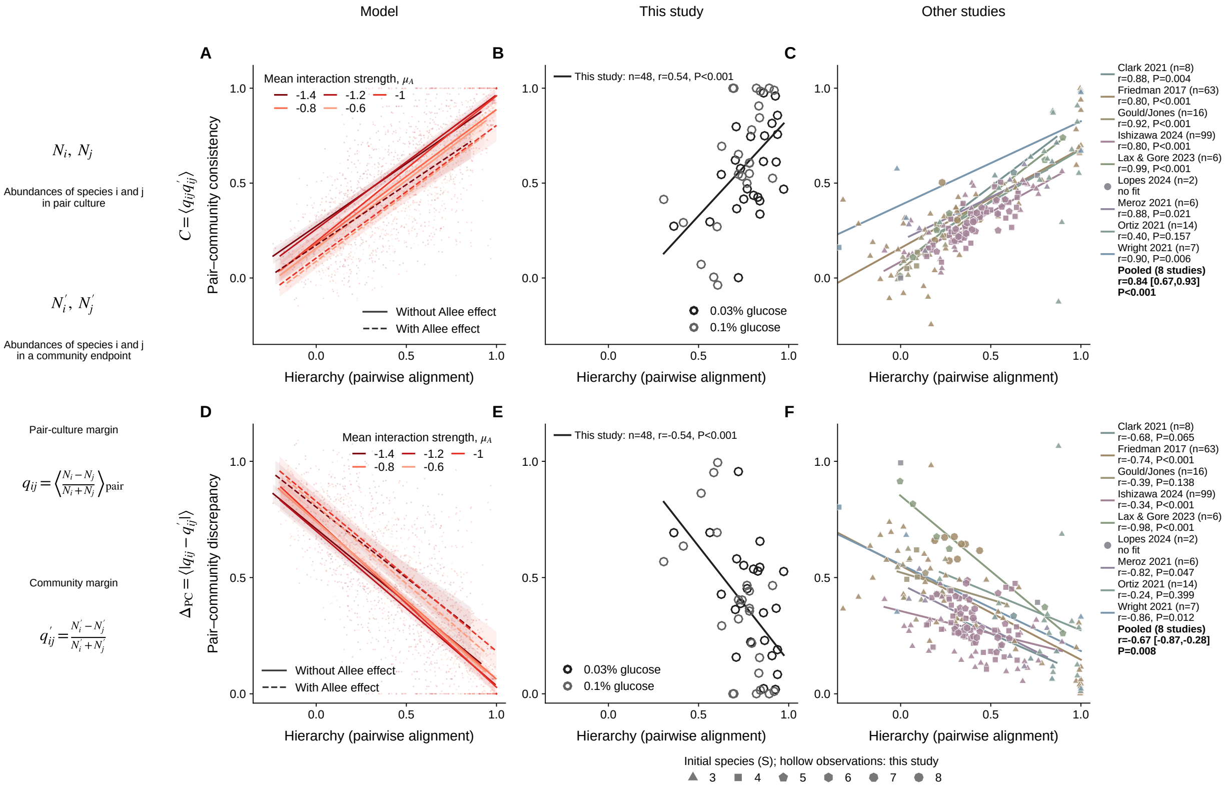

**Supplementary Fig. 20. Hierarchy-associated pair–community consistency across score definitions.** **(A–C)** Pair–community consistency, $C$: larger values indicate stronger preservation of competitive advantages. **(D–F)** Pair–community discrepancy, $\Delta_{\text{PC}}$: smaller values indicate closer agreement. Both rows use matched species sets and focal pairs at the 1% abundance cutoff; see Supplementary Methods, Section 5.4.3 for score definitions, averaging and endpoint inclusion. In the schematic, $N_i, N_j$ denote pair-culture abundances and $N_i', N_j'$ community-endpoint abundances. **(A,D)** Model species sets without ($n = 1{,}440$) and with ($n = 864$) Allee effects. Red shades denote mean interaction strength; solid and dashed lines show the respective linear fits, with species-set-clustered 95% confidence intervals. **(B,E)** Our 48 experimental species sets, with one pooled fit across glucose media. **(C,F)** The 221 literature species sets, with separate fits by study; studies with fewer than three species sets have no fit or correlation test. Marker shape denotes initial species count. Empirical statistics are Pearson correlations with nominal two-sided $P$ values; per-study tests are descriptive and not adjusted for multiplicity. Generality across systems is assessed by random-effects pooling of the eight published studies with a correlation, as in Fig. 4C (Fisher $z$; restricted maximum likelihood; modified Hartung–Knapp 95% interval): pooled $r = 0.84$ (0.67, 0.93), $P < 0.001$, for $C$ and $r = -0.67$ ($-0.87$, $-0.28$), $P = 0.008$, for $\Delta_{\text{PC}}$. All eight studies show the expected sign for both scores, although the strength of the discrepancy association varies among studies. Stronger pair–community agreement with increasing hierarchy is consistent across both definitions.

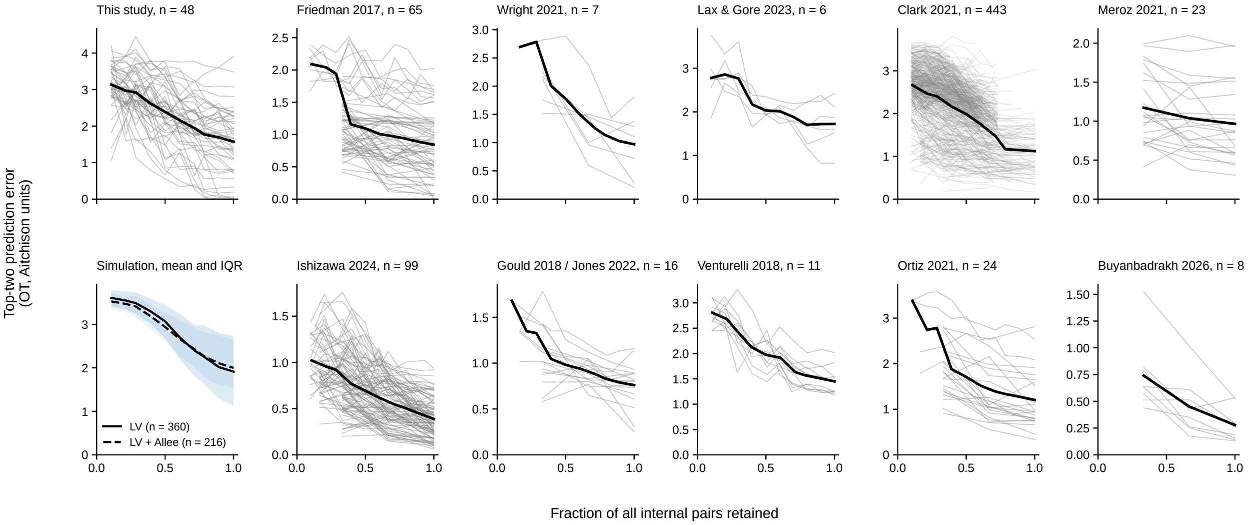

**Supplementary Fig. 21. Top-two prediction error as measured pairs are randomly removed (Aitchison OT).** The horizontal axis gives the fraction of all possible species pairs in each species set retained for prediction. The vertical axis shows the optimal-transport (OT) distance between predicted and observed endpoint compositions in Aitchison space. For each subset of measured pairs, we ranked species anew in each of 24 draws and fitted community composition using only retained pairs involving at least one of the two highest-ranked species (Supplementary Methods, Section 7.2). Gray lines show individual species sets in our experiment and ten published systems, averaged over up to five random subsets per level. Each trajectory ends at the coverage obtained with all measured pairs. This analysis includes all 443 Clark et al. species sets, including those below the 80% coverage cutoff used in Fig. 4. Black lines show means across species sets. Where coverage levels differed, we interpolated linearly within each trajectory, so the species sets contributing to the mean can vary with coverage. **Lower left:** gLV simulations without (solid, $n = 360$) and with (dashed, $n = 216$) Allee effects, sampled evenly across mean interaction strengths and imposed hierarchy levels. Shading indicates the interquartile range across simulated species sets.

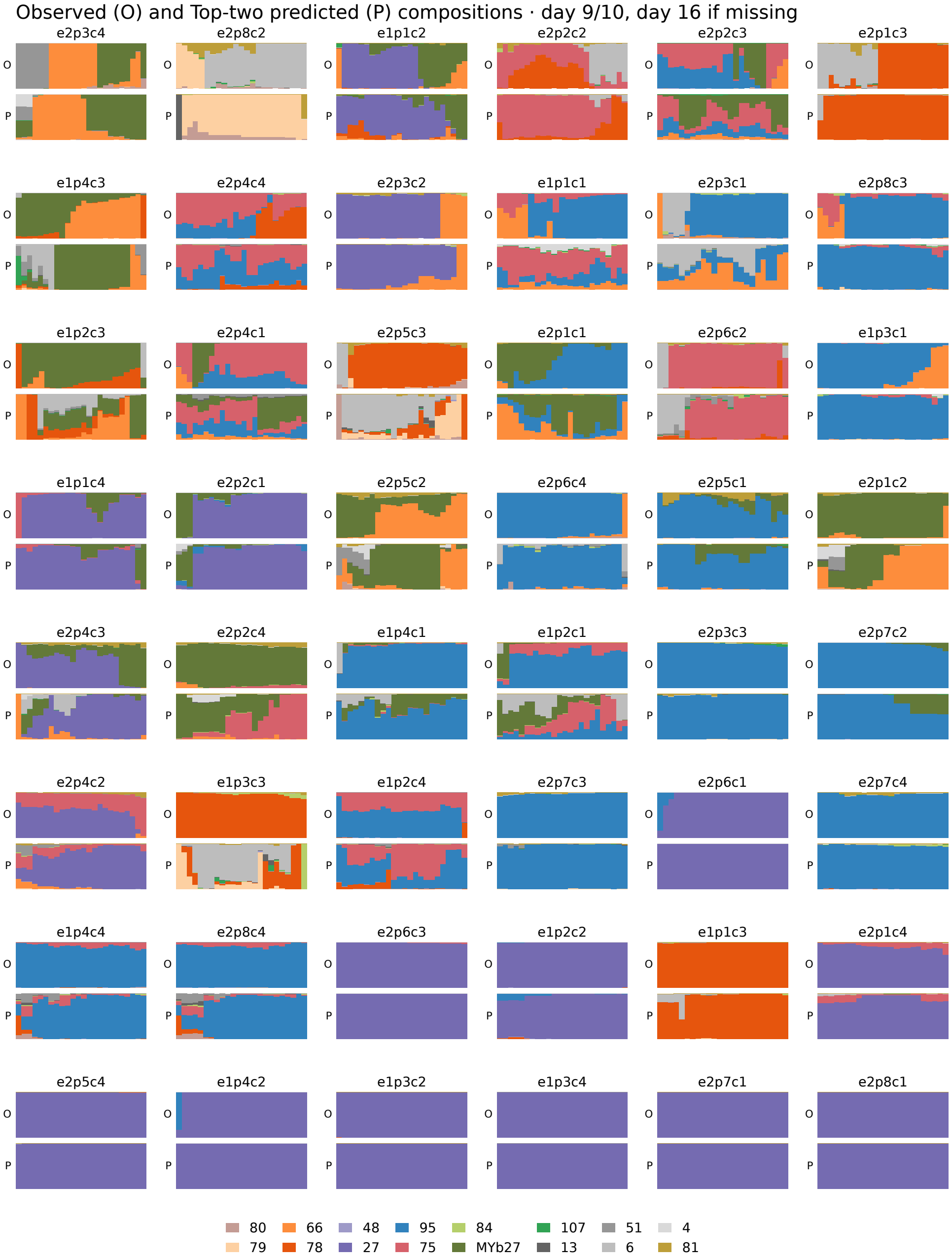

**Supplementary Fig. 22. Top-two predictions for all experimental species sets.** Each panel shows observed (O) and Top-two predicted (P) relative abundances (Supplementary Methods, Section 7.2) for one of 48 sets of eight strains, ordered by decreasing observed divergence. Colors identify strains. Each observed bar represents one culture on day 9 or 10, with day 16 used when the earlier sample was missing. Abundances are normalized over the eight community members. Each predicted row shows 24 draws from resampled pairwise outcomes on the sequencing relative abundance scale. Within each species set, we clustered observed and predicted compositions together by average linkage using Aitchison distances (abundance floor 0.001) and applied optimal leaf ordering. The two rows preserve their respective order in the joint tree. This ordering affects display only. Bars in the same position do not represent matched samples.

**A**

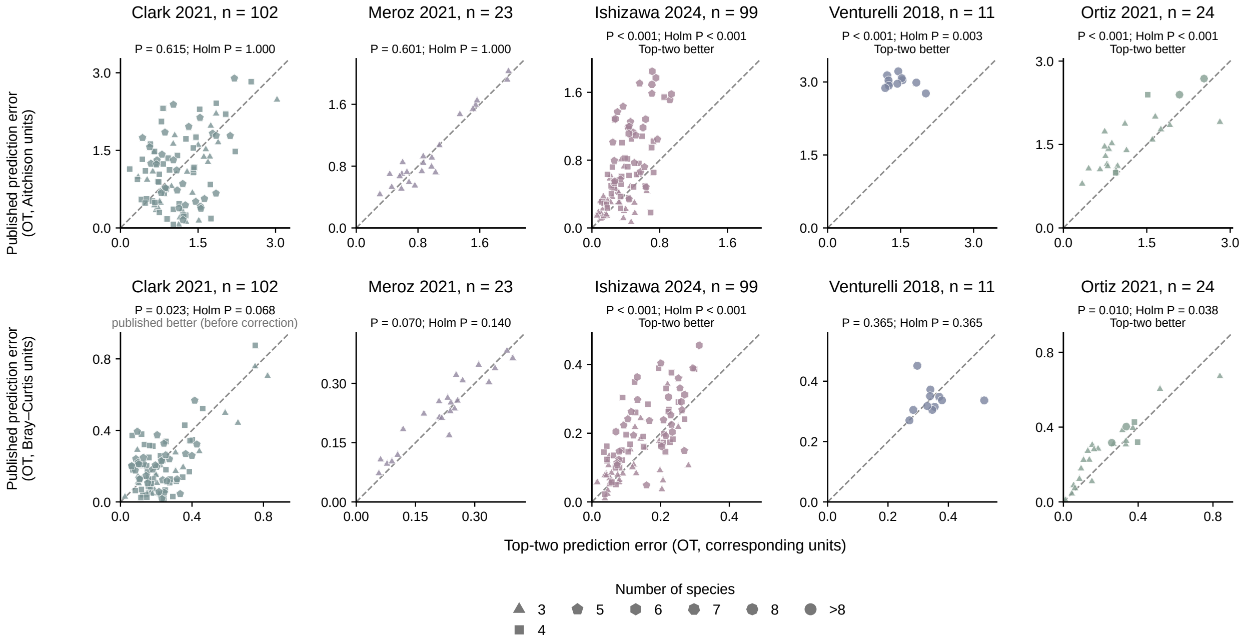

**B**

| | Top-two vs shuffled Top-two (all communities) | | | | | | Top-two vs Full-pair (communities with $\geq 4$ species) | | | | | | |
|---|---|---|---|---|---|---|---|---|---|---|---|---|---|
| System | $n$ | $\bar{E}_{\text{Top-two}}$ | $\bar{E}_{\text{shuffled}}$ | Advantage | $P$ | $P_{\text{BH}}$ | $n$ | $\bar{E}_{\text{Top-two}}$ | $\bar{E}_{\text{Full-pair}}$ | $\bar{E}_{\text{shuffled}}$ | Advantage | $P$ | $P_{\text{BH}}$ |
| **This study** | 48 | 1.57 | 3.83 | +58.9% | $7.1 \times 10^{-15}$ | – | 48 | 1.57 | 1.56 | 3.83 | −0.4% | 0.94 | – |
| Wright 2021 | 7 | 0.97 | 2.04 | +52.3% | 0.016 | 0.017 | 1 | 1.81 | 1.83 | 2.22 | +1.1% | – | – |
| Friedman 2017 | 63 | 0.85 | 1.44 | +41.1% | $4.5 \times 10^{-11}$ | $1.5 \times 10^{-10}$ | 9 | 1.66 | 1.52 | 2.18 | −6.1% | 0.020 | 0.068 |
| Lax & Gore 2023 | 6 | 1.72 | 2.94 | +41.3% | 0.031 | 0.031 | 6 | 1.72 | 1.60 | 2.94 | −4.3% | 0.094 | 0.13 |
| Meroz 2021 | 23 | 0.96 | 1.39 | +30.8% | $6.0 \times 10^{-6}$ | $1.2 \times 10^{-5}$ | 0 | identical by construction (three-species communities only) | | | | | |
| Clark 2021 | 102 | 1.14 | 2.33 | +51.2% | $2.5 \times 10^{-18}$ | $2.5 \times 10^{-17}$ | 73 | 1.11 | 1.17 | 2.46 | +2.6% | 0.077 | 0.13 |
| Ortiz 2021 | 24 | 1.20 | 2.40 | +49.8% | $3.6 \times 10^{-7}$ | $8.9 \times 10^{-7}$ | 4 | 1.77 | 1.62 | 2.81 | −5.3% | 0.38 | 0.44 |
| Ishizawa 2024 | 99 | 0.39 | 1.06 | +63.3% | $5.9 \times 10^{-18}$ | $2.9 \times 10^{-17}$ | 64 | 0.46 | 0.47 | 1.16 | +0.4% | 0.87 | 0.87 |
| Gould 2018 / Jones 2022 | 16 | 0.76 | 1.20 | +36.8% | $9.2 \times 10^{-5}$ | $1.5 \times 10^{-4}$ | 6 | 0.94 | 1.05 | 1.45 | +7.1% | 0.031 | 0.073 |
| Buyanbadrakh 2026 | 8 | 0.28 | 1.31 | +78.8% | 0.0078 | 0.0098 | 0 | identical by construction (three-species communities only) | | | | | |
| Venturelli 2018 | 11 | 1.45 | 3.40 | +57.4% | $9.8 \times 10^{-4}$ | 0.0014 | 11 | 1.45 | 1.94 | 3.40 | +14.3% | $9.8 \times 10^{-4}$ | 0.0068 |
| *Pooled (published)* | $k = 10$ | | | +50.9% (40.3, 61.4) | $1.7 \times 10^{-6}$ | | $k = 7$ | | | | +1.3% (−5.6, 8.2) | 0.66 | |

**Supplementary Fig. 23. Top-two versus published pair-based composition predictions. (A)** Top-two prediction error (horizontal axis) and published-method error (vertical axis) for the same 259 species sets: Clark, 102; Meroz, 23; Ishizawa, 99; Venturelli, 11; Ortiz, 24. Top-two, Meroz (weighted geometric means) and Ortiz (bootstrap averages of the trio rule for three species and the iterative rule for larger species sets) use pairwise endpoint fractions. Ishizawa uses absolute monoculture and pairwise endpoint abundances. Venturelli (T3) uses monoculture and pairwise time series. Clark (M1, posterior medians) fits monoculture time series and 48-h pairwise abundances and uses phylogeny to impute missing interactions. No predictor was trained on species sets of three or more species. Parameter or bootstrap uncertainty is summarized to a point prediction rather than treated as biological endpoint variability. Both methods are scored against matched observations by balanced optimal transport, with Aitchison distance above and Bray–Curtis dissimilarity below. Shapes indicate input species number. The dashed diagonal marks equal error; points above it favor Top-two. The comparison evaluates each method with its own inputs and cannot isolate the effect of adding time series. Above each panel, $P$ values are from two-sided paired Wilcoxon signed-rank tests of the error difference for each species set (exact for $n \leq 16$), shown unadjusted and Holm-adjusted across the five studies within each distance. The method with lower mean error is named when the Holm-adjusted $P < 0.05$. A grey label marks a difference significant only before multiple-comparison correction. Holm adjustment controls the family-wise error rate across the five study comparisons. In the

Ortiz dataset, Top-two had lower mean error for both distances (Holm-adjusted $P < 0.001$ for Aitchison and $P = 0.038$ for Bray–Curtis). Errors of the two methods were correlated across species sets in four of the five studies (Pearson $r$ for Aitchison and Bray–Curtis distance: Clark 0.38 and 0.66, Meroz 0.96 and 0.94, Ishizawa 0.63 and 0.66, Ortiz 0.79 and 0.92), but not for Venturelli ($-0.34$ and 0.04; $n = 11$), indicating community-specific limits of predictability shared across methods; these correlations are descriptive. **(B)** Per-system statistics for Fig. 4A: mean Aitchison optimal-transport errors ($\bar{E}$) over the species sets in each comparison, Top-two's advantage as a percentage of the shuffled-Top-two error (Supplementary Methods, Section 8.5; positive favours Top-two), two-sided paired Wilcoxon signed-rank $P$, and Benjamini–Hochberg-adjusted $P$ ($P_{\mathrm{BH}}$) across the ten published systems within each comparison; our experiment is reported unadjusted. The Full-pair comparison uses species sets with at least four species, because with three species the two predictions are identical; Wright has one such species set and is neither tested nor pooled. Pooled rows are the random-effects estimates reported in Fig. 4A ($k$ systems, Supplementary Methods, Section 9.4).

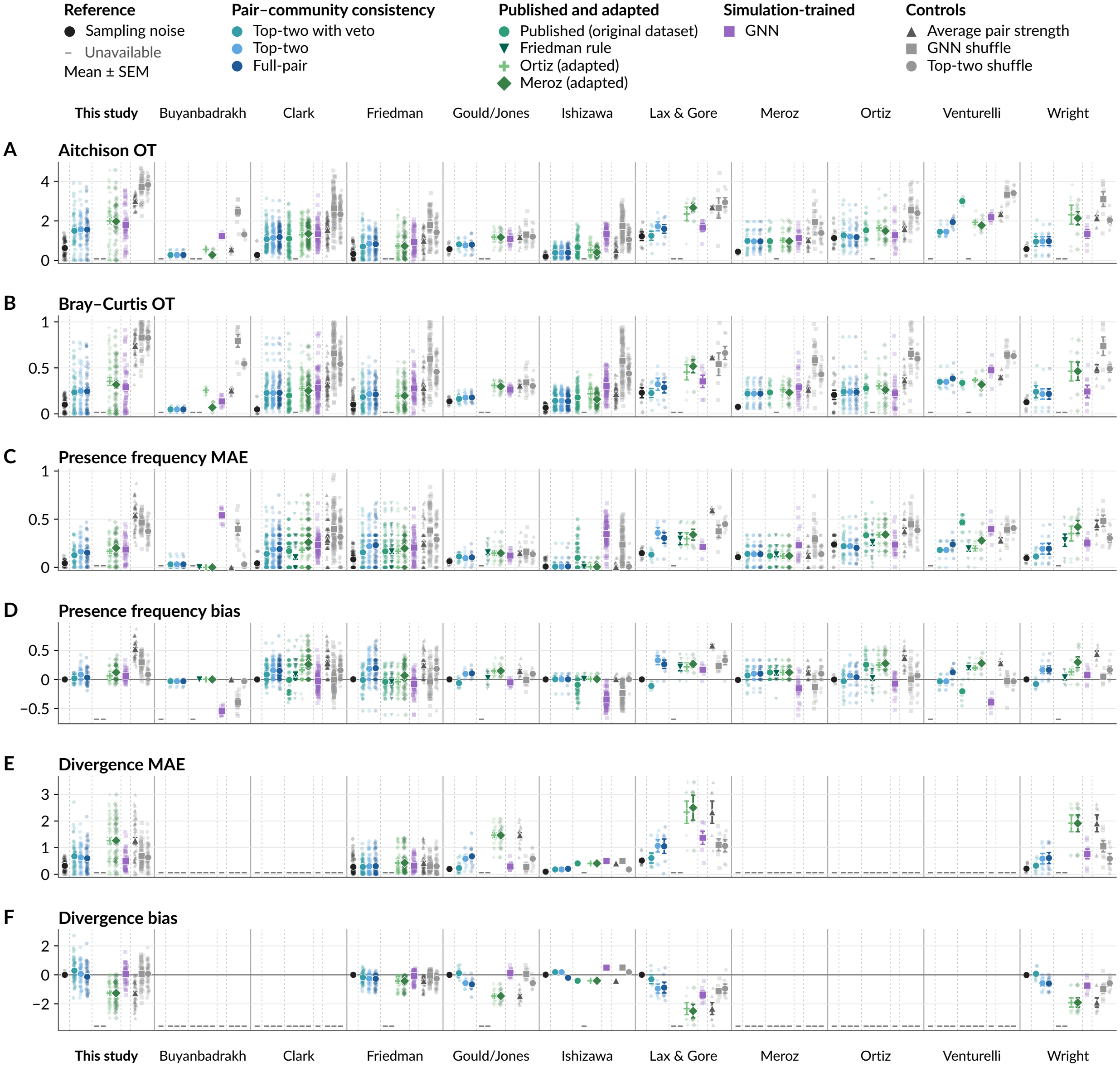

**Supplementary Fig. 24. Predicting community composition, species presence and divergence.** **(A, B)** Optimal transport distances between predicted and observed compositions using Aitchison distance (A) or Bray–Curtis dissimilarity (B). **(C, D)** Mean absolute error (MAE) and signed bias in the frequency with which each species reached at least 1% relative abundance. **(E, F)** MAE and signed bias in divergence. Positive bias indicates overprediction. Shuffling species labels across all Top-two predictions for a community preserves divergence exactly, so the Top-two shuffle provides no independent baseline in E–F. Small points represent species sets and large symbols show means ± SEM where estimable. Dashes indicate unavailable comparisons. A–D cover up to 409 species sets. Published predictors were evaluated on their original datasets. The adapted Ortiz and Meroz rules (Supplementary Methods, Section 7.4) used available pairs across studies and yielded predictions for 408 and 406 species sets, respectively. E–F include the 143 also evaluated in Fig. 4D (48 here and 95 published). The two Lopes species sets in Fig. 4D fall below the composition benchmark's 80% pair coverage threshold (6 of 15 pairs measured). Comparisons are descriptive and coverage varies by method (Supplementary Methods, Section 8).

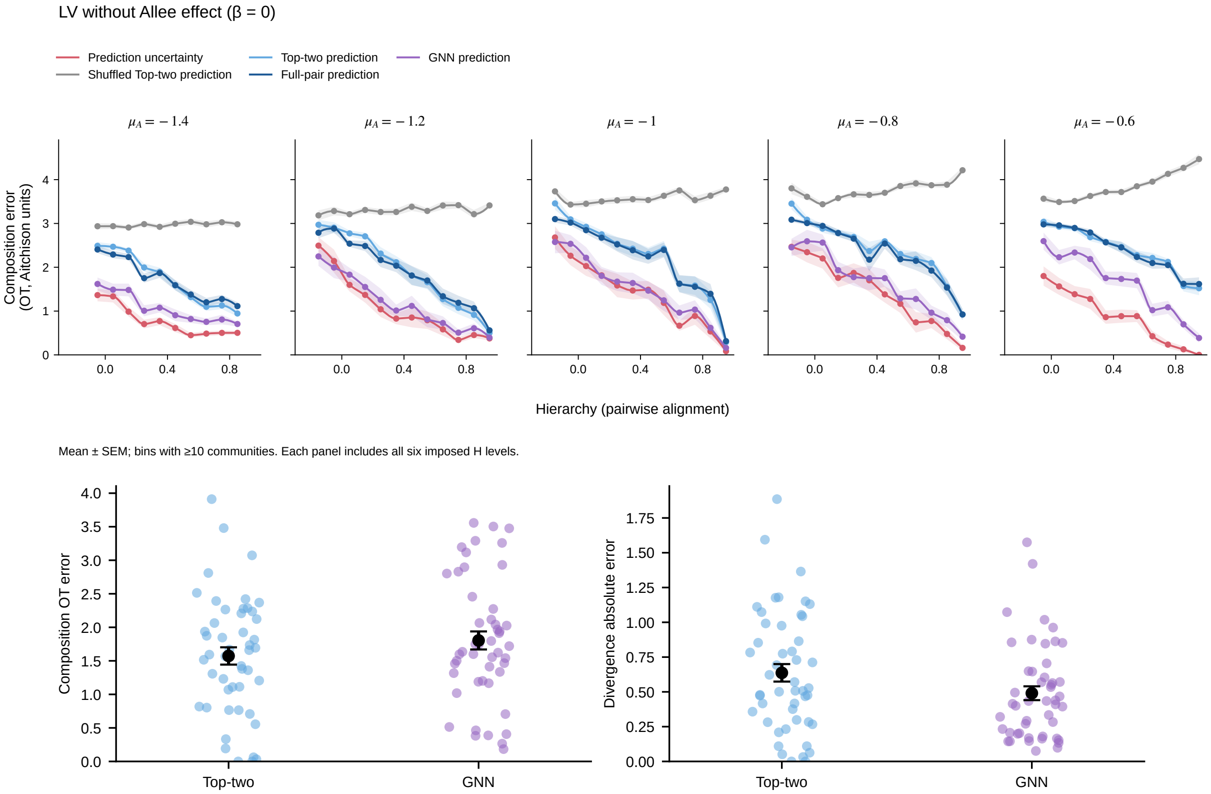

**Supplementary Fig. 25. Prediction methods, simulation uncertainty and experimental transfer.** **Upper panels:** gLV simulations without Allee effects, separated by mean interaction strength. The 1,440 systems comprise 48 species sets in each of five interaction-strength and six imposed-hierarchy conditions. Curves compare composition uncertainty, Top-two, Full-pair, the graph neural network (Supplementary Methods, Section 7.5) and shuffled Top-two predictions. Top-two and Full-pair fit measured pair fractions directly, including zeros and ones (Supplementary Methods, Section 7.2). Errors are balanced optimal-transport distances in Aitchison space. The shuffled control permutes species labels of an entire predicted endpoint distribution. The horizontal axis is measured hierarchy, grouped into bins of width 0.1; bins containing fewer than ten systems are omitted. Points and shading give means and standard errors within each strength and bin. The GNN uses held-out species sets. In Fig. 4B, supported bin means are averaged equally across interaction strengths, and shading spans their minimum and maximum. Separating interaction strengths shows whether the hierarchy trend persists within a fixed generating regime. **Lower panels:** Transfer of the same selected GNN to 48 experimental species sets, compared with Top-two prediction. Points show errors for individual species sets; black markers and bars show means and standard errors. GNN errors average five separately scored simulation-trained fold models; experimental outcomes were not used for fitting or selection. Mean composition OT errors are 1.80 (GNN) and 1.57 (Top-two); mean absolute divergence errors are 0.49 and 0.64, respectively.

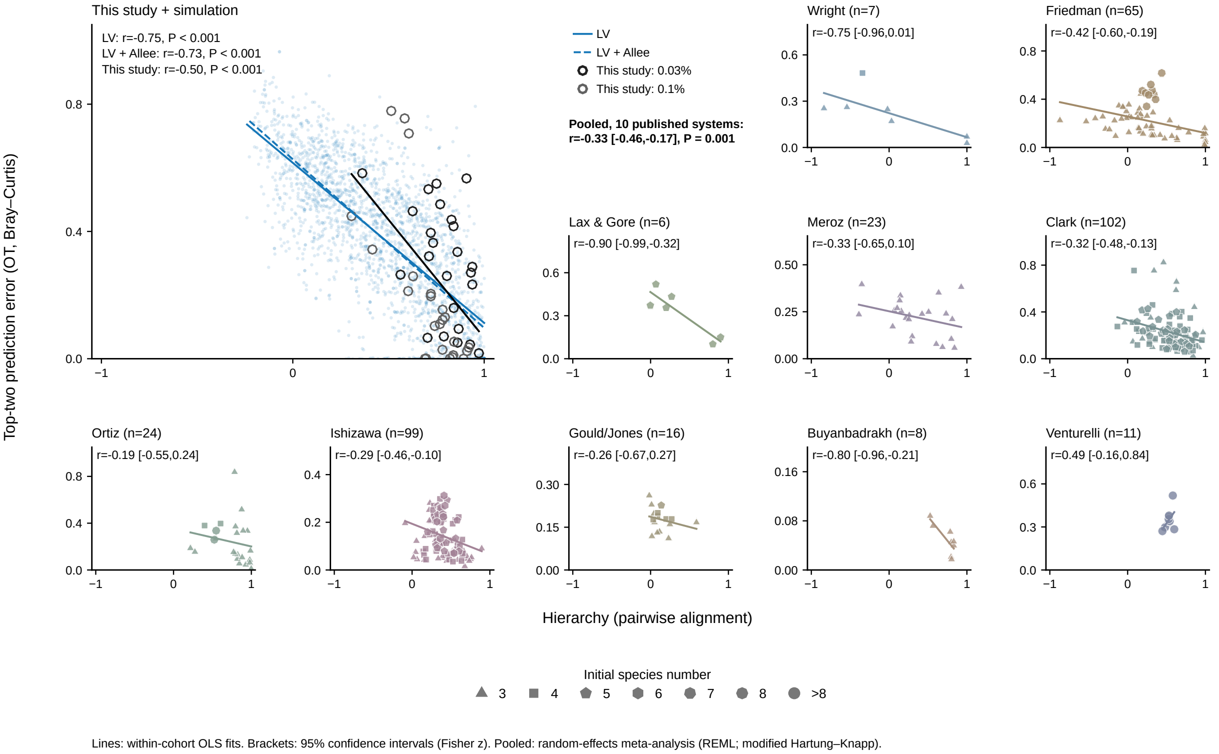

**Supplementary Fig. 26. Hierarchy and Top-two composition-prediction error measured with Bray–Curtis dissimilarity.** Hierarchy versus Top-two prediction error using balanced optimal transport (Supplementary Methods, Section 8.1) with Bray–Curtis dissimilarity between relative compositions. The same 2,713 species sets as Fig. 4C are included: 1,440 gLV systems, 864 with Allee effects, 48 from this study and 361 from ten literature systems. The large panel combines simulations with hollow markers for this study; separate least-squares fits describe gLV, gLV with Allee effects and this study, annotated with Pearson $r$ and two-sided $P$. Smaller panels show the ten published systems, ordered by within-system hierarchy SD as in Fig. 4C, with Pearson $r$ and Fisher-transformed 95% confidence intervals; the key cell gives their random-effects pooled correlation, computed as in Fig. 4C. Shapes identify input species number. Per-system $P$ values, with Benjamini–Hochberg adjustment, are given in Supplementary Fig. 27E. The comparison checks whether the hierarchy relationship depends on the compositional distance measure; panel-specific vertical scales preserve visibility.

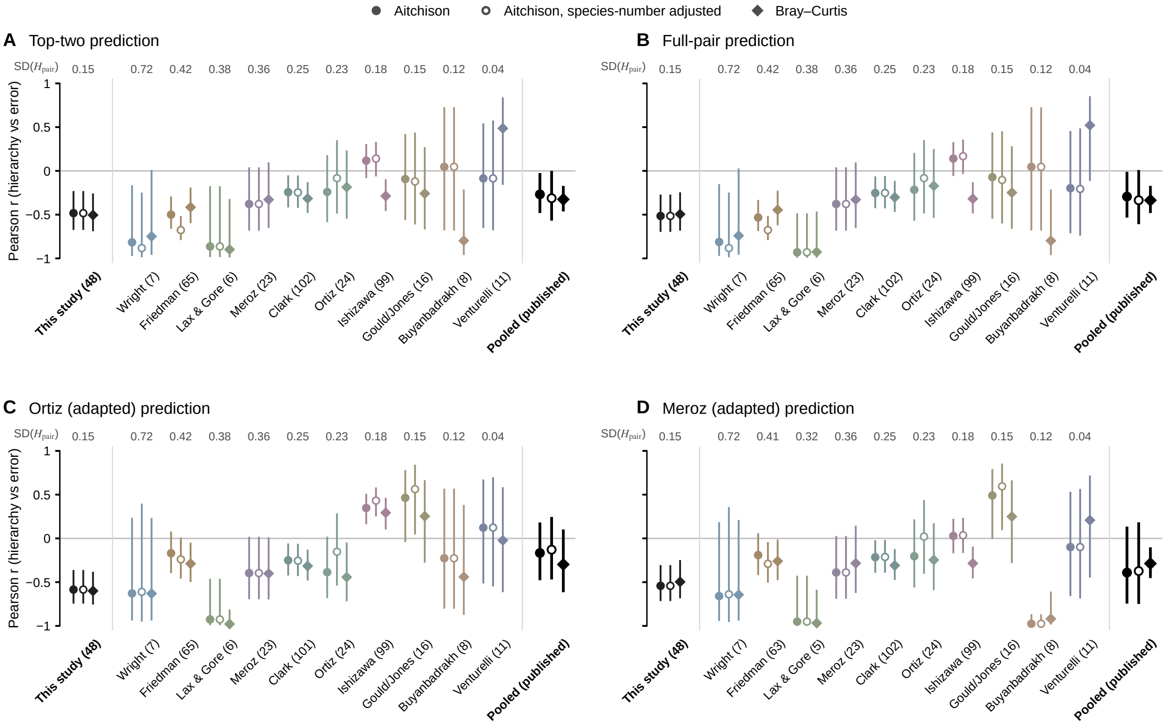

**E**

| | | | | Coexistence | | Aitchison OT | | | Aitchison OT, adjusted | | | Bray–Curtis OT | | |
|---|---|---|---|---|---|---|---|---|---|---|---|---|---|---|
| System | $n$ | Species | SD($H_{\text{pair}}$) | 0.1% | 1% | $r$ | $P$ | $P_{\text{BH}}$ | $r$ | $P$ | $P_{\text{BH}}$ | $r$ | $P$ | $P_{\text{BH}}$ |
| **This study** | 48 | 8 | 0.15 | 0.43 | 0.31 | −0.48 | $5.1 \times 10^{-4}$ | – | −0.48 | $5.1 \times 10^{-4}$ | – | −0.50 | $2.5 \times 10^{-4}$ | – |
| Wright | 7 | 3–4 | 0.72 | 0.31 | 0.24 | −0.82 | 0.025 | 0.066 | −0.88 | 0.020 | 0.066 | −0.75 | 0.053 | 0.088 |
| Friedman | 65 | 3–8 | 0.42 | 0.73 | 0.71 | −0.50 | $2.2 \times 10^{-5}$ | $2.2 \times 10^{-4}$ | −0.68 | $1.2 \times 10^{-9}$ | $1.2 \times 10^{-8}$ | −0.42 | $5.8 \times 10^{-4}$ | 0.0058 |
| Lax & Gore | 6 | 5 | 0.38 | 0.18 | 0.18 | −0.86 | 0.027 | 0.066 | −0.86 | 0.027 | 0.066 | −0.90 | 0.015 | 0.035 |
| Meroz | 23 | 3 | 0.36 | 0.98 | 0.95 | −0.38 | 0.075 | 0.15 | −0.38 | 0.075 | 0.15 | −0.33 | 0.13 | 0.16 |
| Clark | 102 | 3–5 | 0.25 | 0.92 | 0.81 | −0.24 | 0.014 | 0.066 | −0.25 | 0.013 | 0.066 | −0.32 | 0.0012 | 0.0062 |
| Ortiz | 24 | 3–8 | 0.23 | 0.56 | 0.53 | −0.24 | 0.26 | 0.37 | −0.08 | 0.71 | 0.89 | −0.19 | 0.38 | 0.38 |
| Ishizawa | 99 | 3–7 | 0.18 | 1.00 | 1.00 | 0.12 | 0.25 | 0.37 | 0.14 | 0.17 | 0.29 | −0.29 | 0.0040 | 0.013 |
| Gould/Jones | 16 | 3–5 | 0.15 | 0.77 | 0.77 | −0.09 | 0.73 | 0.89 | −0.12 | 0.68 | 0.89 | −0.26 | 0.33 | 0.37 |
| Buyanbadrakh | 8 | 3 | 0.12 | 1.00 | 1.00 | 0.05 | 0.91 | 0.91 | 0.05 | 0.91 | 0.91 | −0.80 | 0.018 | 0.035 |
| Venturelli | 11 | 11–12 | 0.04 | 1.00 | 0.97 | −0.09 | 0.80 | 0.89 | −0.09 | 0.81 | 0.90 | 0.49 | 0.13 | 0.16 |
| *Pooled (published)* | | | | | | −0.27 | 0.034 | | −0.31 | 0.050 | | −0.33 | 0.0012 | |

**Supplementary Fig. 27. Sensitivity of hierarchy–prediction-error associations to the error measure and prediction method.** **(A–D)** Pearson $r$ (95% CI) between hierarchy and composition error for Top-two (409 species sets), Full-pair (409), adapted Ortiz (408) and adapted Meroz (406). Systems follow Fig. 4C, with hierarchy SD above and sample size in parentheses. Filled circles show Aitchison optimal transport (OT), open circles Aitchison OT after centring hierarchy and error within each species number, and diamonds Bray–Curtis OT. We pooled ten published systems on the Fisher scale (Supplementary Methods, Section 9.4), using variance $1/(n-K-2)$ for adjusted correlations with $K$ species-number groups. **(E)** Statistics for A. Species gives input species numbers. Coexistence is the fraction of nonempty pair endpoints at which both species reached the indicated relative abundance, averaged over measured pairs within each set and then over sets. We adjusted two-sided $P$ values by Benjamini–Hochberg ($P_{\text{BH}}$) across published systems per measure. This study is unadjusted. Shared species and pairs limit independence. Gould/Jones represents one fly dataset.

The four published systems with the weakest correlations between hierarchy and Top-two error (Aitchison OT) also showed the least variation in hierarchy and frequent pairwise coexistence. Coexistence may lower Aitchison OT errors by reducing mismatches in species presence, which can produce large differences in log abundance ratios. This may help explain why three of the four correlations became more negative with Bray–Curtis OT, which measures absolute differences in relative abundance.

**A**

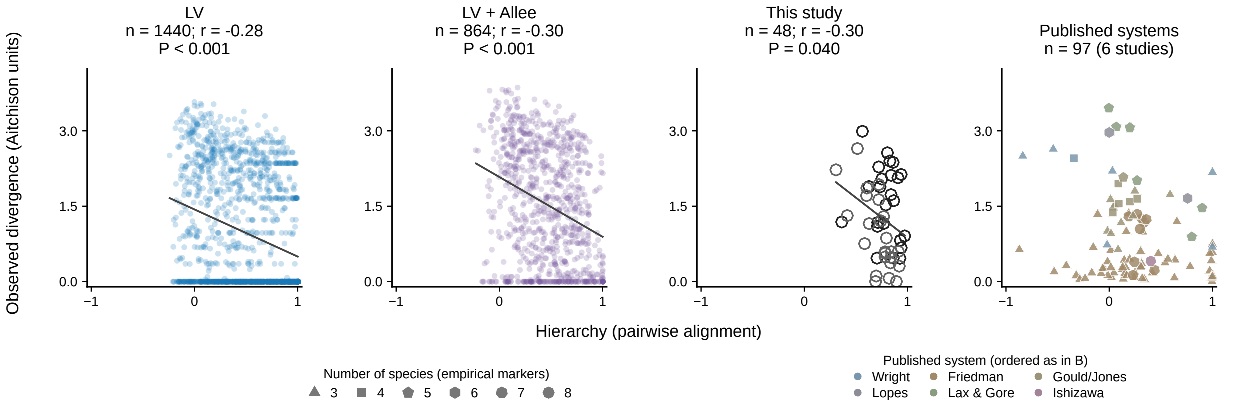

**B** Exploratory per-system statistics: only 4 published systems, loosely matched divergence definitions

| System | $n$ | Species | SD($H_{\text{pair}}$) | $r$ (95% CI) |
|---|---|---|---|---|
| **This study** | 48 | 8 | 0.15 | −0.30 (−0.54, −0.01) |
| Wright | 7 | 3–4 | 0.72 | −0.55 (−0.92, 0.34) |
| Lopes | 2 | 6 | 0.54 | – |
| Friedman | 65 | 3–8 | 0.42 | −0.03 (−0.28, 0.21) |
| Lax & Gore | 6 | 5 | 0.38 | −0.92 (−0.99, −0.44) |
| Gould/Jones | 16 | 3–5 | 0.15 | 0.37 (−0.16, 0.73) |
| Ishizawa | 1 | 7 | – | – |
| *Pooled (published, $k = 4$)* | | | | −0.33 (−0.93, 0.74) |

**Supplementary Fig. 28. Observed community divergence versus hierarchy.** **(A)** Observed divergence (Supplementary Methods, Section 5.5) versus hierarchy for gLV systems (1,440), gLV systems with Allee effects (864), this study (48) and six published systems (97 species sets); all 2,449 species sets from Fig. 4D/E are shown on common axes. Lines are least-squares fits, annotated with Pearson $r$ and nominal two-sided $P$; this-study observations pool both glucose media. Published systems are colored by study and not fitted together, because combining them mixes within- and between-study variation. **(B)** Exploratory per-system Pearson $r$ with Fisher-transformed 95% confidence intervals, ordered by SD($H_{\text{pair}}$) as in Fig. 4C; $r$ is not estimated for systems with fewer than three species sets. The pooled row is a random-effects estimate across the four published systems with an estimate, computed as in Fig. 4C; with so few systems no test is reported. Literature inclusion required repeated endpoints under matched conditions, but divergence is not measured identically across published systems: Gould/Jones measures endpoint spread between host flies rather than divergence across initial compositions, and Lopes has partial pair-network coverage. The pooled row is therefore exploratory and should not be read as evidence of a general association.

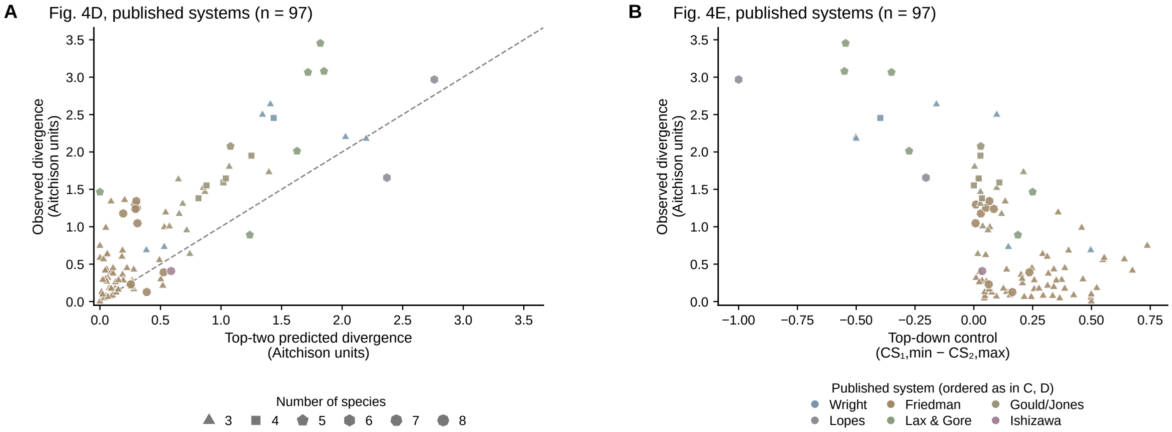

Exploratory per-system statistics: only 4 published systems, loosely matched divergence definitions

**C** Fig. 4D (panel A)

| System | $n$ | Species | $r$ (95% CI) |
|---|---|---|---|
| **This study** | 48 | 8 | 0.50 (0.25, 0.69) |
| Wright | 7 | 3–4 | 0.77 (0.05, 0.96) |
| Lopes | 2 | 6 | – |
| Friedman | 65 | 3–8 | 0.36 (0.13, 0.56) |
| Lax & Gore | 6 | 5 | 0.66 (−0.32, 0.96) |
| Gould/Jones | 16 | 3–5 | 0.72 (0.35, 0.90) |
| Ishizawa | 1 | 7 | – |

**D** Fig. 4E (panel B)

| System | $n$ | Species | $r$ (95% CI) |
|---|---|---|---|
| **This study** | 48 | 8 | −0.48 (−0.67, −0.23) |
| Wright | 7 | 3–4 | −0.70 (−0.95, 0.12) |
| Lopes | 2 | 6 | – |
| Friedman | 65 | 3–8 | −0.16 (−0.39, 0.09) |
| Lax & Gore | 6 | 5 | −0.93 (−0.99, −0.48) |
| Gould/Jones | 16 | 3–5 | 0.04 (−0.47, 0.52) |
| Ishizawa | 1 | 7 | – |

**Supplementary Fig. 29. Fig. 4D and 4E for published systems, with exploratory per-system statistics.** **(A)** Observed versus Top-two predicted divergence (Fig. 4D) and **(B)** observed divergence versus top-down control (Fig. 4E and Supplementary Methods, Section 5.4.4) for the 97 species sets from six published systems; the dashed line in A is the identity. Colors identify systems and shapes the input species number. **(C, D)** Exploratory Pearson $r$ with Fisher-transformed 95% confidence intervals for A and B, with this study for reference; systems are ordered as in Supplementary Fig. 28B, and $r$ is not estimated for systems with fewer than three species sets. These comparisons are exploratory because only four of the six published systems had enough species sets to estimate a correlation and the studies measured divergence differently. For example, Gould/Jones measured variation among individual host flies, whereas other studies measured divergence across initial community compositions. We therefore report correlations separately for each system without pooling them. Lopes also had incomplete pairwise interaction data.

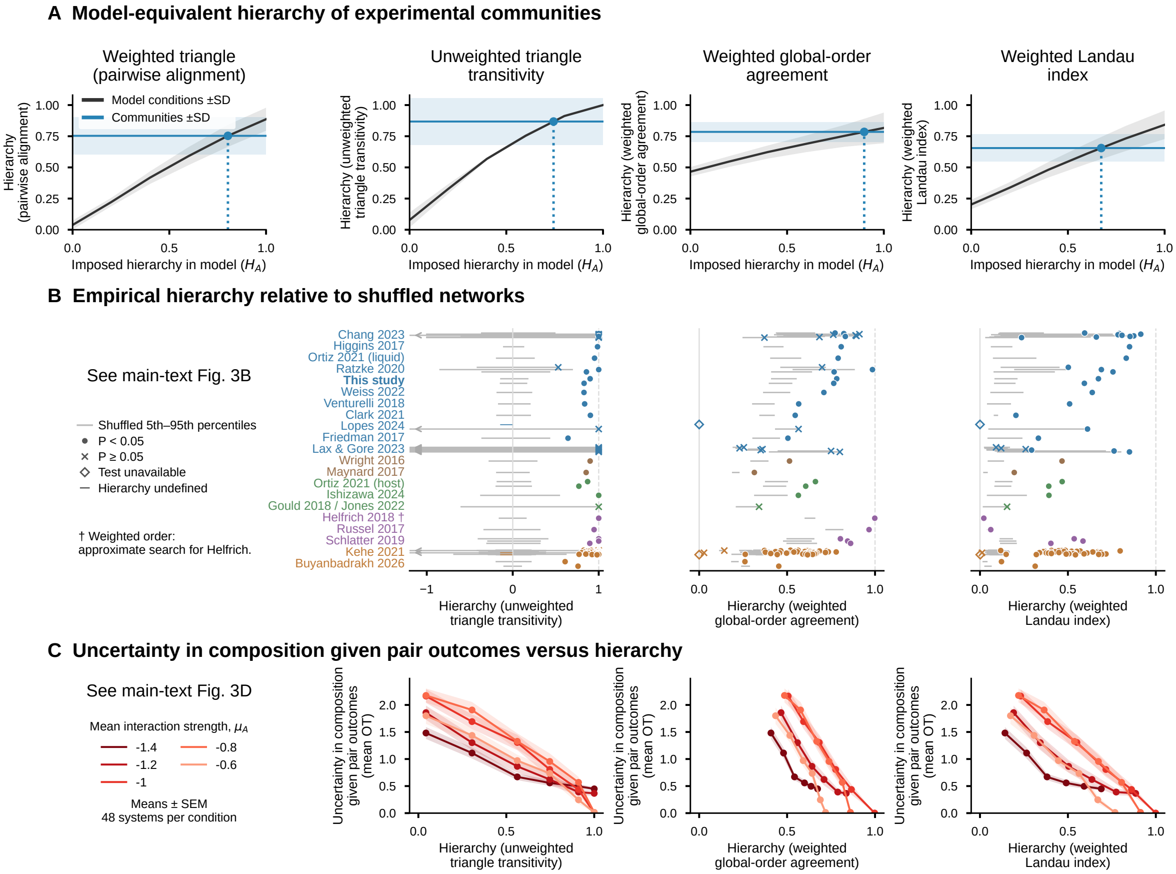

**Supplementary Fig. 30. Robustness of results to alternative hierarchy measures.** We tested whether empirical hierarchy and its association with uncertainty in model community composition given pair outcomes were robust to the choice of hierarchy measure. The first column shows weighted triangle transitivity, termed *pairwise alignment* and used throughout the main text. The other columns show unweighted triangle transitivity, weighted global-order agreement and the weighted Landau index. These measures are defined in Supplementary Methods, Section 5.4.2. **(A)** Experimental hierarchy compared with imposed model hierarchy $H_A$. Black curves average seven model conditions equally (five interaction strengths without an Allee effect and two with an Allee effect; 48 systems per condition at each $H_A$); grey bands show $\pm 1$ SD among conditions. Blue lines and bands show the mean $\pm 1$ SD across our 48 experimental species sets. Dotted guides mark where the model mean matches the experimental mean; these are model-based equivalents. **(B)** The 81 empirical networks in Fig. 3B, evaluated against 1,999 shuffled networks for each metric. Grey intervals show the 5th–95th percentiles; circles and crosses indicate one-sided, plus-one-corrected $p < 0.05$ and $p \geq 0.05$, respectively (nominal per-network tests, without multiplicity correction). Open diamonds indicate an unavailable test, and dashes an undefined hierarchy score. Left arrows mark intervals extending beyond the axis. Helfrich's shuffled weighted-order intervals use a 16-start approximate search; its observed score and permutation significance are exact. **(C)** Uncertainty in composition given pair outcomes in 1,440 analytically tractable gLV systems without an Allee effect. Each curve connects six imposed-hierarchy conditions at one mean interaction strength $\mu_A$; points and bands show means $\pm 1$ SEM across 48 systems per condition. Both hierarchy and uncertainty are averaged within each condition. Uncertainty uses the same mean-OT definition as Fig. 3D. The first-column placeholders refer to the main-text survey and uncertainty panels.

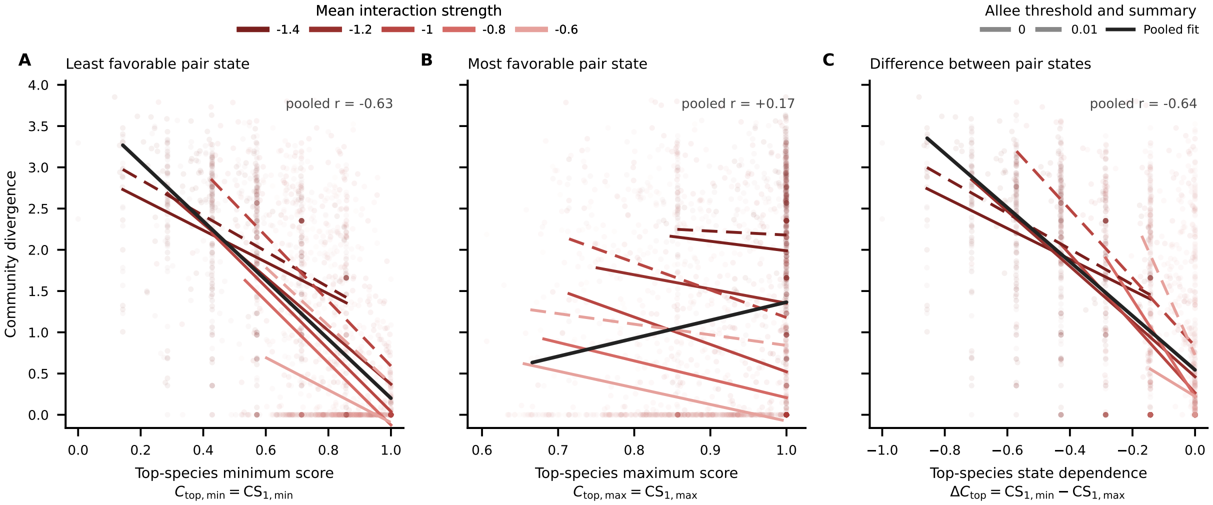

**Supplementary Fig. 31. Sensitivity of community divergence to alternative top-species scores.** Community divergence versus **(A)** top-species minimum score, **(B)** top-species maximum score and **(C)** top-species state dependence (A minus B). We ranked species by mean competition score. Both scores in C refer to the top-ranked species. Top-down control ($T$) instead subtracts the runner-up's maximum score (Supplementary Methods, Section 5.4.4). Each parameter combination contributes 48 species sets. Solid lines denote simulations without Allee effects; dashed lines denote simulations with median Allee threshold 0.01. Colors identify mean interaction strength, and hierarchy levels are pooled within each fitted line. The black line pools all displayed simulated systems across parameter conditions; labels give its Pearson correlation (no tests). These comparisons test whether a leading competitor's weakest performance or its state dependence accounts for the relationship with community divergence.

**A**

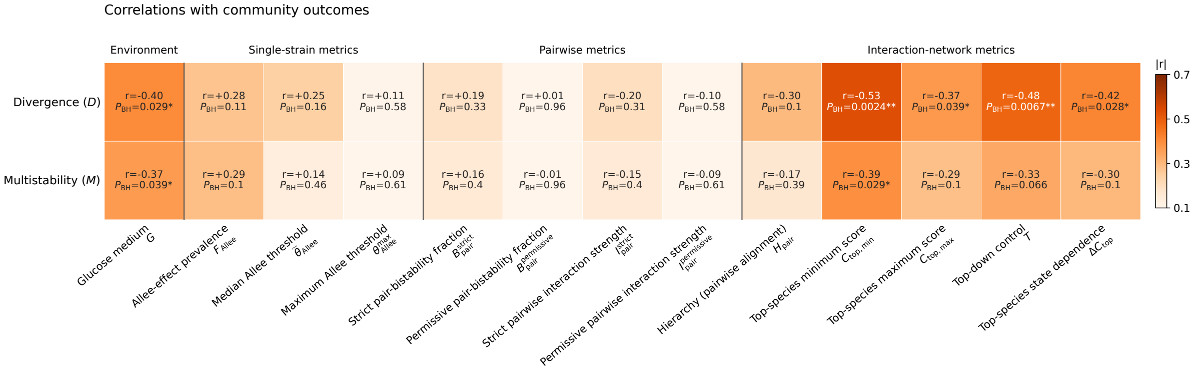

**B**

| | Divergence ($D$) | | | Multistability ($M$) | | |
|---|---|---|---|---|---|---|
| Predictor | $r$ | $P$ | $P_{\mathrm{BH}}$ | $r$ | $P$ | $P_{\mathrm{BH}}$ |
| $G^{\dagger}$ | −0.40 | 0.0045 | 0.029 | −0.37 | 0.010 | 0.039 |
| $F_{\mathrm{Allee}}{}^{\dagger}$ | +0.28 | 0.056 | 0.11 | +0.29 | 0.047 | 0.10 |
| $\widetilde{\theta}_{\mathrm{Allee}}$ | +0.25 | 0.088 | 0.16 | +0.14 | 0.36 | 0.46 |
| $\theta_{\mathrm{Allee}}^{\mathrm{max}}$ | +0.11 | 0.47 | 0.58 | +0.09 | 0.56 | 0.61 |
| $B_{\mathrm{pair}}^{\mathrm{strict}\dagger}$ | +0.19 | 0.21 | 0.33 | +0.16 | 0.29 | 0.40 |
| $B_{\mathrm{pair}}^{\mathrm{permissive}}$ | +0.01 | 0.95 | 0.96 | −0.01 | 0.96 | 0.96 |
| $I_{\mathrm{pair}}^{\mathrm{strict}}$ | −0.20 | 0.18 | 0.31 | −0.15 | 0.30 | 0.40 |
| $I_{\mathrm{pair}}^{\mathrm{permissive}}$ | −0.10 | 0.49 | 0.58 | −0.09 | 0.56 | 0.61 |
| $H_{\mathrm{pair}}$ | −0.30 | 0.040 | 0.10 | −0.17 | 0.25 | 0.39 |
| $C_{\mathrm{top,min}}$ | −0.53 | $9.2 \times 10^{-5}$ | 0.0024 | −0.39 | 0.0055 | 0.029 |
| $C_{\mathrm{top,max}}$ | −0.37 | 0.0089 | 0.039 | −0.29 | 0.048 | 0.10 |
| $T^{\dagger}$ | −0.48 | $5.2 \times 10^{-4}$ | 0.0067 | −0.33 | 0.020 | 0.066 |
| $\Delta C_{\mathrm{top}}$ | −0.42 | 0.0032 | 0.028 | −0.30 | 0.036 | 0.10 |

| Arrow | Partial assoc. | Support | Retained | Strength (90% interval) |
|---|---|---|---|---|
| Medium → Allee fraction | −0.81 | 1.00 | yes | 0.63 (0.52, 0.75) |
| Medium → Pair bistability | −0.17 | 0.32 | no | – |
| Medium → Top-down control | +0.26 | 0.52 | yes | 0.23 (0.08, 0.41) |
| Medium → Divergence | −0.18 | 0.38 | no | – |
| Medium → Multistability | −0.08 | 0.17 | no | – |
| Allee fraction → Pair bistability | −0.16 | 0.33 | no | – |
| Allee fraction → Top-down control | −0.04 | 0.16 | no | – |
| Pair bistability → Top-down control | −0.32 | 0.71 | yes | 0.16 (0.01, 0.37) |
| Allee fraction → Divergence | −0.04 | 0.14 | no | – |
| Allee fraction → Multistability | +0.08 | 0.16 | no | – |
| Pair bistability → Divergence | +0.10 | 0.21 | no | – |
| Pair bistability → Multistability | +0.15 | 0.28 | no | – |
| Top-down control → Divergence | −0.31 | 0.65 | yes | 0.27 (0.08, 0.43) |
| Top-down control → Multistability | −0.32 | 0.66 | yes | 0.18 (0.02, 0.38) |

**Supplementary Fig. 32. Correlations of environment, single-strain, pairwise and interaction-network metrics with community outcomes.** **(A)** Pearson correlations across 48 experimental species sets between predictors (columns) and divergence ($D$) or multistability ($M$) (rows). Column headings group predictors as environment, single-strain metrics, pairwise metrics and interaction-network metrics. The predictors include glucose medium, Allee-effect prevalence and thresholds, strict and permissive pair-bistability fractions and interaction strengths (coexistence threshold 0.001), hierarchy (pairwise alignment), top-down control ($T$), and the top-species minimum score, maximum score and state dependence shown in Supplementary Fig. 31. Ecological predictor names and symbols follow Supplementary Table 3. Glucose medium is coded as 0 for 0.03% and 1 for 0.1% glucose. Allee thresholds are transformed as $\log_{10}(1 + \text{threshold})$ before comparison. Cell color shows absolute correlation, while the printed coefficient gives its direction. Cells also report Benjamini–Hochberg-adjusted $P$ ($P_{\mathrm{BH}}$) across all 26 correlations; stars indicate $P_{\mathrm{BH}} < 0.05$, $< 0.01$ and $< 0.001$. The screen compares marginal associations; it does not adjust for correlations among predictors. **(B)** Statistics for Fig. 4F. Left: all 26 correlations of panel A, with two-sided $P$ and $P_{\mathrm{BH}}$ (one Benjamini–Hochberg family across the 26 tests); daggers mark the eight shown in Fig. 4F, whose stars use the same $P_{\mathrm{BH}}$. Predictor symbols as in A. Right: candidate arrows of the Fig. 4F graph. Partial association: signed rank association between source and target conditional on the target's other candidate parents, in the full data (Supplementary Methods, Section 10.3). Support: fraction of 1,000 bootstrap resamples with $p < 0.1$; arrows with support of at least 0.5 were retained, and the others are dotted in Fig. 4F. Strength: arrow strength of retained arrows on standardized data, with the 5th–95th percentiles of 100 refits; these are the values shown in Fig. 4F.

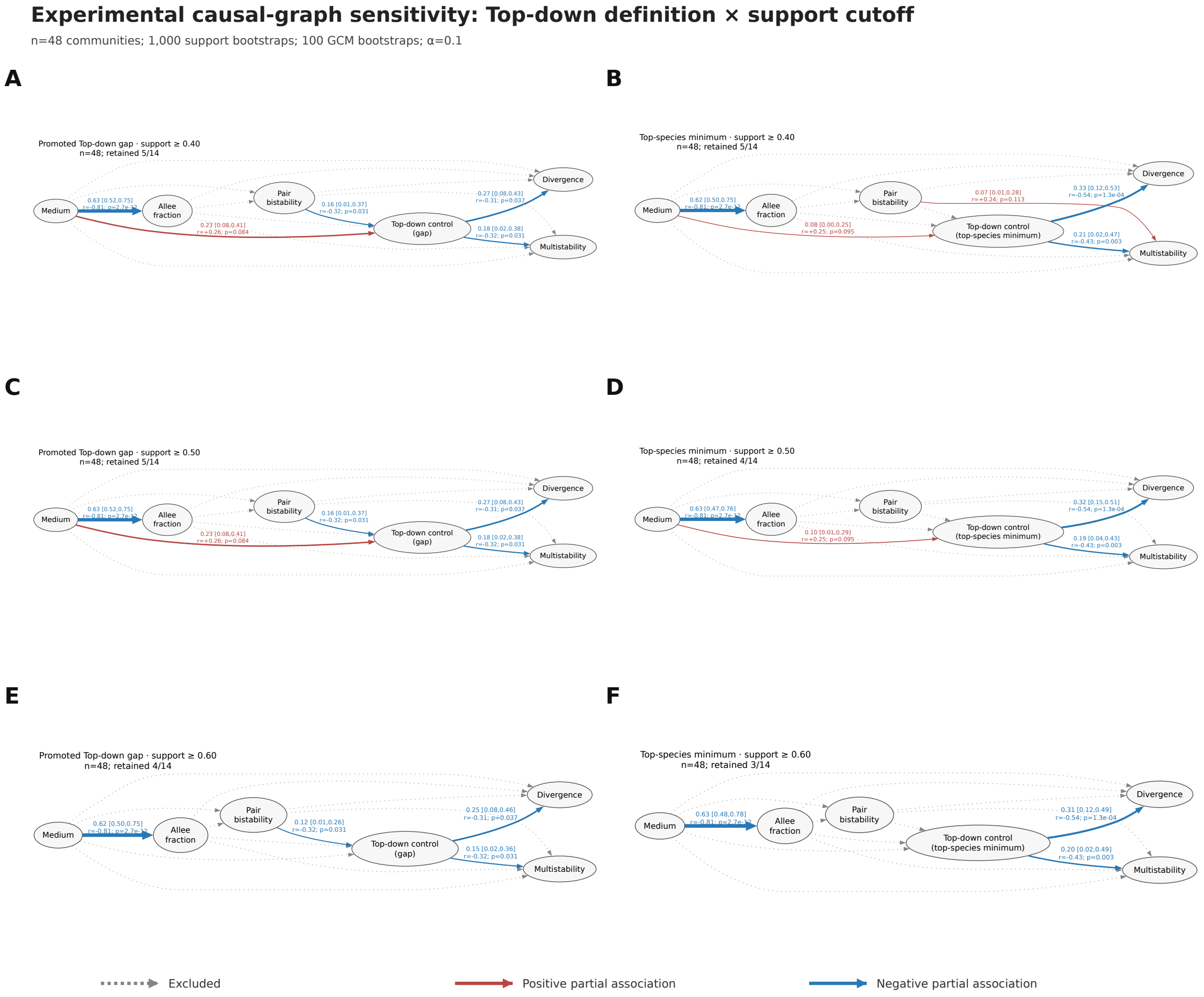

**Supplementary Fig. 33. Sensitivity of the experimental conditional graph to the top-down control definition and support cutoff.** Experimental conditional graphs for all 48 species sets. Left panels use top-down control $T$ and right panels use the top-species minimum score $C_{\text{top,min}}$ (Supplementary Methods, Section 5.4.4). Rows require a candidate relationship to meet the partial rank-association criterion $p < 0.1$ in at least 40% (**A, B**), 50% (**C, D**) or 60% (**E, F**) of 1,000 bootstrap resamples. The 50% gap graph is used in Fig. 4F. Arrow strengths and 90% intervals come from 100 resampled graphical-model fits with standardized variables. Width indicates conditional information contribution on a shared scale; red and blue indicate positive and negative partial associations. Dotted gray arrows lack the required support. Labels give strength, interval, signed partial association and complete-data $p$. Varying both score definition and support threshold assesses sensitivity to analysis choices; arrow directions remain prespecified.

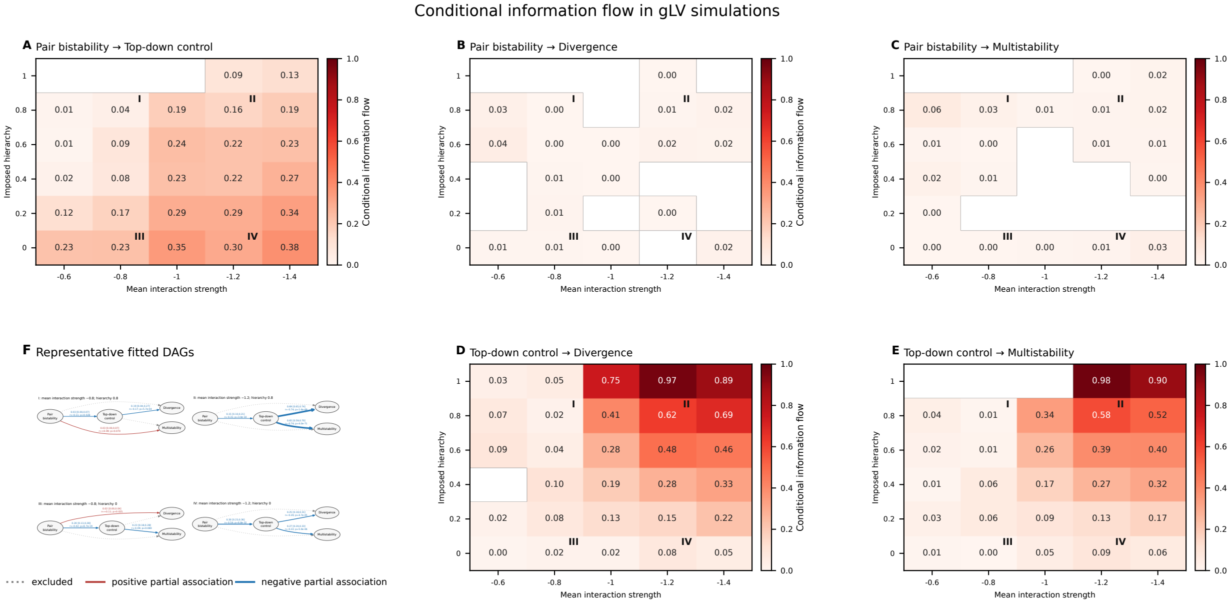

**Supplementary Fig. 34. Conditional information flow in gLV simulations.** Conditional relationships in gLV simulations without Allee effects, with 400 species sets per interaction-strength–hierarchy combination. Heatmaps show normalized graphical-model arrow strength (Supplementary Methods, Section 10.4) from **(A)** pair bistability to top-down control, **(B, C)** pair bistability to divergence and multistability, and **(D, E)** top-down control to divergence and multistability. Each displayed cell uses one model fit after a permissive partial rank-association screen ($p < 0.5$); blanks fail that screen or have undefined associations. **(F)** Four representative regimes use a stricter screen: $p < 0.1$ in the full sample and in at least 500 of 1,000 bootstrap resamples. Strengths and 90% intervals then use 100 resampled fits. Width indicates strength, red/blue indicate positive/negative partial association, and dotted gray arrows lack robust support. Labels give strength, interval, signed partial association and full-sample $p$. The broad screen displays the landscape, while resampling tests the stability of representative relationships; arrow directions are prespecified.

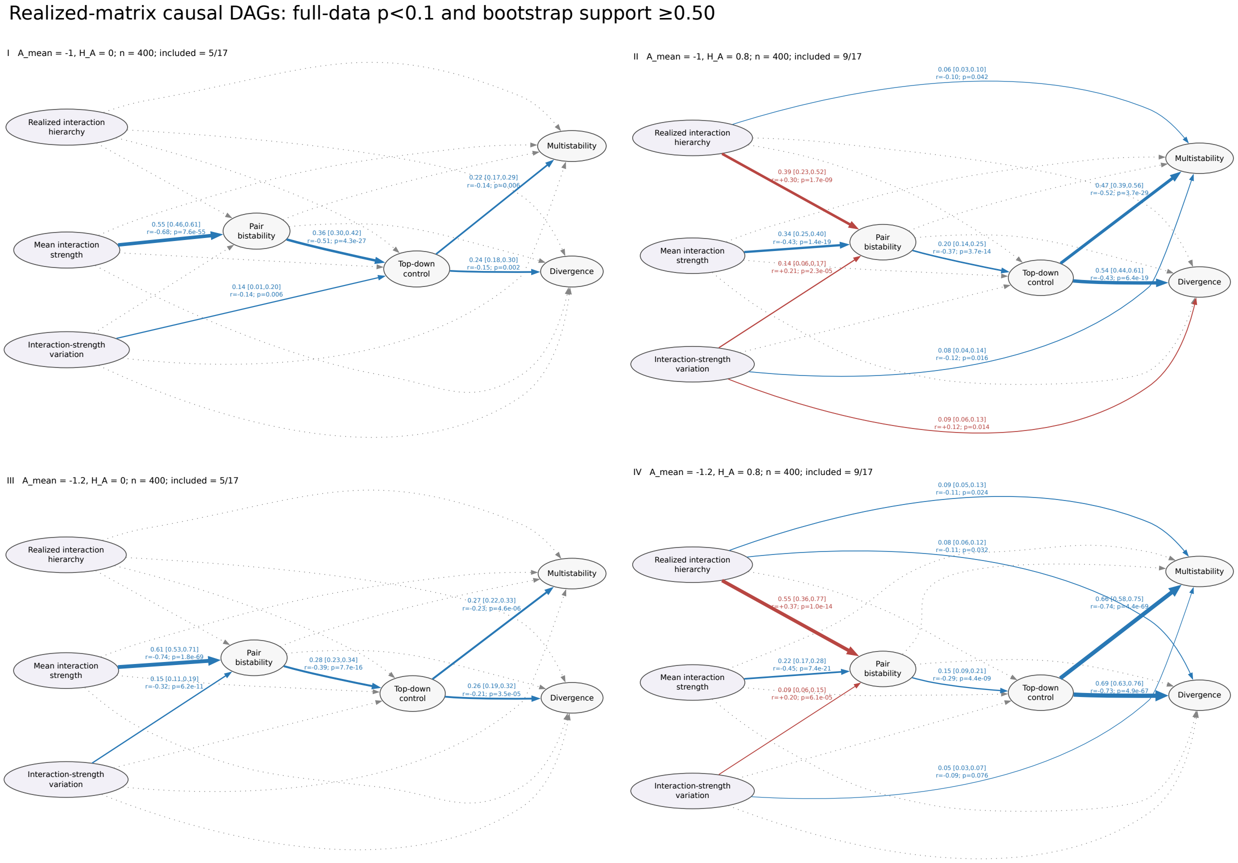

**Supplementary Fig. 35. Robustness of relationships involving top-down control to variation in realized interaction matrices.** Conditional graphs additionally include the realized mean, variability and directional asymmetry of off-diagonal interactions as candidate predictors of the ecological quantities (Supplementary Methods, Section 10.3). This tests whether relationships involving top-down control persist after accounting for matrix properties that vary among species sets. **(I–IV)** Interaction strength and generating hierarchy are $(-1.0, 0.0)$, $(-1.0, 0.8)$, $(-1.2, 0.0)$ and $(-1.2, 0.8)$, with 400 species sets per regime. Solid arrows require a partial rank-association $p < 0.1$ in the full sample and in at least 500 of 1,000 bootstrap samples. Arrow strengths and 90% intervals use 100 resampled graphical-model fits. Width gives strength, color gives association sign, and dotted gray arrows lack the required support. The graphs retain 5, 9, 5 and 9 of 17 candidate relationships, respectively. Candidate arrow directions are specified before fitting.

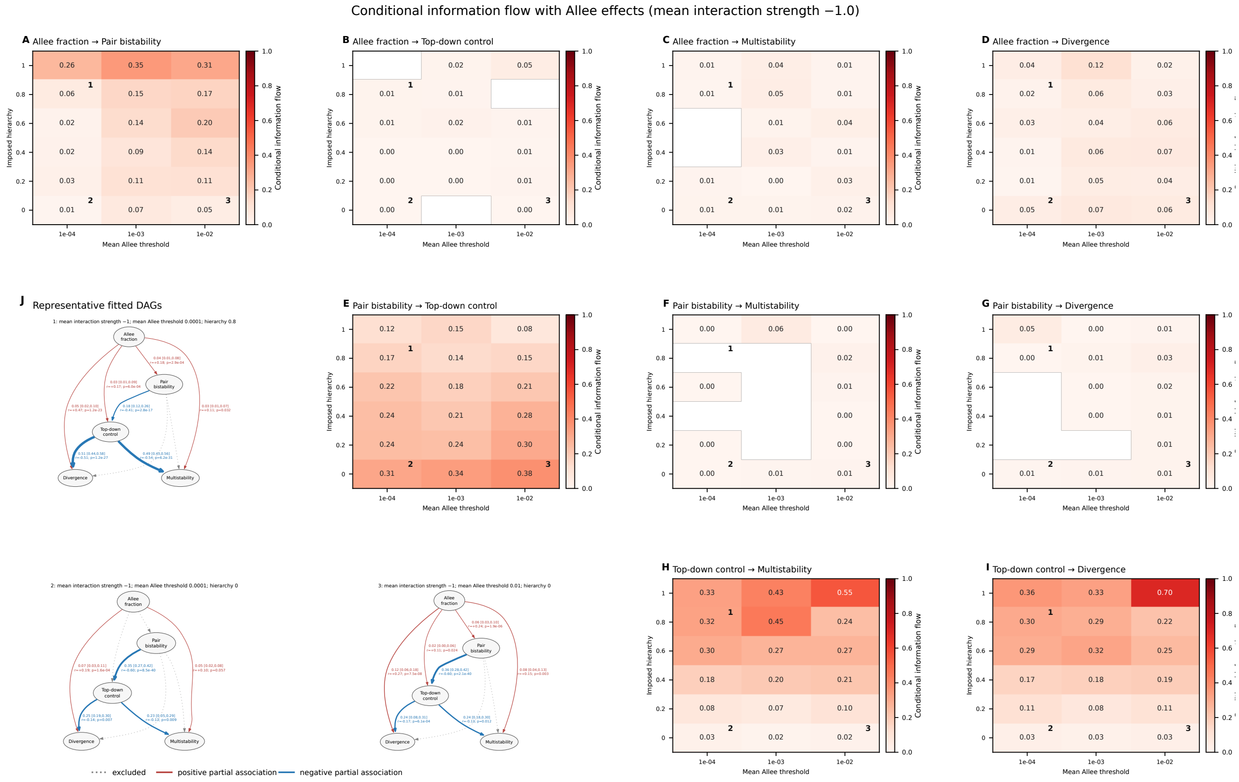

**Supplementary Fig. 36. Conditional information flow in gLV simulations with Allee effects.** gLV simulations with Allee effects at mean interaction strength $-1.0$. The grid crosses geometric-mean Allee thresholds $10^{-4}$, $10^{-3}$ and $10^{-2}$ with six hierarchy levels, using 400 species sets per cell (7,200 systems). Heatmaps show conditional information contributions (Supplementary Methods, Section 10.4) from **(A–D)** Allee prevalence to pair bistability, top-down control, multistability and divergence; **(E–G)** pair bistability to top-down control, multistability and divergence; and **(H, I)** top-down control to multistability and divergence. Each displayed cell uses one fit after a partial rank-association screen of $p < 0.5$. **(J)** Representative graphs show threshold/hierarchy combinations $(10^{-4}, 0.8)$, $(10^{-4}, 0)$ and $(10^{-2}, 0)$. Solid arrows require $p < 0.1$ in the full sample and in at least half of 1,000 bootstrap samples; strengths and 90% intervals use 100 resampled fits. Width gives strength, red/blue give association sign, and dotted gray arrows lack robust support. Heatmaps and representative graphs use different screening and fitting scopes. Arrow directions are prespecified.

[37] Judea Pearl. *Causality: Models, Reasoning, and Inference*. Cambridge University Press, second edition, 2009.

[38] Amit Sharma and Emre Kiciman. DoWhy: An End-to-End Library for Causal Inference. arXiv, https://arxiv.org/abs/2011.04216, 2020.

[39] Patrick Blöbaum, Peter Götz, Kailash Budhathoki, Atalanti A. Mastakouri, and Dominik Janzing. DoWhy-GCM: An Extension of DoWhy for Causal Inference in Graphical Causal Models. *Journal of Machine Learning Research*, 25(147):1–7, 2024.

[40] Dominik Janzing, David Balduzzi, Moritz Grosse-Wentrup, and Bernhard Schölkopf. Quantifying causal influences. *The Annals of Statistics*, 41(5):2324–2358, 2013.
